# Monomeric and polymeric plant carbohydrates drive distinct population and metabolic dynamics in a soil microbial community

**DOI:** 10.64898/2026.12.07.772010

**Authors:** Sarah S. Zeichner, Xinyu Chen, Katerina Estera-Molina, G. Michael Allen, Jessica R. Wollard, Jeffrey A. Kimbrel, Steven J. Blazewicz, Ludmilla Aristilde, Patrick M. Shih, Jennifer Pett-Ridge

## Abstract

Plant-derived carbon enters soils as free monomers or polymers requiring hydrolysis, yet whether they delay a shared microbial response or redirect community function remains unknown. We amended grassland soil for up to four weeks with U-^13^C hemicellulose or co-supplied glucose and xylose, each U-^13^C-labeled separately, and tracked carbon using quantitative stable isotope probing, metatranscriptomics, ^13^C-exometabolomics, and ^13^CO₂ analyses. Monomer- and polymer-amended communities occupied distinct time-resolved transcriptional states, following divergent trajectories rather than a shared progression at different rates. Monomers induced an early growth-associated program followed by a succession and carbon recycling program, whereas hemicellulose maintained polymer-acquisition functions. Bacterial ^13^C assimilation into DNA preceded fungal incorporation, and glucose-derived carbon entered tricarboxylic acid cycle intermediates ∼10-fold faster than xylose-derived carbon. Together, these findings identify substrate-dependent temporal signatures of transcription, taxon-specific ^13^C assimilation, and metabolism across a complex microbial community, and link the rate of carbon entry into central metabolism to sugar identity.

---

Soils contain approximately 1,500 Pg of carbon (C) in the top meter, much of it derived from plant inputs and subsequently transformed by microbial communities^1,2,3^. How microorganisms process plant-derived carbon therefore shapes its return to the atmosphere, incorporation into microbial biomass and necromass, and potential retention in soil. Plant carbon entering soil has a broad range of molecular complexity and accessibility: Root exudates supply low-molecular-weight compounds, including hexose and pentose sugars and organic acids, that are available for immediate uptake, whereas structural polymers such as cellulose and hemicellulose require extracellular depolymerization^4,5,6^. Cellulose and hemicellulose together comprise 65–85% of plant lignocellulosic dry mass^6,7^. Yet how the availability of this carbon as intact polymers versus free monomers shapes microbial community physiology remains poorly resolved. Many microbially explicit soil carbon models represent plant inputs using pools distinguished by bulk chemical characteristics^8,9,10^, but these representations do not necessarily capture how substrate availability shapes microbial growth, metabolism, and succession.

Resolving how polymer depolymerization and monomer availability shape microbial responses could inform these representations. Microbial metabolic pathways for transforming plant-derived organic matter may depend not only on substrate identity but also on substrate complexity^2,11^. In pure culture, microorganisms often consume hexose before pentose sugars, a preference governed by regulatory mechanisms such as carbon catabolite repression^12,13,14,15^. Similar regulatory logic extends to polymer processing, where readily available sugars can suppress investment in extracellular depolymerization, while products of polymer hydrolysis can induce the expression of hydrolytic enzymes^16^.

Community-scale behavior, however, is not expected to follow single-organism physiology. In soil, carbon processing can be distributed across taxa. Depolymerizing organisms release soluble products that become available to community members that lack extracellular hydrolytic capacity, decoupling substrate acquisition from assimilation in space and time^17,18^. DNA-based stable isotope probing (DNA-SIP) has identified phylogenetically diverse bacterial populations that assimilate carbon from cellulose and xylose^19^, and multi-substrate DNA-SIP has further organized soil bacteria into functional guilds based on carbon-source assimilation and linked these guilds to growth characteristics and resource-use breadth^20^. Metatranscriptomic surveys have documented habitat-dependent shifts in the expression of carbohydrate-active enzymes (CAZymes)^21^, and isotope-resolved metabolomics has shown that carbon-source-specific metabolite profiles persist over time and that labeling from insoluble substrates develops more slowly than labeling from soluble substrates^22^. Yet whether polymer inputs merely delay a shared community response or redirect time-resolved population, transcriptional, and metabolic trajectories remains unresolved.

To distinguish the effects of substrate complexity (i.e., polymer versus monomer) from those of carbohydrate composition in a natural soil community, we compared responses to hemicellulose polymer with responses to a compositionally matched mixture of monomers, glucose and xylose, representing its glucan and xylan components. Replicate microcosms received a uniformly ^13^C-labeled (U-^13^C) maize-derived polysaccharide (“hemicellulose”), U-^13^C glucose with unlabeled xylose (“glucose”), or U-^13^C xylose with unlabeled glucose (“xylose”), with the two sugars supplied at a carbon-mass ratio matching the polymer’s glucan:xylan composition. We harvested microcosms from 2 h to 28 d and followed carbon across multiple levels of microbial response. DNA-based quantitative stable isotope probing (qSIP) resolved taxon-specific ^13^C assimilation^23,24^; mRNA metatranscriptomics resolved changes in community gene expression^25,21^; time-resolved ^13^C-exometabolomics traced labeled carbon through central metabolism^26,27^; and ^13^CO₂ production quantified the rate and magnitude of substrate oxidation. By tracing ^13^C across these biological scales, we show that monomer and polymer amendments of matched composition produce different successions of carbon-assimilating populations and divergent community-wide transcriptional programs, whereas sugar identity shapes the rate at which that carbon enters central metabolism.

**Figure 1.**
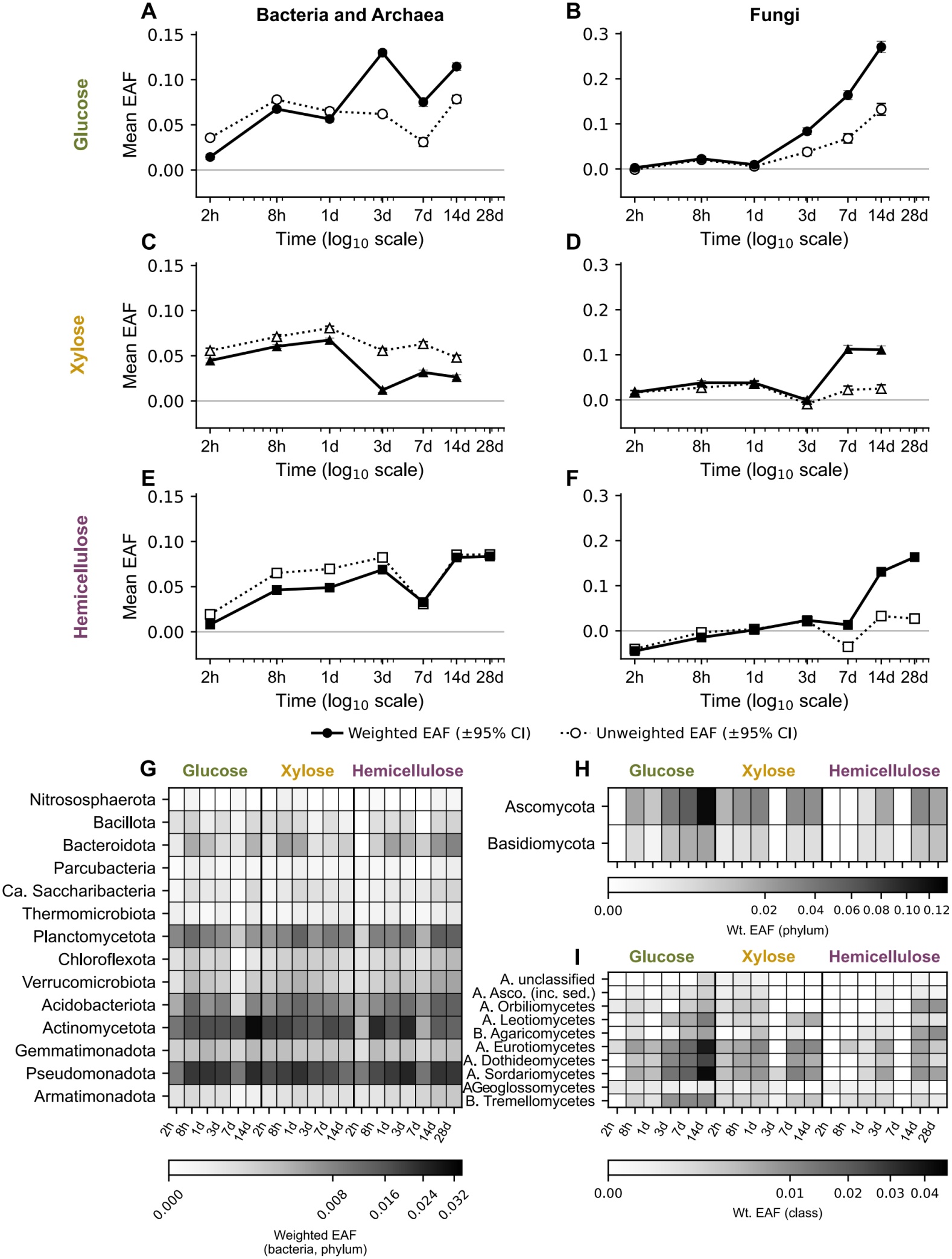
Distinct temporal and taxonomic patterns of microbial ¹³C incorporation into DNA following monomer and polymer amendments to grassland soil. Soil microcosms were amended with U-¹³C glucose (co-supplied with unlabeled xylose), U-¹³C xylose (co-supplied with unlabeled glucose), or U-¹³C hemicellulose and harvested over 28 d. (A–F) Mean abundance-weighted (filled symbols, solid lines) and unweighted (open symbols, dotted lines) ¹³C excess atom fraction (EAF), measured by quantitative stable-isotope probing (qSIP), for bacterial and archaeal (16S rRNA gene; A, C, E) and fungal (ITS2; B, D, F) communities following glucose (A, B), xylose (C, D), or hemicellulose (E, F) amendment. Unweighted EAF gives each taxon equal weight, whereas abundance-weighted EAF scales each taxon’s EAF by its relative abundance; higher weighted EAF than unweighted EAF indicates greater enrichment among more-abundant ASVs on average, whereas the reverse indicates greater enrichment among less-abundant ASVs. Error bars represent 95% confidence intervals derived from 2,000 bootstrap replicates. (G–I) Taxonomic contributions to community mean EAF for bacterial and archaeal phyla (G), fungal phyla (H), and fungal classes (I). For each treatment and timepoint, mean ASV-level EAF within each taxonomic group was multiplied by its proportion of total community ASVs. Darker cells indicate greater contributions to community mean ¹³C enrichment, reflecting both higher average EAF and greater ASV richness within each group. Groups shown have ≥100 total 16S ASVs (G) or ≥20 total ITS ASVs (H, I), summed across samples; fungal class names are prefixed by phylum (Asco., Ascomycota; Basi., Basidiomycota). Note the different EAF color scales for bacterial and fungal panels. White cells indicate taxon–treatment–timepoint combinations with bootstrap 95% confidence intervals for EAF that include zero. Per-taxon EAF values are given in Table S19 (bacteria and archaea) and Table S20 (fungi), and genus-level EAF heatmaps in Fig. S7.

## Results

### Bacterial and archaeal ¹³C assimilation preceded fungal incorporation, and more-abundant taxa were more enriched in the late glucose response

Bacterial and archaeal ^13^C incorporation varied with substrate treatment, time, and taxon abundance (Fig. 1A,C,E). Quantitative stable isotope probing (qSIP) measured substrate-derived ^13^C incorporation into ASV-specific DNA, expressed as excess atom fraction (EAF) relative to unamended controls. We compared unweighted mean EAF, which treats each amplicon sequence variant (ASV) equally, with abundance-weighted EAF, which incorporates relative taxon abundance. Differences between these measures indicate whether enrichment tends to be greater among more- or less-abundant ASVs. To quantify the contributions of different abundance classes to community-weighted EAF, we also partitioned the signal into four relative-abundance bins using four predefined relative-abundance classes (Fig. S5).

Following ^13^C-glucose amendment, unweighted EAF exceeded weighted EAF at 8 h, indicating greater enrichment among less-abundant ASVs. This relationship reversed by 3 d, when weighted EAF exceeded unweighted EAF by 2-fold (95% ASV-bootstrap CI, 1.01–2.99; n = 2,839 ASVs). The weighted mean was at or below the unweighted mean in 40 of 2,000 ASV resamples (2.0%). At this timepoint, just eight ASVs exceeding 1% relative abundance represented 39% of community reads but contributed 68% of community-weighted EAF (0.088 of 0.130; Fig. S5). By contrast, at 28 d following hemicellulose amendment, the >1% abundance bin contributed only 4% of community-weighted EAF (0.003 of 0.084), whereas 1,278 ASVs in the 0.01–0.1% bin and 121 ASVs in the 0.1–1% bin contributed 47% and 29%, respectively. At 24 h following ^13^C-xylose amendment, the >1% bin contributed 7% of community-weighted EAF, compared with 46% from the 0.01–0.1% bin. These observations indicate that glucose-derived ^13^C became concentrated among a small number of abundant ASVs, whereas the selected hemicellulose and xylose timepoints showed broader distributions of enrichment across less-abundant taxa.

At the phylum level, Pseudomonadota and Actinomycetota showed the largest ASV-count-scaled contributions to unweighted community mean EAF across amendments, although their labeling trajectories differed (Fig. 1G). Incorporation in both phyla was highest at 14 d following glucose amendment (weighted EAF ∼0.023–0.031), compared with 3 d following hemicellulose amendment (∼0.024), with enrichment persisting through 28 d. Acidobacteriota showed a contrasting pattern, with its highest EAF at 14 d following hemicellulose amendment (∼0.1) but at 8 h following monomer amendment (∼0.082; Table S19). Thus, amendment treatments differed in both the distribution of ^13^C enrichment among ASVs and its timing across major bacterial lineages.

Fungal ^13^C incorporation showed a later sustained response compared with bacterial and archaeal incorporation. Although fungal labeling was detectable as early as 8 h following glucose amendment and 2 h following xylose amendment, sustained increases began at 3 d with glucose and 7 d with xylose and hemicellulose (Fig. 1B,D,F). Abundance-bin analysis revealed substantial contributions from relatively abundant fungal ASVs. The >1% abundance bin contributed 83% of community-weighted EAF at 14 d following glucose amendment (0.225 of 0.271), 76% at 7 d following xylose amendment (0.085 of 0.113), and 39% at 28 d following hemicellulose amendment (0.064 of 0.163; Fig. S5F). Fungal labeling was concentrated primarily in Ascomycota and Basidiomycota (Fig. 1H). Following both monomer amendments, Eurotiomycetes, Dothideomycetes, and Sordariomycetes showed their greatest incorporation at 14 d. After hemicellulose amendment, these classes became labeled at 14–28 d, alongside Orbiliomycetes and Agaricomycetes (Fig. 1I). Together, these analyses reveal substrate-dependent differences in the timing and taxonomic distribution of ^13^C incorporation, with an early concentration of glucose-derived carbon among abundant bacterial ASVs followed by sustained fungal assimilation.

**Figure 2.**
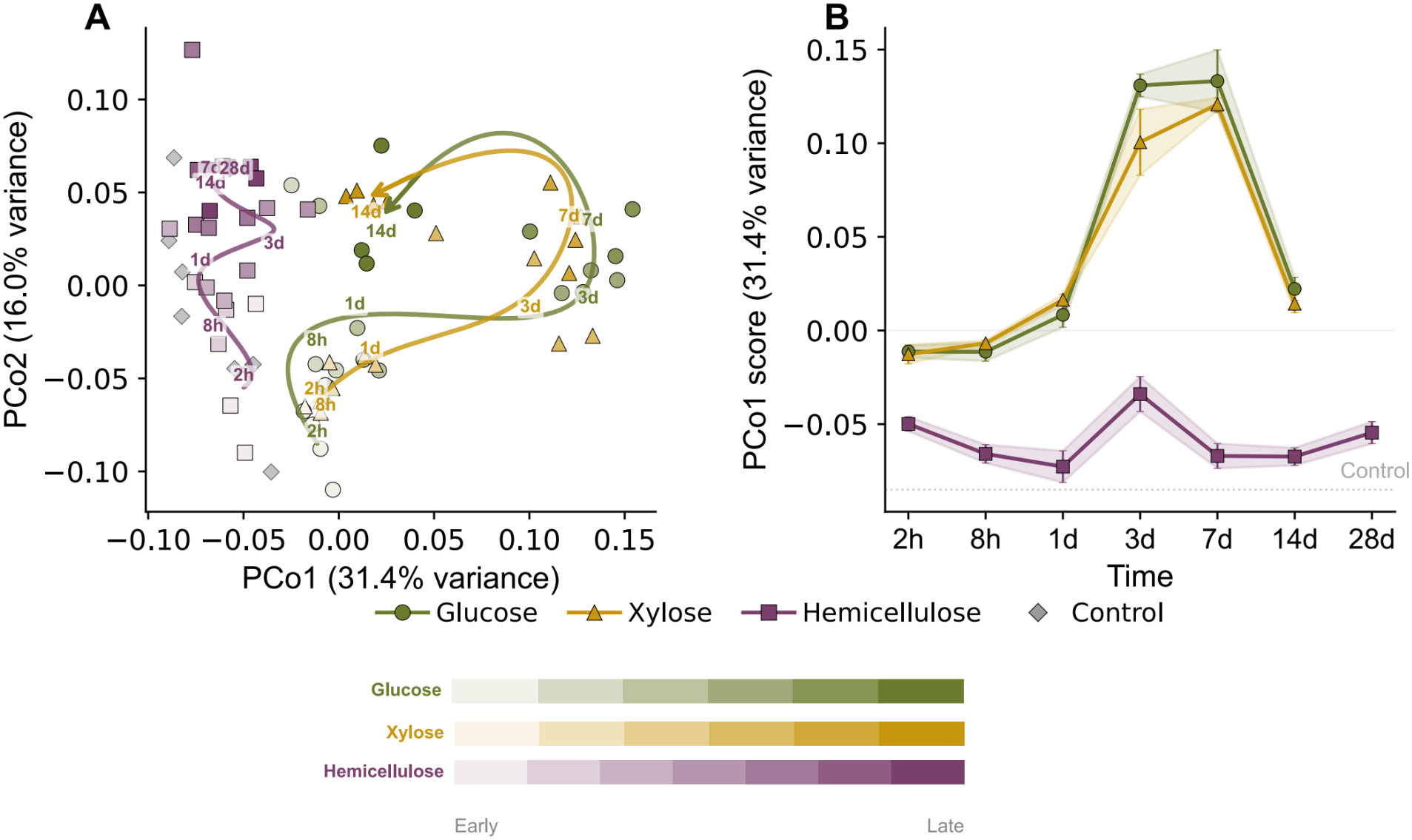
Monomer and polymer amendments produced distinct trajectories of community gene expression in a grassland soil. (A) Bray–Curtis principal coordinates analysis (PCoA) of KEGG Orthology (KO)-level transcript relative abundances. Points are colored by substrate and shaded from light to dark by timepoint; unamended controls are in gray. Curved lines indicate the trajectory of community transcriptional response over time. (B) PCo1 scores over time for each substrate treatment; shaded bands indicate ±1 SE. n = 3–4 biological replicates per substrate × timepoint after quality-control exclusions (Table S1). Sample coordinates and eigenvalues are given in Supplementary Data SD1 and SD2; a non-metric multidimensional scaling ordination of the same Bray–Curtis distance matrix is shown in Fig. S8 with coordinates in Table S3, and per-timepoint and pairwise PERMANOVA results in Figs. S9 and S10.

### Monomer and polymer amendments produced distinct community transcriptional trajectories

Bray–Curtis principal coordinates analysis (PCoA) of 14,954 KEGG Orthology (KO)-annotated genes across 74 metatranscriptomes resolved two dominant axes (PCo1 = 31.4% of variance, PCo2 = 16.0%; Fig. 2A; Supplementary Data SD1&2). Glucose- and xylose-amended communities were statistically indistinguishable at every timepoint (all PERMANOVA *P* > 0.21) and were pooled as “monomer-amended” for subsequent analyses. Monomer-amended communities advanced along PCo1 from baseline, peaking at 3–7 d (mean PCo1 = +0.12 ± 0.006; Mann-Whitney *P* < 0.001 vs control; *n* = 15) before returning partially toward baseline by 14 d. Hemicellulose-amended community gene expression remained distinct throughout the 28-d incubation (Fig. 2A,B). Monomer-versus-hemicellulose effects were significant at shared timepoints through 14 d (PERMANOVA, all adjusted *P* ≤ 0.025; R² = 0.26–0.53), so monomer and polymer amendments occupied distinct transcriptional states rather than a single trajectory traversed at different rates.

Time explained 38.3% of transcriptional variance (*P* < 0.001) and substrate treatment 20.3% (*P* < 0.001), with a further 7.5% attributed to their interaction (PERMANOVA; Fig. S9). A complementary Aitchison-distance ordination showed decreased glucose-hemicellulose separation along PCo1 at 14 d (Supplementary Note S3). This convergence could reflect a monomer-like response to sugars released by polymer hydrolysis, or both communities approaching a common late-successional state. Even so, monomer- and polymer-amended communities remained distinguishable at every timepoint.

**Figure 3.**
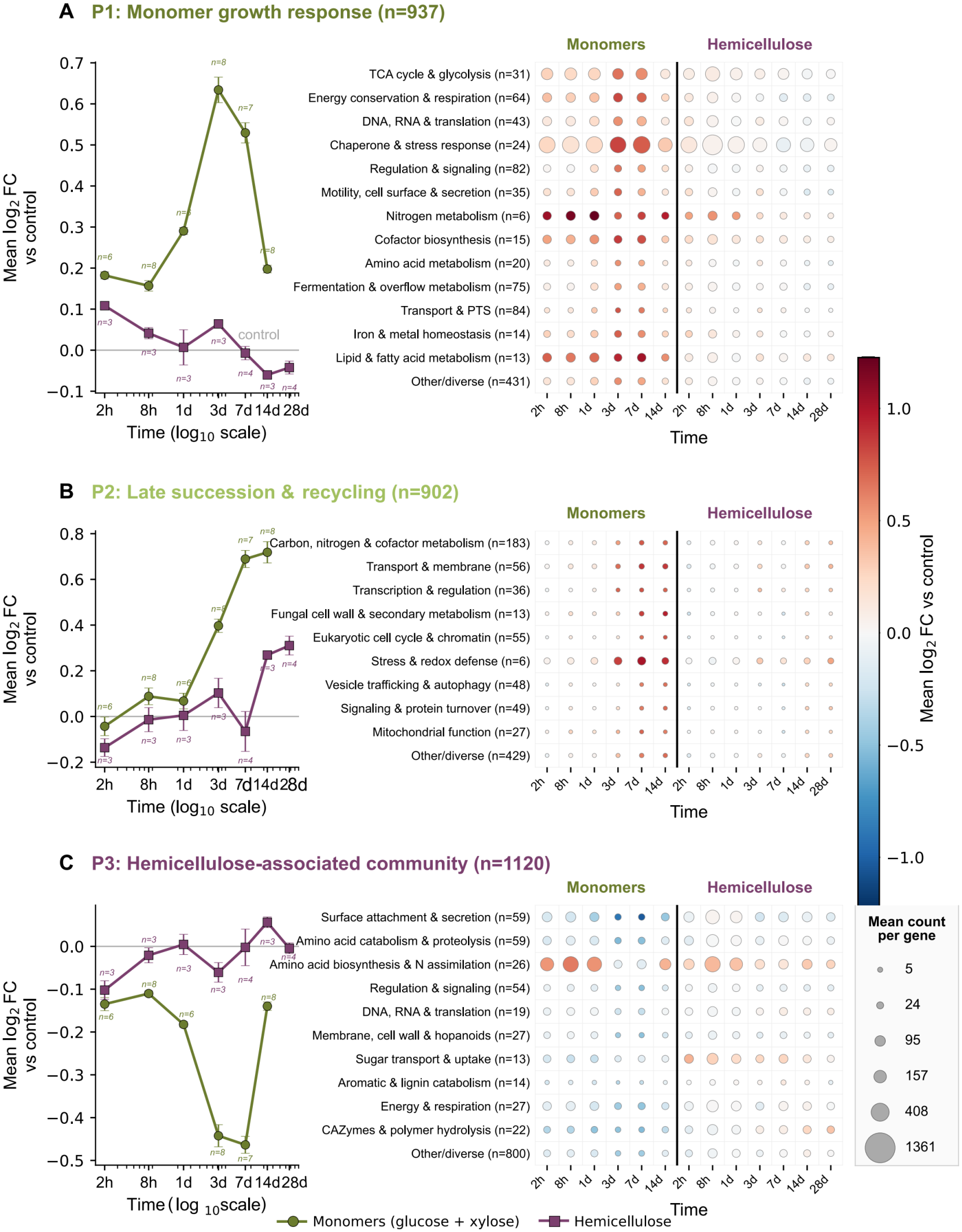
Data-driven transcriptional programs distinguished microbial temporal and functional responses to soil monomer and polymer amendments. Left panels show mean log₂ fold-change relative to an unamended t = 0 control for three empirically-defined soil community gene expression ‘programs’ (groups identified by k-means clustering (k = 3) of 2,959 KOs with significant substrate × time interactions). Each timepoint is annotated with the number of biological replicates. Right panels show functional subcategories within each program, in soils amended with either monomers or hemicellulose. Bubble color indicates mean log₂ fold-change relative to control, and bubble size indicates mean raw count per gene (square-root scaled); the number of KOs in each subcategory is indicated (n). (A) P1, monomer growth response (n = 937 KOs). (B) P2, late succession and recycling (n = 902 KOs). (C) P3, hemicellulose-associated expression (n = 1,120 KOs). Program assignments are given in Table S8 and subcategory definitions in Table S9; functional-category transcript allocation over time is shown in Fig. S13. An alternative k = 5 partition is shown in Figs. S11 and S12, and per-program query-gene heatmaps in Figs. S15 to S17.

To identify the genes underlying the divergence between monomer and polymer trajectories, we tested each KO for differences in temporal expression between amendments (Methods). Of 9,127 KOs, 2,959 (32%) differed significantly (substrate × time interaction, false discovery rate (FDR) < 0.05; Supplementary Data SD4). Unsupervised clustering of these significantly different KOs empirically resolved three transcriptional programs (P1–P3), defined here as statistically identified groups of genes sharing a temporal expression trajectory, that together accounted for 36.2% of the variation in KO log₂ fold changes across treatments and timepoints (Fig. 3; Fig. S11; Supplementary Note S4). We functionally annotated the genes within each transcriptional program, identifying broad associations with early growth (P1), resource recycling (P2), and polymer acquisition (P3), where each program differed in the distribution of KOs across functional subcategories (χ² = 2,506, df = 60, P < 0.001). After monomer amendment, the three programs showed significantly distinct temporal patterns (Kruskal-Wallis *P* < 0.001 at every timepoint): P1 peaked at 3 d (62% of 937 KOs), P2 at 14 d (54% of 902 KOs), and P3 was expressed earliest but declined as P1 rose (median peak = 24 h, *n* = 1,120 KOs; peak timing H = 735, *P* < 0.001; Fig. 3A–C).

Program 1-“monomer growth response” (P1, n = 937 KOs) was induced in the monomer treatments, with expression that peaked at 3 d (mean log₂FC = +0.63 versus unamended control) and declined by 7 d, while remaining near baseline following hemicellulose amendment (Fig. 3A). P1 was enriched in functions for protein folding and stress response (DnaK, ClpB) and for redox maintenance, including the sulfur utilization factor Fe–S cluster biogenesis machinery (SufBCDES, NifU) and thioredoxin reductase (TrxB). P1 was also enriched in genes involved in central carbon metabolism, including fumarase and malate dehydrogenase, as well as genes involved in energy metabolism, DNA replication, cell division, biosynthesis, and transport (Fig. S15). Together, these functions are consistent with a transient, monomer-associated program of active growth.

Program 2 - ‘late succession and recycling’ (P2, n = 902 KOs) increased earlier in the monomer treatments and emerged later after hemicellulose amendment. Relative expression of P2 genes rose progressively for monomer treatments, from +0.40 at 3 d to +0.72 at 14 d. In hemicellulose amended soil, P2 stayed near the baseline through 7 d but rose late in the study at 14 and 28 d (+0.27 and +0.31, respectively; Fig. 3B). P2’s was enriched in bacterial functions including stress and stationary-phase markers (HSP20, IbpA) and peptidoglycan hydrolysis associated with cell lysis (N-acetylmuramoyl-L-alanine amidase). These co-occurred with eukaryotic functions for protein recycling and autophagy (ubiquitin ligase HUWE1, Atg2), fungal cell-wall and membrane biosynthesis (α-1,3-glucan synthase, sterol 22-desaturase), and nitrogen scavenging from purine breakdown products (allantoin permease DAL5; Fig. S16). These functions are consistent with later succession involving bacterial stress and turnover alongside fungal biosynthesis and resource recycling.

Program 3 - “hemicellulose-associated expression” (P3, *n* = 1,120 KOs) represents polymer-associated gene transcripts that were expressed at near baseline levels for communities amended with hemicellulose but became reduced in relative abundance for those amended with monomers (mean log₂FC = −0.5 to −0.4 at 3–7 d; Fig. 3C). Because transcript abundances are compositional, this decline does not establish whether P3 transcripts decreased in absolute terms or remained stable as P1 expanded. P3 was enriched in functions for polymer acquisition and degradation, including surface attachment and secretion (type IV pilus PilA, secretion pore GspD), carbohydrate acquisition (TonB-dependent transport, SusC/SusD loci), and polymer hydrolysis (endo-1,4-β-xylanase, glucuronoyl esterase; Figs. S14 and S17). It also included genes for aromatic compound catabolism (protocatechuate 3,4-dioxygenase), amino acid catabolism and proteolysis (zinc metalloprotease, tricorn protease), and iron and metal acquisition (iron(III) transporter; Fig. S17). These functions suggest a foraging strategy rather than a growth response: P3 persisted after hemicellulose addition, whereas its lower relative expression after monomer addition is consistent with communities prioritizing uptake over depolymerization when carbon is already assimilable.

**Figure 4.**
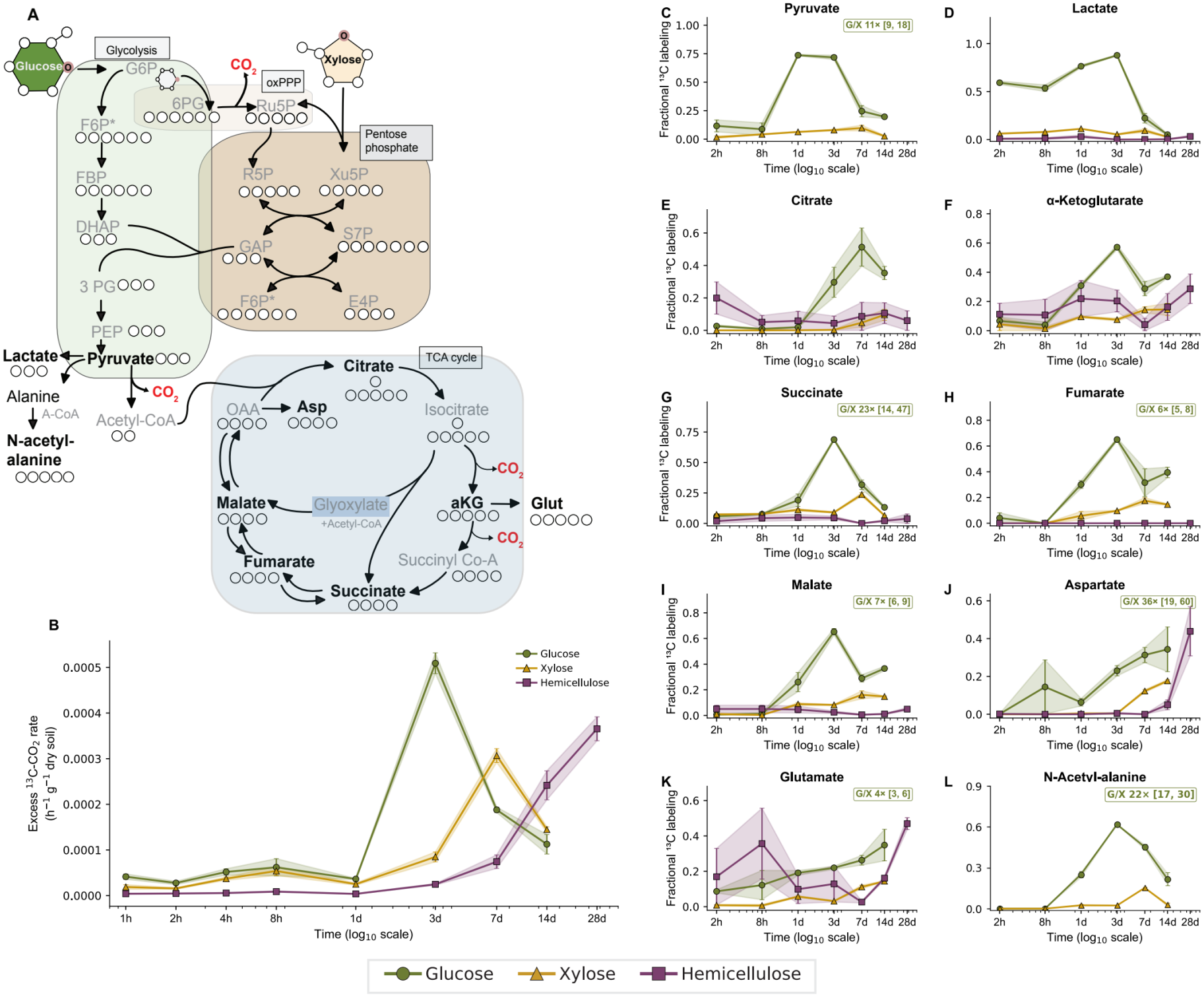
Tracking metabolite-specific isotopic labeling in ¹³C substrate-amended soil revealed faster entry of carbon into TCA-cycle intermediates from monomers than from the polymer, and from glucose than from xylose. (A) Metabolic pathway schematic: canonically, glucose enters via Embden–Meyerhof–Parnas (EMP) glycolysis (green) and xylose enters via xylulose-5-phosphate into the pentose phosphate pathway (brown). These converge in lower glycolysis (blue) and the tricarboxylic acid (TCA) cycle (light blue). Open circles beneath metabolites indicate the number of carbon atoms. (B) Rate of excess ¹³CO₂ production over time (log scale) for each substrate treatment, normalized to ¹³C added per gram of dry soil. (C–L) Fractional ¹³C labeling of extracellular metabolite pools, a snapshot of their net production and consumption at each harvest. Treatments are U-¹³C glucose plus xylose (olive circles), glucose plus U-¹³C xylose (gold triangles), and U-¹³C hemicellulose (plum squares). Lines connect treatment means (n = 4 biological replicates); shading and error bars indicate ±1 SEM. (C) Pyruvate. (D) Lactate. (E–I) TCA-cycle intermediates: citrate, α-ketoglutarate (α-KG), succinate, fumarate, and malate. Where estimable, panels show the ratio of initial glucose- to xylose-derived labeling rates (G/X) through 72 h, with bootstrap 95% confidence intervals; all exclude 1.0. No ratio is shown for lactate, citrate, and α-ketoglutarate, for which the xylose labeling slope was near zero through 72 h (Supplementary Note S2). (J–L) Biosynthetic metabolites: aspartate, glutamate, and N-acetyl-alanine (NAA). Abbreviations: G6P, glucose-6-phosphate; F6P, fructose-6-phosphate; FBP, fructose-1,6-bisphosphate; DHAP, dihydroxyacetone phosphate; GAP, glyceraldehyde-3-phosphate; 1,3-BPG, 1,3-bisphosphoglycerate; 3PG, 3-phosphoglycerate; 2PG, 2-phosphoglycerate; PEP, phosphoenolpyruvate; 6PG, 6-phosphogluconate; Ru5P, ribulose-5-phosphate; R5P, ribose-5-phosphate; X5P, xylulose-5-phosphate; S7P, sedoheptulose-7-phosphate; E4P, erythrose-4-phosphate; OAA, oxaloacetate. Isotopologue fractions are given in Table S10 and per-metabolite rate ratios in Table S11; metabolite calibration curves and pore-water metabolite concentrations are shown in Figs. S18 and S19, respectively, and the aggregate TCA-cycle labeling trajectory in Fig. S20.

### Hexose-derived carbon enters central metabolism faster than pentose-derived carbon

Transcript abundance indicates which genes a community expresses but does not establish metabolic activity. To connect gene expression with carbon use, we traced amendment-derived ^13^C into microbial DNA (Fig. 1) and measured its incorporation into metabolites and its release as CO₂ (Fig. 4). In the monomer incubations, we supplied glucose and xylose together and labeled each sugar in separate incubations, allowing us to distinguish the fates of glucose- and xylose-derived carbon. Glucose-derived carbon rapidly entered central metabolism and was respired as CO_2_ (Fig. 4B–I). Fractional ^13^C labeling (the fraction of metabolite carbon atoms derived from ^13^C) of pyruvate, lactate, succinate, fumarate, and malate peaked within 1–3 d and declined by 7 d, whereas citrate peaked at 7 d (Fig. 4C–I). Glucose-derived ^13^CO₂ production was highest at the 3 d harvest, whereas total CO₂ production, which also includes respiration of unlabeled co-supplied xylose and native soil carbon, showed a modest earlier maximum at 24 h (Fig. S3). Respiration of xylose- and hemicellulose-derived carbon peaked later (Figs. 4B, S3). Fumarate and malate labeling declined between 3 and 7 d (one-sided Mann–Whitney U, *P* = 0.014 for both; *n* = 4 per timepoint) and increased again at 14 d, although this increase was not statistically significant (fumarate *P* = 0.56; malate *P* = 0.057; Fig. 4H,I). Although exometabolite labeling records net pool turnover rather than direct pathway flux, the coincident peaks in metabolite labeling and ^13^CO_2_ production at 1–3 d, followed by isotopic dilution by 7 d, indicate rapid passage of glucose-derived carbon through central metabolism and mineralization within the first 3 d of incubation.

Glycolytic and TCA-cycle intermediates were labeled faster by glucose-derived ^13^C than by xylose-derived ^13^C. Through 72 h, glucose-derived labeling of the five canonical TCA-cycle intermediates increased ∼10-fold faster than xylose-derived labeling (bootstrap 95% CI, 7.25– 15.83-fold; Fig. S20). Individual glucose-to-xylose ratios ranged from ∼6-fold (fumarate) to ∼20-fold (succinate) for glycolytic and TCA-cycle intermediates and were ∼40-fold for aspartate, ∼4-fold for glutamate, and ∼22-fold for N-acetyl-alanine (Fig. 4C,G–L; Table S11). For lactate, citrate, and α-ketoglutarate, xylose-derived ^13^C remained near natural abundance through 72 h while glucose-derived ^13^C accumulated, so these pools show the same preference, although no ratio could be estimated (Fig. 4D–F). Mean TCA-cycle labeling under hemicellulose ranged from 0.027 to 0.076 through 7 d and reached 0.087 at 28 d (Fig. S20). Therefore, while gene expression did not resolve carbon routing between the monomer treatments, ^13^C labeling of central metabolites revealed a consistent preference for hexose over pentose carbon.

**Figure 5.**
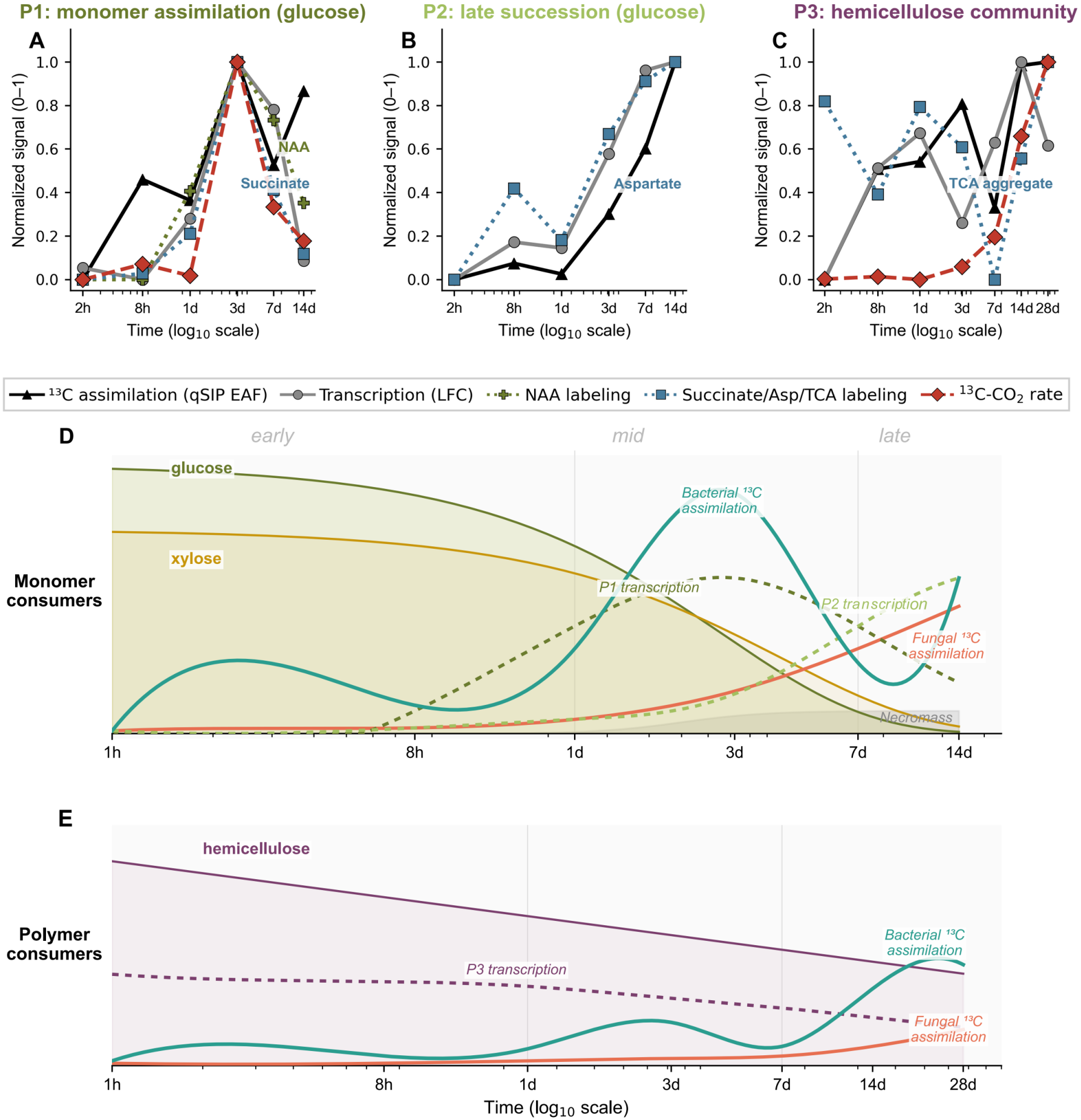
Integrated multi-omic dynamics established distinct sequences of microbial carbon processing following monomer and polymer soil amendments. (A–C) Temporal alignment of transcriptional programs with independent measurements of ¹³C incorporation, respiration, and exometabolite ¹³C labeling. Signals were independently min–max normalized across displayed timepoints (0 = minimum, 1 = maximum) to compare their temporal profiles. Program mean transcriptional log₂ fold-change is shown as gray circles, qSIP ¹³C incorporation as black triangles, excess ¹³C-CO₂ production rate as red dashed diamonds, and metabolite fractional ¹³C labeling as dotted lines (olive crosses for NAA and blue squares for the other metabolite signals). Metabolite labeling is the fraction of carbon atoms labeled with ¹³C, calculated from the isotopologue fractions before normalization. (A) P1, monomer growth response, glucose amendment: P1 transcription, 16S bacterial qSIP ¹³C incorporation, ¹³C-CO₂ production, and N-acetyl-alanine (NAA) and succinate labeling. (B) P2, late succession and biomass recycling, glucose amendment: P2 transcription, ITS fungal qSIP ¹³C incorporation, and aspartate labeling. (C) P3, hemicellulose-associated expression, hemicellulose amendment: P3 transcription, 16S bacterial qSIP ¹³C incorporation, ¹³C-CO₂ production, and aggregate TCA-cycle labeling. Values are timepoint means derived from data shown in Figs. 1–4. (D, E) Conceptual models summarizing the succession inferred from the measured dynamics for monomer (D; 0–14 d) and polymer (E; 0–28 d) amendments; bacterial and fungal curves are schematic and represent qSIP ¹³C assimilation into DNA. Program–metabolite correlations are in Fig. S21 and Supplementary Data SD7; Table S14 summarizes the individual KO–metabolite correlations.

### Integrated transcriptional and metabolic dynamics distinguish glucose and hemicellulose processing

Glucose-amended communities showed an early alignment of P1 transcription with carbon assimilation and respiration, followed by a P2-associated rise in fungal incorporation. Following glucose amendment, bacterial ^13^C incorporation increased from 8 h, while P1 transcription, ^13^C-CO₂ production, N-acetyl-alanine (NAA) (derived from the glycolytic intermediate pyruvate), and TCA-cycle intermediate succinate peaked at the 3 d harvest (P1 correlations across six timepoints: NAA, ρ = 0.99, selection-adjusted *P* = 0.028; succinate, ρ = 0.94; ^13^CO₂, *r* = 0.87). During the subsequent P2 response, bacterial stationary-phase and lysis functions coincided with declining bacterial incorporation, whereas fungal protein-recycling and cell-wall biosynthesis functions accompanied the rise in fungal incorporation after 3 d (Fig. 5B). Across six timepoints, P2 transcription was most strongly correlated with aspartate ^13^C labeling (Spearman’s ρ = 1.00, selection-adjusted *P* = 0.025) and incorporation of glucose-derived ^13^C into fungal DNA (Spearman’s ρ = 1.00; P = 0.003, exact permutation test); Fig. 5B, linking this late transcriptional response to continued fungal assimilation of glucose-derived carbon.

Following hemicellulose amendment, bacterial ^13^C incorporation and excess ^13^C-CO₂ production increased across the 28-d incubation (ρ = 0.79, P = 0.048 and ρ = 0.89, P = 0.007, respectively; Fig. 5C). Sustained transcription of polymer-acquisition functions accompanied by gradually increasing assimilation of ^13^C into DNA and respired CO_2_ is consistent with carbon becoming progressively available through extracellular depolymerization.

## Discussion

By integrating DNA-qSIP, metatranscriptomics, isotope-resolved metabolomics, and ^13^CO₂ measurements, we found that both substrate form and sugar identity shaped microbial carbon processing in soil. At matched glucan–xylan composition, monomer- and polymer-amended communities followed distinct transcriptional trajectories throughout the experiment, with different combinations of three temporal programs expressed under each amendment (Figs. 2, 3, and 5D,E). Differences in solubility, spatial distribution, and carbon availability may have contributed to this divergence, but their effects could not be distinguished from substrate form within this experiment. Monomer addition reduced the relative expression of polymer-acquisition functions, a community-wide response that parallels sugar-mediated suppression of hydrolytic enzyme production in filamentous fungi¹⁶. Building on earlier studies that identified substrate-specific assimilating guilds by DNA-SIP¹⁹,²⁰ and shifts in carbohydrate-active enzyme expression by metatranscriptomics²¹, our work extends these observations by revealing differences in taxon-specific assimilation of substrate-derived carbon, community transcript profiles, and temporal patterns of metabolite ^13^C labeling. More broadly, we demonstrate that we can connect community transcriptional programs with carbon assimilation and metabolic activity in a complex, natural soil community.

Our findings suggest that accounting for the molecular form of plant-derived carbon could improve predictions of how these inputs shape microbial activity and, ultimately, soil carbon cycling. Traditional soil carbon models represent microbial activity implicitly through pool-specific decomposition rate constants, whereas microbial-explicit models incorporate microbial biomass and its role in decomposition^8^. However, even models that explicitly represent microbial biomass may not capture how soluble monomers redirect microbial activity away from polymer acquisition, rather than simply accelerating carbon processing. This redirection may also influence priming, in which fresh carbon inputs alter decomposition of existing soil organic matter through changes in microbial activity, nutrient demand, or access to protected carbon^28,29^.

Substrate identity imposed a second control on the kinetics of carbon processing. Fractional ^13^C labeling of TCA-cycle intermediates remained low through the first week after hemicellulose addition and then increased between days 7 and 28. This pattern is consistent with the time required for extracellular depolymerization and with earlier observations that metabolite labeling occurs later with insoluble substrates than with soluble substrates^22^. Sugar identity also shaped kinetics of central carbon metabolite labeling within the monomer treatments: among monomers, glucose-derived ^13^C accumulated in tricarboxylic acid cycle intermediates approximately ten-fold faster than xylose-derived ^13^C (Fig. 4). The faster labeling of TCA-cycle intermediates from glucose than from xylose extends substrate preferences observed in pure cultures to a complex soil community^12–15^. We detected transcripts for both glucose and xylose catabolism at the community level (Table S15), indicating that the community expressed genes for using both sugars even though their carbon entered TCA-cycle intermediates at different rates. Regulation within individual taxa, cross-feeding among taxa, and differences in how cells allocate protein to these pathways could contribute to this kinetic difference^18,30^.

Across substrate treatments, bacterial and fungal taxa differed in the timing of substantial ^13^C enrichment (Figs. 1A–F, 5A&B). These temporal differences are not explained solely by substrate accessibility because fungi are established decomposers of plant polysaccharides and can assimilate soluble sugars directly^31,32^. After glucose amendment, fungal incorporation became substantial by 3 d, with increasing enrichment among more-abundant taxa (Fig. 1B). This increase coincided with increased differential expression of genes included in P2, such as fungal recycling functions and signatures of bacterial biomass turnover, and with increased ^13^C labeling of aspartate (Figs. 3B, 5B), which could indicate either breakdown and release of previously labeled bacterial proteins into the extracellular pool or *de-novo* aspartate synthesis. Together, these dynamics are consistent with delayed assimilation of the original substrate, secondary utilization of bacterially processed carbon, or both, providing a potential route by which carbon initially assimilated by bacteria subsequently enters fungal biomass^33,34^.

These differences in processing history may ultimately influence carbon persistence. Microbial carbon-use efficiency (CUE), the fraction of assimilated carbon allocated to biomass production, is positively correlated with soil organic carbon stocks across global datasets^35^ and is influenced by the routing of substrate carbon through catabolic pathways^36^. Association with soil minerals can promote carbon persistence, yet CUE was a weak predictor of new mineral-associated organic carbon (MAOC) formation, which depended more strongly on existing MAOC stocks and the mineral saturation deficit^37^. This raises the question of how substrate catabolism and microbial carbon allocation influence the ultimate fate of carbon in soils. Our results suggest that microbial allocation may determine which products are available for stabilization, while soil physicochemical properties influence whether those products persist. In particular, the distinct patterns of bacterial and fungal assimilation and biomass recycling observed here could generate different microbial products and residues from compositionally matched inputs, even if similar fractions of assimilated carbon are allocated to biomass. Such differences offer a possible explanation for why CUE alone may be a weak predictor of MAOC formation. Whether the slower processing of polymers ultimately leads to greater carbon retention than a rapid monomer pulse can be tested by tracing substrate-derived carbon into microbial residues and mineral-associated pools over time.

Together, our results show that substrate properties govern more than the rate of decomposition. Monomer and polymer amendments followed different trajectories of microbial processing, whereas sugar identity set the pace of carbon entry into central metabolism. The fate of plant-derived carbon therefore depends not only on substrate composition but also on the sequence of microbial transformations it initiates.

## Methods

### Soil collection and microcosms

Soil was collected from 0-15 cm depth on 7 January 2025 from a Mediterranean annual grassland at the University of California Hopland Research and Extension Center, in Hopland California (dominant plant cover *Avena barbata*; Typic Haploxeralfs; 45/36/19% sand/silt/clay^38^; pH 5.5, 1.66% organic C). The soil was homogenized with roots and rocks removed and sieved to 2 mm before approximately twenty grams of soil were packed into 84 15-mL pots (at ∼1.33 g cm^−3^ bulk density) and stored at 4 °C. Five days before the incubation began, microcosms were transferred to 22 °C and equilibrated in the dark. Four replicate microcosms were assigned to each of three substrate treatments and six-to-seven harvest timepoints. Additional unamended microcosms (‘basal,’ n = 4) and microcosms amended with water only (‘control,’ n = 4) were harvested at t = 0 as the reference for transcriptional comparisons. Following substrate additions (2 mL water per pot), gravimetric water content averaged 27.8 ± 8.3% (dry-weight basis) across harvests. Per-sample metadata and bench notes are provided in Table S17.

### Substrate amendments

Microcosms received one of three amendments: (i) uniformly ^13^C-labeled glucose (U-^13^C glucose; 99 atom%, Sigma-Aldrich, lot MBBC9086) with unlabeled xylose (Sigma-Aldrich, lot WXBD0135V); (ii) unlabeled glucose (Sigma-Aldrich, lot SLBT7079) with uniformly ^13^C-labeled xylose (U-^13^C xylose; 99 atom%, Omicron Biochemicals, lot A01-N0724); or (iii) uniformly ^13^C-labeled maize cell wall polysaccharide (97 atom%, IsoLife U-10508). According to the supplier’s certificate of analysis, the polysaccharide contained 58% glucan, 20.1% xylan, 2.3% arabinan, 0.4% galactan, and 4.4% lignin by mass, with the remaining material comprising moisture and ash. Therefore, we describe the polysaccharide as “hemicellulose.”

Monomer amendments were supplied in 1 mL of aqueous solution followed by 1 mL of Milli-Q water. The polysaccharide was added dry to the soil surface, and the sample vial was rinsed twice with 1 mL of Milli-Q water to ensure quantitative transfer. All microcosms were mixed with a metal spatula for 30 s after amendment. Monomer treatments supplied 5.15 mg glucose-derived C and 1.78 mg xylose-derived C per microcosm (6.93 mg total C, 2.4% of initial soil organic carbon pool), corresponding to a glucose-C:xylose-C mass ratio of 0.743:0.257, matching the reported glucan:xylan mass ratio in the polymer. The polysaccharide treatment supplied an estimated 8.88 mg total C per microcosm (3.1% of initial soil organic carbon pool). Treatment-specific amendment masses and ^13^C additions are summarized in Table S2.

### CO₂ headspace sampling

To measure soil respiration, microcosms were incubated in sealed quart-sized mason jars. A 10mL aliquot of headspace gas was sampled by syringe through a butyl rubber septum in the jar lid at 1, 2, 4, 8, and 24 h during the first day and in paired measurements collected 1 h apart at 3 d and 7, 14, and 28 d. Jars were uncapped approximately every 3 d to prevent anoxia and, when gas sampling coincided with an uncapping day, were resealed for at least 20 min before collection. Gas samples were stored in N₂-evacuated 5-mL Wheaton vials and analyzed for ^13^C-CO₂ and total CO₂ at the UC Davis Stable Isotope Facility using a Thermo Scientific GasBench II coupled to a Thermo Finnigan Delta Plus XL isotope-ratio mass spectrometer. Excess ^13^C-CO₂ production rates were calculated per gram of dry soil and normalized to the amount of ^13^C added (Fig. 4B). Flux calculations are described in Supplementary Note S1, and the full respiration dynamics are shown in Fig. S3.

### Soil and pore water harvest

At each harvest, soil from each pot was subsampled for nucleic acid extraction (3.75 g wet weight, flash-frozen in liquid N_2_ and stored at −80 °C), total organic carbon and bulk ^13^C analysis by EA-IRMS (2.5 g, dried at 80 °C for 2 d), and exometabolite extraction (12.5 g wet weight). Exometabolites were extracted by adding 1 mL of Milli-Q water to 12.5 g wet soil, vortexing, centrifuging (9,800 × g, 10 min, 4 °C), and filtering the supernatant (0.22 µm). Filtrates were stored at −20 °C until analysis. Bulk-soil ^13^C enrichment measured by EA-IRMS independently confirmed incorporation of amendment-derived carbon into bulk soil (Fig. S2, Table S13, and Supplementary Note S1).

### Exometabolites

Exometabolites were analyzed by ion-paired reverse-phase liquid chromatography–high-resolution mass spectrometry (Thermo Q Exactive Orbitrap, negative mode; chromatographic gradient in Table S18) at Northwestern University using a method adapted from Hassanpour and Aristilde^27^. Isotopologue fractions were quantified with MAVEN and corrected for natural ^13^C abundance using IsoCor (Table S10). Because extracellular metabolite pools are produced and consumed simultaneously, isotopologue distributions represent a snapshot of net pool turnover at each harvest rather than pathway flux. Fractional ^13^C labeling was calculated as Σ(i × fᵢ)/nC, where fᵢ is the fraction of isotopologue i and nC is the number of carbon atoms. Initial labeling rates were estimated for each metabolite and treatment as the slope of an ordinary least-squares regression of fractional ^13^C labeling on log₁₀ incubation time, restricted to timepoints at or before 72 h (2, 8, 24, and 72 h) and fitted to timepoint means of four biological replicates. Glucose-to-xylose ratios of these initial rates were estimated by non-parametric bootstrap resampling of biological replicates within timepoints (n = 10,000; seed = 42), and a ratio was considered significant when its 95% confidence interval excluded 1.0. Ratios were reported when the 95% bootstrap interval for the xylose slope excluded zero.An aggregate TCA-cycle ratio was computed by averaging fractional labeling across citrate, α-ketoglutarate, succinate, fumarate, and malate before slope estimation (Fig. 4; Supplementary Note S2). Metabolite calibration curves and pore-water metabolite concentrations are shown in Figs. S18 and S19.

### Metatranscriptomic sequencing

Total RNA was extracted from frozen soil using the RNeasy PowerSoil Total RNA Kit (Qiagen), treated with DNase, and assessed using Qubit and NanoDrop. At the DOE Joint Genome Institute (JGI), rRNA was depleted from 10 ng total RNA using QIAseq FastSelect 5S/16S/23S, rRNA Plant, rRNA Yeast, and custom rRNA Algae kits (Qiagen). RNA was heat-fragmented to 400–500 bp, reverse-transcribed using random hexamers and SuperScript II, and converted to double-stranded cDNA using the TruSeq Stranded mRNA workflow (Illumina). Libraries underwent A-tailing, NEXTFLEX unique dual-index barcode ligation (PerkinElmer), and 16 PCR cycles before paired-end sequencing (2 × 150 bp) on an Illumina NovaSeq 6000^39^.

Reads were quality-filtered using BBDuk (BBTools v39.33), assembled de novo using rnaSPAdes v4.0.0 (16 threads; paired reads supplied using --12), and mapped to their respective assemblies using BBMap v39.10 (16 threads; interleaved=true; ambiguous=random). Assemblies were functionally annotated using the IMG Annotation Pipeline v5.2.1 and 74 libraries were used for KEGG Orthology (KO)-level analysis^39^. Although both prokaryotic and eukaryotic transcripts were detected, differences in RNA extraction efficiency, rRNA depletion efficiency, and transcript annotation may bias their relative representation. Therefore, comparisons of transcript abundance across domains should be interpreted semi-quantitatively.

### DNA quantitative stable-isotope probing

DNA qSIP followed Hungate et al.^23^. DNA (3 µg) was fractionated by CsCl density-gradient ultracentrifugation using the Lawrence Livermore National Laboratory (LLNL) HT-SIP pipeline^24^. The 16S rRNA gene and ITS copy numbers in each fraction were quantified by qPCR^40,41^. Amplicon libraries targeting bacterial and archaeal 16S rRNA genes (V4 region; 515F/806R^42,43^) and fungal ITS2 (ITS4/5.8S-fun) were prepared using a two-step PCR protocol adapted from the Illumina *16S Metagenomic Sequencing Library Preparation Guide*, substituting the specified 16S and ITS2 primers. Libraries were sequenced on an Illumina NextSeq 2000 (2 × 300 bp), and reads were denoised into amplicon sequence variants (ASVs) using DADA2^44^.

We combined ASV relative abundances with qPCR-derived gene copy numbers to calculate a weighted-average buoyant density for each ASV. Using the qSIP2 R package v0.23.9^45^, we estimated ^13^C excess atom fraction (EAF) for each ASV from its buoyant-density shift in ^13^C-amended samples relative to unamended controls (1,000 bootstrap iterations, seed = 42). We classified ASVs with EAF point estimates greater than zero as ^13^C-enriched. ASV-specific EAF estimates are reported in Table S19 for bacteria and archaea and Table S20 for fungi.

For each marker, treatment, and timepoint, we summarized ^13^C incorporation into community DNA two ways. The unweighted mean gives equal weight to each of the N ASVs with an EAF estimate (Eq. 1).

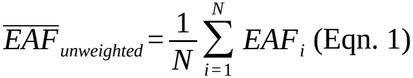

The abundance-weighted mean weights each ASV by its share of reads (*a_i_*) (Eq. 2).

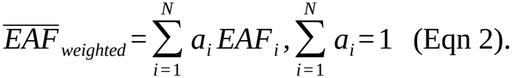

To quantify each phylum’s or class’s contribution to the unweighted community mean (Fig. 1G– I), we multiplied the mean EAF of ASVs in that group by the fraction of community ASVs belonging to the group (Eq. 3).

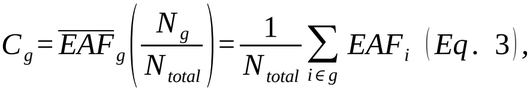

where *N_g_* is the number of ASVs in taxonomic group *g*, and *N_total_* is the total number of ASVs with EAF estimates for that marker, treatment, and timepoint. To quantify each abundance class’s contribution to the abundance-weighted community mean (Fig. S5), we multiplied each ASV’s EAF by its relative abundance following Sokol et al.^46^ We assigned ASVs to four bins using their mean relative abundance across labeled treatments and timepoints, excluding controls (≥1%, 0.1 to <1%, 0.01 to <0.1%, and <0.01%). At each treatment and timepoint, we summed the weighted ASV contributions within each bin (Eq. 4).

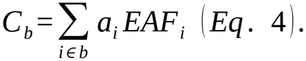

We estimated 95% confidence intervals by resampling ASVs with replacement within each marker, treatment, and timepoint combination (2,000 resamples). For each resample, we recalculated the read-abundance weights and summed contributions within each bin. The intervals therefore describe sensitivity to ASV composition.

### Bioinformatic and statistical analyses

Unless otherwise stated, values are reported as mean ± 1 standard error of the mean (SEM). Functional annotations (KO, COG, EC, Pfam) were obtained through the JGI IMG/M platform. KO counts were filtered to retain features with ≥5 counts in ≥3 samples, yielding 9,127 KOs for model-based analyses. Bray–Curtis dissimilarities of transcript profiles, calculated from relative abundances of the 14,954 KOs detected in ≥3 samples (of 17,201 annotated) were ordinated by principal coordinates analysis in SciPy v1.17.1^47^ (eigendecomposition of the double-centered distance matrix; Supplementary Methods) (Supplementary Data SD1 and SD2). Ordinations were repeated on Aitchison distances after a centered log-ratio transform, which recovered the same treatment separation (Supplementary Note S3). PERMANOVA with 9,999 permutations tested treatment and time effects (per-timepoint comparisons included n = 9–11 samples; P values adjusted by Benjamini–Hochberg), and distance-based redundancy analysis partitioned metatranscriptomic variation among treatment, time, and trajectory (Figs. S9 and S10; Supplementary Data SD8 to SD10). Gene counts were aggregated per KO within each sample by the IMG/M pipeline, producing a KO × sample count matrix used as input for DESeq2. Differential abundance of KO transcripts was estimated with DESeq2^48^ using a combined treatment–timepoint factor and the unamended *t* = 0 control as the reference; log₂ fold-changes were shrunk with ashr^49^; full and aggregated results are given in Tables S4 to S7.

To identify KOs whose temporal trajectories differed between substrate treatments, KO counts were variance-stabilized with DESeq2, which renders variance approximately independent of mean expression and permits ordinary least-squares inference. Temporal expression was modeled using natural cubic splines of log-transformed time (ns(log_time, df = 3)) implemented in the R *splines* package^50,51^, allowing nonlinear temporal trajectories without imposing a specific kinetic model^52^. For each KO we compared two nested models by F-test: a full model, in which each substrate treatment followed its own temporal shape, and a reduced additive model, in which the monomer mixture and polymer amendments share a shape and differ only in level. The test therefore evaluated the interaction terms alone, that is, whether the shape of the temporal response depended on substrate treatment rather than whether overall expression differed. P values were adjusted across all 9,127 KOs by the Benjamini–Hochberg procedure; 2,959 were significant at FDR < 0.05 (Supplementary Data SD4).

Interaction-significant KOs were grouped by k-means clustering of their log₂ fold-change trajectories (k = 3; Fig. S11). We selected k by elbow analysis of the within-cluster sum of squares (inertia). Increasing k from 2 to 3 reduced inertia by 340.7 (15.4%), whereas increasing k from 3 to 4 reduced it by only 208.7 (11.2%), a 39% decline in marginal gain (drop ratio 0.61) and the sharpest deceleration across the curve; subsequent drop ratios declined more gradually (0.67, 0.87, and 0.75). The second derivative of the inertia was likewise greatest at k = 3 (132.0, nearly double the value of 68.0 at k = 4), identifying k = 3 as the point after which adding additional clusters to our interpretation would yield diminishing returns. We defined each resulting group as a transcriptional program: a statistically identified set of genes sharing a temporal expression trajectory, subsequently characterized by the functions its members encode. Program assignments for the k = 3 partition are given in Table S8, cluster-number selection metrics in Supplementary Data SD5 and Fig. S11, and a weighted gene co-expression network analysis supporting the partition in Supplementary Note S4.

For cross-metabolite/transcript comparisons, each signal was independently min–max normalized to [0,1] across displayed timepoints to preserve relative temporal profiles while removing differences in absolute magnitude and units (Fig. 5A–C). Program–metabolite relationships were quantified by Spearman correlations between mean program log₂ fold-change trajectories and mean fractional ^13^C labeling at matched timepoints (n = 6–7; Fig. 5; Fig. S21; Supplementary Data SD7). Each program was tested against the 10 exometabolites measured by LC-HRMS (pyruvate, lactate, citrate, α-ketoglutarate, succinate, fumarate, malate, aspartate, glutamate, and N-acetyl-alanine); for hemicellulose, pyruvate and N-acetyl-alanine were excluded because they were below detection. For P3, we additionally tested an aggregate TCA-cycle pool defined as the mean fractional labeling of citrate, α-ketoglutarate, succinate, fumarate, and malate. Under glucose amendment, N-acetyl-alanine and aspartate showed the strongest positive correlations with P1 and P2, respectively. Figure 5A also shows succinate. Figure 5C shows the five-metabolite TCA mean for P3 under hemicellulose amendment. Exact two-sided

P-values were calculated over all n! permutations, using midranks for ties. For the two selected glucose pairings, significance was assessed using a max-statistic permutation test (P_selection), defined as the fraction of permutations for which the maximum |ρ| across candidates equaled or exceeded the observed maximum^53^. Correlations with qSIP ^13^C incorporation and ^13^CO₂ production rate were evaluated separately as prespecified, hypothesis-directed comparisons and are reported with corresponding P-values.

Analyses were implemented in Python 3.12 and R 4.5.2^51^. We used AI-assisted tools from Edison Scientific, Inc., Anthropic (Claude Code), and OpenAI (ChatGPT) to develop the computational pipelines. All materials and scientific claims were reviewed by and are the full responsibility of the authors.

## Data availability

Metatranscriptomes generated in this study were produced by the DOE Joint Genome Institute (proposal DOI: 10.46936/10.25585/60013012) and are available through IMG/M under the accession numbers provided in Zeichner et al.^39^. Per-taxon EAF values, exometabolite isotopologue fractions, and derived data products are provided in Supplementary Tables S1 to S20 and Supplementary Data SD1 to SD10. 16S rRNA gene and ITS amplicon sequence variant tables, density gradient fractionation data, per-taxon EAF values, and exometabolite isotopologue fractions are provided in the GitHub repository (https://github.com/szeichner/zeichner-dynamics-2026; archived at Zenodo, DOI: 10.5281/zenodo.24294246). The supplementary workbook contains Tables S1–S3 and S5–S20 and Supplementary Data SD1–SD10. Table S4, the full differential expression results, is supplied separately as TableS4_DESeq2_full_results.tsv.gz. Additional methodological details are provided in the Supplementary Methods.

## Code availability

Analysis code is available at https://github.com/szeichner/zeichner-dynamics-2026 (Zenodo archive, https://doi.org/10.5281/zenodo.24294246).

## Acknowledgements

Field work was conducted at the University of California Hopland Research and Extension Center, which sits on the traditional and ancestral territory of the Shóqowa people and the current Hopland Band of Pomo Indians. Laboratory work at the University of California Berkeley was conducted on the territory of xučyun (Huichin), the ancestral and unceded land of the Chochenyo Ohlone people.

We thank Sam Rukmangadhan, Maria Florencia Ercoli, Irene Chen, Yuan Liu, Noah Sokol, Henrik Scheller, Peter Chuckran, Mary Firestone, Amelia Nelson, Kaitlin Creamer, and Preston Tasoff for technical and logistical support. Metatranscriptomic analysis benefited from discussions that occurred during the 2025–2026 Soil Metatranscriptomics Workshop held at the Innovative Genomics Institute, University of California Berkeley.

The metatranscriptomes used in this study were generated through a user proposal (DOI: 10.46936/10.25585/60013012) conducted by the U.S. Department of Energy Joint Genome Institute (https://ror.org/04xm1d337), a DOE Office of Science User Facility supported by the Office of Science of the U.S. Department of Energy under Contract No. DE-AC02-05CH11231.

S.S.Z. was supported by a fellowship from the Miller Institute for Basic Research in Science at the University of California Berkeley. This work was part of the DOE Joint BioEnergy Institute (https://www.jbei.org) supported by the U. S. Department of Energy, Office of Science, Office of Biological and Environmental Research, through contract DE-AC02-05CH11231 between Lawrence Berkeley National Laboratory and the U.S. Department of Energy. This work was also supported by the U.S. Department of Energy, Office of Science Genomic Science Program LLNL ‘Microbes Persist’ Soil Microbiome Scientific Focus Area (SFA) SCW1632, and a subaward to UC Berkeley. Work at LLNL was performed under the auspices of the U.S. Department of Energy under Contract DE-AC52-07NA27344.

## Author contributions

S.S.Z.: Conceptualization, Funding acquisition, Resources, Supervision, Project administration, Methodology, Investigation, Formal analysis, Software, Data curation, Validation, Writing — original draft, Writing — review and editing, Visualization.

X.C.: Methodology, Investigation, Formal analysis, Data curation, Validation, Writing — review and editing.

K.E.M.: Conceptualization, Resources, Methodology, Investigation, Validation, Writing — review and editing.

G.M.A.: Methodology, Investigation, Writing — review and editing.

J.R.W.: Methodology, Investigation, Formal analysis, Data curation, Validation, Writing — review and editing.

J.A.K.: Methodology, Software, Formal analysis, Writing — review and editing.

S.J.B.: Methodology, Investigation, Formal analysis, Data curation, Validation, Writing — review and editing.

L.A.: Conceptualization, Funding acquisition, Resources, Supervision, Methodology, Investigation, Formal analysis, Data curation, Validation, Writing — review and editing.

P.M.S.: Conceptualization, Funding acquisition, Resources, Supervision, Writing — review and editing.

J.P.R.: Conceptualization, Funding acquisition, Resources, Supervision, Methodology, Investigation, Validation, Writing — review and editing.

