## Supplementary Materials and Methods for "Monomeric and polymeric plant carbohydrates drive distinct population and metabolic dynamics in a soil microbial community"


Zeichner et al.


#### Contents


Supplementary Materials and Methods

Supplementary Note S1. Headspace $CO_2$ flux and bulk soil $^{13}C$ calculations

Supplementary Note S2. Bootstrap initial-rate ratio calculations for the glucose-to-xylose $^{13}C$ labeling comparison

Supplementary Note S3. Aitchison-distance ordination as a sensitivity analysis

Supplementary Note S4. WGCNA supports the transcriptional program partition

Supplementary Figures S1 to S21

Supplementary Tables S1 to S20, and Supplementary Data SD1 to SD10

Supplementary References


#### Nomenclature used throughout.

Three transcriptional programs identified by k-means clustering (k = 3) of interaction-significant KEGG Orthology trajectories are referred to as P1 (monomer growth response), P2 (late succession and recycling), and P3 (hemicellulose-associated expression). Alternatively, these programs are referred to as P_EARLY_MONO (P1), P_LATE_MONO (P2), and P_HEMI (P3), respectively, and are used in code and as labels throughout the supplementary materials. The $^{13}C$-labeled polymer amendment is referred to as hemicellulose throughout, except where the Isolife product name or a sample identifier containing the string CELLULOSE is quoted. Stable carbon isotope compositions are reported as $\delta^{13}C$ (‰ relative to VPDB) or as atom percent $^{13}C$ (at% $^{13}C$), and excess atom fraction of $^{13}C$ is written EAF. Moisture contents and quantities normalized to soil mass are reported on a dry-mass basis unless otherwise noted. Masses reported as $^{13}C$ denote carbon supplied in uniformly (U-)$^{13}C$-labeled form.

### ***Supplementary Materials and Methods***

#### Study site and soil collection

Soil was collected on January 7, 2025 from the Buck field at the University of California Hopland Research Extension Center (HREC), Mendocino County, CA (39.00185° N, 123.06941° W), the traditional and ancestral territory of the Shóqowa people and the current Hopland Band of Pomo Indians. The Buck field is situated within a Mediterranean annual grassland ecosystem below a stand of Avena barbata. The soil is a Typic Haploxeralf of the Witherall-Squawrock complex with a texture of 45 ± 1% sand, 36 ± 1% silt, and 19 ± 1% clay (mean ± 1 s.d.[1]), an average pH of 5.5, and an initial bulk organic carbon content of 1.66 ± 0.06% and bulk nitrogen content of 0.15 ± 0.01% on a dry-mass basis, determined by Elemental Analysis as described below. Samples were collected from the upper 15 cm of the soil profile, stored in gallon resealable plastic bags, transported to the University of California Berkeley, and held at 4°C in the Oxford Greenhouse Research Unit for two weeks following collection to preserve the field moisture content (16%, dry weight). One week prior to substrate addition, roots and rocks were removed by hand and larger aggregates were homogenized to a maximum size of 2 mm. Twenty grams of field-moist soil (corresponding to ~17.2 g dry mass) were weighed into 15-mL pots (Nalgene long-term storage cryogenic tubes; ThermoFisher Scientific, part no. 5005-0015), yielding a packing density of approximately 1.33 g $cm^{-3}$, consistent with previously reported field bulk densities for this site[2]. Pots were stored at 4°C until five days before the experiment, when they were transferred to a Percival AR-95L3 growth chamber to equilibrate in the dark at room temperature until the incubations began.

#### Soil microcosm design and substrate amendment

Quadruplicate soil microcosms were incubated in the dark at constant temperature (22°C) in a Percival AR-95L3 growth chamber. Pots containing soil were placed within quart-sized mason jars fitted with septa in the lids for headspace gas sampling. The Percival growth chamber was maintained at 50% relative humidity, whereas relative humidity within the Mason jars containing the microcosms remained at approximately 95%, as measured using a Govee smart hygrometer. Five treatments were applied with four biological replicates each: basal samples that received no water and were not homogenized or equilibrated, a water control that received 2 mL of MilliQ water to match the water delivered with the substrates following homogenization and equilibration, and three amended treatments:"GLUCOSE" ($^{13}C$-glucose co-supplied with unlabeled xylose), "XYLOSE" ($^{13}C$-xylose co-supplied with unlabeled glucose), and "HEMICELLULOSE" (uniformly $^{13}C$-labeled maize cell-wall polysaccharide; Isolife catalog no. U-10508, lot 0901-0273, marketed as "U-$^{13}C$ cellulose, high DP, maize"). We refer to this material as hemicellulose throughout because its monosaccharide composition is dominated by a mixed glucan-xylan cell-wall fraction rather than by crystalline cellulose. The polymer composition (% w/w; manufacturer's certificate of analysis) consisted of glucan (58.0%), xylan (20.1%), arabinan (2.3%), galactan (0.4%), and residual lignin (4.4%); the remaining 14.8% of dry mass comprises moisture and ash that were not separately quantified on the certificate of analysis.

Stock solutions of glucose and xylose were prepared at 71.5 mM and 29.2 mM, respectively, delivering glucose and xylose carbon in a 0.74:0.26 mass ratio that matched the glucan:xylan mass ratio in the polymer. Each monomer was added at the carbon mass equivalent of its corresponding polysaccharide fraction in the polymer (5.15 mg glucose-C matching the glucan fraction; 1.78 mg xylose-C matching the xylan fraction; 6.93 mg total monomer carbon per microcosm). In each monomer treatment, only one monomer was delivered with the $^{13}C$ label: 5.15 mg U-$^{13}C$ glucose plus 1.78 mg unlabeled xylose in GLUCOSE; 1.78 mg U-$^{13}C$-xylose plus 5.15 mg unlabeled glucose in XYLOSE. The polymer treatment delivered 8.88 mg of $^{13}C$-labeled carbon per microcosm (approximately 0.52 mg C $g^{-1}$ dry soil). We note that because the monomer amendments were formulated to match the glucan- and xylan-derived carbon contributions of the polymer, the hemicellulose amended microcosms received 28% more C than the monomer mixtures. All monomer-versus-polymer comparisons reported here are consequently drawn on dose-normalized or internally referenced quantities (fractional $^{13}C$ labeling, $\log_2$ fold-change relative to the unamended control, and excess atom fraction) rather than on absolute response per microcosm. Carbon doses are consistent with prior soil stable isotope probing studies[3,4,5]. Full substrate amendment details are summarized in Table S2.

For monomer incubations, 1 mL of stock solution was added to each pot followed by 1 mL of MilliQ water, increasing gravimetric moisture content from approximately 16% to approximately 28% of dry mass (measured mean across harvests, 27.8 ± 8.3%; Table S17). For polymer incubations, hemicellulose was sprinkled onto the soil surface and the addition vials were rinsed twice with 1 mL MilliQ water each to ensure complete transfer, giving the same total 2 mL water addition as the monomer treatments. The two substrate forms therefore differ in their initial spatial distribution as well as in physical form; we note that our experimental design does not allow for us to disentangle their respective effects. Following amendment, microcosms were mixed with a metal spatula for 30 s each and returned to sealed mason jars. Jars were unsealed approximately every three days and equilibrated with room air throughout the experiment to prevent headspace anoxia.

#### Headspace gas sampling and isotope ratio analysis

Headspace gas samples were collected at 1, 2, 4, 8, and 24 hours following substrate addition, and subsequently at two timepoints one hour apart at 72 hours, 1 week, 2 weeks, and 4 weeks. When headspace sampling coincided with jar ventilation, jars were resealed for a minimum of 20 minutes to allow headspace equilibration before sampling. At each time point, a 30mL syringe was equilibrated 3× with the jar headspace before a 10mL aliquot was extracted. Gas samples were collected into 5 mL Wheaton vials that had been flushed five times with $N_2$ before they were fully evacuated. Wheaton vials were stored at room temperature until analysis. Total $CO_2$ concentrations were measured at the UC Davis Stable Isotope Facility using a Thermo Scientific GasBench II coupled to a Thermo Finnigan Delta Plus XL isotope-ratio mass spectrometer. Gas samples were introduced from vials using an autosampler with a two-hole sampling needle and a helium carrier stream at 2.0 mL/min; sample $CO_2$ was pushed into a 100 µL sample loop, flushed, and injected as pulses into the mass spectrometer. Prior to isotopic measurement, water vapor was removed from the gas stream using a Nafion dryer, and $CO_2$ was chromatographically separated from other gases including $N_2O$ using an Agilent PoraPLOT Q GC column (25 m × 0.32 mm ID × 10 µm film thickness, 50°C, 2 mL/min). Calibration of $\delta^{13}C$ values was directly traceable to VPDB through a three-point scale normalization using pure $CO_2$ secondary reference materials (OZ-3, OZ-10, and OZ-40; Oztech Trading Corporation) calibrated against NIST and IAEA certified standard reference materials (NBS 18, NBS 19, and LSVEC); instrumental drift and linearity were corrected using additional secondary reference gases (UCDC1 and UCDC2). Measurement uncertainty for $\delta^{13}C$ was ±0.10‰ or better, determined by replicate measurements of quality control reference materials (UCDC3 and UCDC4) analyzed every ten samples. $\delta^{13}C$ values were subsequently converted into at%$^{13}C$ values, which were used to convert the rate of $^{13}C$ production reported here. We note that the $^{13}C$ enrichment of respired $CO_2$ in amended microcosms exceeded +1,000‰, and scale normalization was anchored on near-natural-abundance reference gases, so $\delta^{13}C$ values above the calibrated range may be subject to an additional scale-extension uncertainty that is not captured by the quoted precision reported in the Supplemental Data.

#### Soil carbon and isotope analysis

At each sacrificial timepoint, 2.5 g wet weight of soil was dried at 80°C for two days and then weighed in triplicate into tin capsules. Bulk soil stable carbon isotope ratios ($\delta^{13}C$, reported relative to VPDB) and total organic carbon content (%C) were measured at the Yale Analytical and Stable Isotope Center (YASIC), a Yale Institute for Biospheric Studies research center, using a Costech ECS 4010 Elemental Analyzer coupled to a Thermo Scientific DeltaPlus Advantage isotope ratio mass spectrometer via a Conflo III interface. Approximately 25 mg of dried, homogenized soil was weighed into tin capsules for combustion; where detector saturation occurred at 25 mg, samples were rerun at 8 mg. Soils at this site are non-calcareous and were not acid-fumigated prior to combustion, so reported %C and $\delta^{13}C$ values refer to total carbon, which we take to approximate organic carbon. Samples were run in randomized order alongside batch quality control standards; analytical precision for $\delta^{13}C$ was ±0.2‰ or better, estimated from the standard deviation of repeated measurements of working standards.

#### Soil exometabolite extraction and metabolomics analysis

For analysis of water-soluble exometabolites at each sacrificial timepoint, 1 mL of MilliQ water was added to 12.5 g (wet weight) of soil. The soil slurry was vortexed for 30 s, centrifuged at 9,800 × g for 10 min at 4°C, and the supernatant (1 mL) was removed by syringe, filtered through a 0.22 µm filter into microcentrifuge tubes (Abdos P10203), and stored at −20°C until analysis at Northwestern University. Filtered exometabolites were analyzed following a previously described protocol[5]. Briefly, ion-paired reversed-phase ultra-high-performance liquid chromatography coupled to high-resolution mass spectrometry (Thermo Scientific Q Exactive Hybrid Quadrupole-Orbitrap) operated in full-scan negative-ionization mode at a resolution of 70,000 over an m/z range of 72–840. Compounds were separated using a Waters Acquity UPLC BEH C18 column (2.1 × 100 mm, 1.7 μm; Waters Corporation, MA, USA) held at 25 °C with a solvent system consisting of solvent A (3% methanol, 15 mM acetic acid, 10 mM tributylamine) and solvent B (100% methanol) delivered at 0.18 mL $min^{-1}$ using the following gradient (25 min, % solvent A): 0 min, 100%; 2.5 min, 100%; 5 min, 80%; 7.5 min, 80%; 10 min, 45%; 12 min, 45%; 14 min, 5%; 17 min, 5%; 20 min, 100%; 25 min, 100%. Metabolites were identified by matching accurate mass and retention time against an in-house standard library using the Metabolomics Analysis and Visualization Engine (MAVEN)[6], and isotopologue peak areas were corrected for natural $^{13}C$ abundance and for tracer purity using IsoCor[7]. Because this procedure recovers only the water-extractable fraction, the reported pools represent exometabolites present in soil pore water rather than intracellular metabolite concentrations. In addition, absolute extraction efficiency from the soil matrix was not determined, so metabolite data should be interpreted as relative temporal trajectories rather than as absolute pool sizes.

Changes in fumarate and malate labeling between timepoints (main-text Fig. 4) were tested with exact one-sided Mann–Whitney U tests on replicate fractional $^{13}C$ labeling ($n = 4$ per timepoint). The decline from 3 to 7 d was significant for both metabolites ($U = 16$, $P = 0.014$, the smallest attainable one-sided exact P for four versus four replicates), whereas the subsequent increase from 7 to 14 d was not (fumarate $U = 8$, $P = 0.56$; malate $U = 14$, $P = 0.057$). One 7-d fumarate replicate (fractional labeling 0.014, versus 0.30–0.48 for the other three) contributed to the variance of that comparison.

#### Nucleic acid extraction

Approximately 3.75 g (wet weight) of soil was flash-frozen in liquid $N_2$ in WhirlPak bags at each sacrificial timepoint and stored at −80°C until extraction. Simultaneous RNA and DNA co-extraction was performed using the Qiagen RNeasy PowerSoil Total RNA and DNA Elution Kit following the manufacturer's protocol. Briefly, soil samples were transferred to PowerSoil RNA/DNA Bead Tubes with bead solution, IRS, and SR1 solutions. Nucleic acids were liberated by adding phenol/chloroform/isoamyl alcohol (25:24:1) and lysing mechanically using a VortexGenie2. Tubes were centrifuged at 2,500 × g for 20 min and the aqueous phase was transferred to a new tube containing 1.5 mL SR3 solution, incubated at 4°C for 15 min, and centrifuged again at 2,500 × g for 15 min to precipitate contaminants. RNA and DNA were precipitated with isopropyl alcohol at −20°C for 30 min, centrifuged at 2,500 × g for 30 min, and eluted separately using the kit's mini-columns. RNA was treated with the Invitrogen TURBO DNA-free Kit to remove residual DNA contamination, and RNA concentration and purity were assessed fluorometrically using the Qubit RNA HS Assay Kit and spectrophotometrically using a NanoDrop 2000. The co-extracted DNA was quantified by Qubit dsDNA HS assay and retained at −80°C for downstream qSIP-DNA analysis (see *Quantitative stable isotope probing of DNA*, below).

**Metatranscriptomic library preparation, sequencing, and processing.** Metatranscriptomic libraries were prepared from 10 ng of total RNA following depletion of ribosomal RNA (rRNA) using QIAseq FastSelect 5S/16S/23S, rRNA Plant, rRNA Yeast, and custom rRNA Algae kits (Qiagen). Following rRNA depletion, RNA was heat-fragmented to approximately 400–500 bp and reverse-transcribed using random hexamer primers and SuperScript II. Second-strand cDNA synthesis was performed using the TruSeq Stranded mRNA workflow (Illumina). The resulting double-stranded cDNA underwent A-tailing and ligation of NEXTFLEX unique dual-index adapters (PerkinElmer), followed by 16 cycles of PCR amplification. Libraries were sequenced on an Illumina NovaSeq 6000 to generate 150-bp paired-end reads (Zeichner et al., in review).

Raw reads were quality-filtered and adapter-trimmed using BBDuk (BBTools v39.33; ktrim=r, k=23, mink=11, hdist=1, tpe, tbo, qtrim=rl, trimq=15, minlen=50). Residual rRNA sequences were identified and removed using SortMeRNA v4.3.4 against the SILVA SSU and LSU reference databases (release 138.1). The remaining reads were assembled de novo using rnaSPAdes v4.0.0 (16 threads; paired reads supplied using --12) and mapped to their corresponding assemblies using BBMap v39.10 (16 threads; interleaved=true; ambiguous=random). Assemblies were functionally annotated using the IMG Annotation Pipeline v5.2.1[8].

**Metatranscriptomic quality control.** Library metrics were evaluated for sequencing depth, read quality-filtering efficiency, assembly rate, contig N50, GC content, and library strandedness before downstream analysis. Mean strandedness was 96.86 ± 3.10% (mean ± s.d.), consistent with successful strand-specific library preparation. Prespecified acceptance thresholds were ≥40% reads passing quality control, ≥70% assembly rate, and ≥85% strandedness. The resulting dataset comprised 74 libraries, including 66 substrate-amended and eight basal or control samples. Exclusions were distributed across treatments and timepoints, leaving at least three biological replicates per treatment–timepoint combination. Per-library quality metrics are reported in Table S1 and summarized in Fig. S1.

Because the libraries were rRNA-depleted rather than poly(A)-selected, the sequencing approach recovered transcripts from both prokaryotic and eukaryotic organisms. However, differences in RNA extraction efficiency, rRNA depletion efficiency, and functional annotation across domains may influence their relative representation. Accordingly, cross-domain comparisons of transcript abundance were interpreted semi-quantitatively.

#### Functional annotation and count matrix construction

Functional annotation count matrices for KEGG Orthology (KO), Clusters of Orthologous Groups (COG), Enzyme Commission numbers (EC), and Pfam protein families were obtained through the Integrated Microbial Genomes and Microbiomes (IMG/M) platform at JGI. Count matrices were parsed from JSON-formatted IMG clustering output using a custom Python parser: KO identifiers were standardized to the "KO:" prefix format, multi-annotation entries (comma-separated identifiers, e.g., "KO:K00013,KO:K15509") were expanded to credit each constituent identifier independently with the read count, and sparse JSON representations were converted to dense matrices with zeros for absent sample-feature combinations. Sample identifiers were mapped from numeric IMG taxon IDs to human-readable short labels using the taxonMapping.txt file. Three nested KO sets are used throughout this supplement and are distinguished explicitly at each use: 17,132 KOs annotated in at least one library; 14,954 KOs detected in at least three of the 74 retained samples, used for relative-abundance and Bray-Curtis computations so that compositional structure is preserved; and 9,127 KOs retained after filtering to features with ≥ 5 counts in ≥ 3 samples and removal of zero-variance features, used for all model-based differential-abundance and interaction testing.

#### Differential transcript abundance and temporal trajectory analysis

KO-level transcript counts were analyzed using DESeq2 v1.46[9]. For differential transcript abundance analysis, a combined group factor was defined by concatenating treatment identity and nominal incubation time (e.g., GLUCOSE_2h, HEMICELLULOSE_72h). This factor was used as the sole term in the DESeq2 design (~ group), with the unamended control_0h group serving as the reference for treatment–timepoint comparisons. To accommodate the high sparsity of metatranscriptomic count matrices from complex soil communities, size factors were estimated using the positive-count method (type = "poscounts"), which calculates geometric means from nonzero counts when estimating normalization factors. Gene-wise dispersions were estimated using DESeq2, and $\log_2$ fold-change estimates were moderated using adaptive shrinkage implemented in the *ashr* package[10]. The *ashr* estimator was selected because it supports arbitrary contrasts without requiring the comparison of interest to be represented by a specific model coefficient, facilitating comparisons across the large number of treatment–timepoint groups. Differential transcript abundance was considered significant at a Benjamini–Hochberg-adjusted $P$ value $< 0.05$[11], unless otherwise specified. Complete results for all treatment–timepoint comparisons are provided in Table S4.

To identify KOs whose temporal trajectories differed among substrate groups, transcript counts were variance-stabilized using DESeq2. Size factors and gene-wise dispersions were estimated under a treatment × timepoint group design, and the variance-stabilizing transformation (VST) was applied with blind = FALSE to account for the experimental design. Ordinary least-squares regression models were then fitted to VST-transformed counts from substrate-amended samples. The full model included substrate group, a natural cubic spline of $\log_{10}$-transformed incubation time (3 degrees of freedom), and their interaction, whereas the reduced model retained both main effects but omitted the interaction. Natural cubic splines were implemented using the ns() function in the R *splines* package[12]. Nested models were compared using an F-test to evaluate whether temporal transcript abundance trajectories differed among substrate groups. $P$ values were adjusted using the Benjamini–Hochberg procedure, identifying 2,959 KOs with significant substrate-dependent temporal trajectories (FDR $< 0.05$).

#### Comparison of substrate-specific transcriptional responses

To assess whether glucose and xylose elicited sufficiently similar community-level transcriptional responses to support pooling into a single monomer group, we compared KO-level transcript abundances across substrate treatments. Counts were variance-stabilized using PyDESeq2[13]with blind variance-stabilizing transformation (VST). At each matched incubation timepoint, Welch’s $t$-tests were performed independently for glucose versus xylose, glucose versus hemicellulose, and xylose versus hemicellulose. For each KO and treatment pair, $P$ values were combined across timepoints using Fisher’s method, implemented in SciPy v1.17.1[14]. Combined *P* values were adjusted for multiple testing using the Benjamini–Hochberg false discovery rate (FDR) procedure[11], with significance defined as FDR < 0.05. No KOs differed significantly between glucose and xylose treatments (0 of 11,215 tested), whereas 2,307 KOs (20.6%) differed between glucose and hemicellulose and 2,416 KOs (21.5%) differed between xylose and hemicellulose. These results indicate substantially greater similarity between the two monomer treatments than between either monomer treatment and hemicellulose, supporting their aggregation for subsequent analyses.

#### Community ordination and multivariate analysis of metatranscriptomic profiles

To characterize differences in community-level transcriptional profiles across substrate treatments and incubation times, we performed principal coordinates analysis (PCoA) of Bray–Curtis dissimilarities[15]. KO relative abundances were calculated by dividing each sample's raw KO counts by the total counts assigned to all 14,954 KOs detected in at least three samples. This broader feature set was used instead of the 9,127 KOs retained after differential-abundance filtering to preserve the detected transcript composition. Pairwise Bray–Curtis dissimilarities were calculated across the 74 retained metatranscriptomic libraries using scipy.spatial.distance[14]. PCoA was performed by eigendecomposition of the double-centered squared dissimilarity matrix[16]. Because Bray–Curtis dissimilarities can produce negative eigenvalues, the proportion of variation represented by each positive-eigenvalue axis was calculated relative to the sum of positive eigenvalues ($\lambda_i/\Sigma\lambda^+$). The first two principal coordinates (PCo1 and PCo2) were used to visualize differences among treatments and incubation times.

Treatment-associated differences in multivariate transcript composition were evaluated using permutational multivariate analysis of variance (PERMANOVA[17]), with 9,999 permutations. Separate analyses were conducted at each incubation timepoint to test for differences among substrate treatments, and an analysis across all samples evaluated differences among combined treatment–timepoint groups. To summarize the relative contributions of treatment and incubation time to community variation, additional one-factor PERMANOVAs were performed separately for treatment (pooling timepoints), incubation time (pooling treatments), and combined treatment–timepoint groups. An approximate interaction contribution was calculated by subtracting the treatment-only and time-only $R^2$ values from the combined-group $R^2$. Because these analyses did not jointly partition variation among model terms, the resulting $R^2$ estimates are descriptive and do not represent independent or formally tested treatment, time, and interaction effects. Results are reported in Figs. S9 and S10 and Supplementary Data SD8–SD10.

The robustness of the Bray–Curtis PCoA results was assessed using complementary ordination approaches. Non-metric multidimensional scaling (NMDS[18]) was performed using the same Bray–Curtis dissimilarity matrix, yielding a normalized Kruskal stress-1 value of 0.132 (74 libraries, 10 initializations, random seed 42) (Fig. S8; coordinates in Table S3). Principal component analysis (PCA) was also performed on KO counts variance-stabilized using DESeq2 v1.50.2[9]. Transformed abundances were standardized relative to the mean and standard deviation of unamended control samples, with control standard deviations of zero replaced by one to retain mean-centered features without scaling. PCA was implemented using scikit-learn[19]. Bray–Curtis PCoA, NMDS, and variance-stabilized PCA yielded qualitatively concordant patterns, with substrate treatment producing the primary separation among communities. An additional ordination based on Aitchison distances was performed to evaluate sensitivity to the choice of dissimilarity metric ([20]; Supplementary Note S3).

To quantify the displacement of monomer-amended communities along PCo1 during the period of maximum separation, scores from glucose- and xylose-amended microcosms collected at 72 and 168 h (n = 15 samples across both treatments and timepoints) were compared with unamended soil controls collected at 0 h (n = 4) using a two-sided Mann–Whitney U test. This pooled comparison was used to assess the overall displacement of monomer-amended communities relative to the initial unamended community rather than to estimate treatment-specific or timepoint-specific effects.

#### Spline-based interaction screen for treatment × time effects

To identify KO features whose temporal expression trajectories differed qualitatively between substrate physical forms rather than differing only in magnitude or rate, we performed a spline-based F-test for treatment × time interaction, which was implemented in the R *splines* package . Glucose and xylose samples were pooled as a single "Monomer" group, justified by the time-controlled pairwise differential-abundance analysis described above, yielding 66 amended samples (43 Monomer; 23 Hemicellulose) after the QC exclusions described above; the 8 unamended control samples were excluded because the interaction term is defined only across amended treatments.

The full filtered KO count matrix was variance-stabilized using R DESeq2 v1.50.2 (design = ~cond_combined, where cond_combined is a factor variable encoding each treatment × timepoint combination as a separate level; blind = FALSE)[9,12]. VST was performed in R rather than in pyDESeq2 because the two implementations produced systematically different VST outputs in our hands (pyDESeq2 VST output remained on near-raw scale, variance ~627, versus R DESeq2 VST, variance ~0.065); the R implementation matched the published behavior of the underlying DESeq2 method.

For each of the 9,127 filtered KOs, two ordinary least squares models were fit on the VST-transformed expression vector across the 66 amended samples:

**Full model:** VST ~ substrate_group + ns(log_time, df = 3) + substrate_group:ns(log_time, df = 3)

**Reduced model:** VST ~ substrate_group + ns(log_time, df = 3)

where *substrate_group* is a two-level factor (Monomer, Hemicellulose) and *ns(log_time, df = 3)* is a natural cubic spline basis with three degrees of freedom on natural-log-transformed incubation time (R *splines::ns* function, with internal knots placed at the 33rd and 67th percentiles of log_time across samples). The full and reduced models differ only in the inclusion of the substrate × time interaction term. Three degrees of freedom on the spline were selected because they provide sufficient flexibility to capture non-monotonic temporal dynamics (rise-and-fall trajectories common in microbial response data) without overfitting given the available timepoints[21].

The interaction F-statistic for each KO was computed as the nested-model F-test:

$$F = \frac{R\frac{SS_{reduced} - RSS_{full}}{df_{interaction}}}{RSS_{full}/df_{residual}} \left(Supplemental\ \ Eqn.1\right),$$

where RSS_reduced and RSS_full represent the residual sums of squares for the reduced and full models, respectively; df_interaction denotes the degrees of freedom associated with the substrate-group × time interaction (df_interaction = 3), and df_residual denotes the residual degrees of freedom of the full model ( df_residual = 58 for 66 samples and the model specification above). The resulting F-statistic tests whether including the interaction significantly improves model fit, indicating that temporal transcript abundance trajectories differ among substrate groups. p-values were obtained from the F distribution under the null hypothesis of no interaction and corrected for multiple testing using Benjamini–Hochberg with $\alpha = 0.05$[11]. This procedure identified 2,959 KOs (32.4% of the 9,127 tested) with significant treatment × time interaction (FDR < 0.05), defining the set of features whose temporal expression trajectories cannot be described as rate variants of a single common shape but instead exhibit qualitatively distinct temporal profiles between Monomer and Hemicellulose. The full output of the spline interaction screen is provided in Supplementary Data SD4, with columns for KO ID, KO description, KEGG pathway category, F-statistic, raw p-value, BH-adjusted p-value, and retention flag.

**Identification of temporal transcriptional programs.**

The 2,959 KOs with significant treatment × time interaction were partitioned into co-regulated temporal programs using k-means clustering on centered $\log_2$ fold-change trajectories. For each KO, we computed a 13-element trajectory vector consisting of the mean shrunken $\log_2$ fold-change versus control_0h at each of 13 conditions: six monomer timepoints (2, 8, 24h, 3d, 7d, and 14d, pooled across glucose and xylose) and seven hemicellulose timepoints (2, 8, 24h, 3d, 7d, 14d and 28d). Each KO's trajectory was then row-mean-centered so that clustering operated on trajectory shape rather than on absolute expression level.

K-means clustering was applied to centered KO-level transcriptional trajectories to identify groups of KOs with similar temporal responses independently of differences in their overall transcript abundance. Clustering was implemented using scikit-learn (KMeans; random_state=42, n_init=20[19]), with the number of clusters (k) varied from 2 to 10. Cluster assignments and the selection of k were based exclusively on transcriptional trajectory shapes; functional annotations and metabolomic measurements were not used to define or select clusters and were examined only after the transcriptional programs had been established.

The number of clusters was evaluated using the elbow method, based on within-cluster sum of squares (inertia[22]), and silhouette scores[23]. We selected $k = 3$ as a parsimonious representation of the major temporal trajectories. Increasing k from 2 to 3 reduced inertia by 340.7 (15.4%), whereas increasing k from 3 to 4 yielded a smaller reduction of 208.7 (11.2%), representing a 39% decline in marginal improvement. The discrete second difference of the inertia curve was greatest at $k = 3$ (132.0), compared with 68.0 at $k = 4$. The three-cluster solution accounted for 36.2% of the variation in the original, uncentered $\log_2$ fold-change trajectories, measured as the ratio of between-cluster to total sums of squares, and yielded a Calinski–Harabasz index of 836.9[24]. Silhouette scores were highest at $k = 2–3$, with only modest differences across $k = 3–6$. Together, these criteria supported a three-cluster solution that captured the major temporal patterns without unnecessary subdivision. Inertia and silhouette scores are presented in Fig. S11, with underlying metrics in Supplementary Data SD5. An alternative five-cluster solution is presented in Figs. S11 and S12 and Table S16.

Following clustering, three descriptive statistical analyses were used to characterize differences among programs. First, centered KO-level $\log_2$ fold-changes were compared among programs at each monomer timepoint using Kruskal–Wallis tests ($P < 0.001$ at all timepoints[25]). Second, the timepoint of maximum mean $\log_2$ fold-change was determined for each KO, and the distributions of peak times were compared among programs using a Kruskal–Wallis test ($H = 735$, $P < 0.001$). The proportion of KOs peaking at each program's modal timepoint is reported in the main text. Third, the association between program membership and functional subcategory (Table S9) was evaluated using a chi-square test of independence on the program × functional-subcategory contingency table ($\chi^2 = 2,506$, $P < 0.001$). Because individual KOs are not independent biological replicates and program membership was defined using the same transcriptional trajectories, these analyses describe differences within the clustered dataset rather than providing independent statistical evidence for treatment effects.

The three programs were assigned biologically descriptive names after clustering, based on their temporal trajectories, KEGG functional annotations, and taxonomic composition (Supplementary Data SD6). **P1, monomer growth response** (P_EARLY_MONO; 937 KOs), peaked at approximately 3 days and was dominated by bacterial annotations associated with glycolysis, the tricarboxylic acid cycle, ribosomal functions, and molecular chaperones, consistent with an early growth-associated response. **P2, late succession and recycling** (P_LATE_MONO; 902 KOs), peaked at approximately 14 days and included 117 fungal or other eukaryotic KOs (13.0% of program members). Enrichment of amino acid catabolism, chromatin remodeling, and cell-cycle functions was consistent with later community succession and biomass recycling. **P3, hemicellulose-associated expression** (P_HEMI; 1,120 KOs), exhibited a relatively sustained transcriptional profile (Spearman $\rho = 0.57$, $P = 0.20$; seven timepoints), while its relative transcript abundance declined in response to monomers. P3 was enriched for functions associated with surface attachment, amino acid biosynthesis, proteolysis, and carbohydrate-active enzymes, consistent with maintenance of a polymer-acquisition-associated transcriptional state.

Together, P1–P3 comprised all 2,959 KOs exhibiting significant substrate-dependent temporal trajectories ($937 + 902 + 1,120 = 2,959$). Program identifiers used throughout the main text and supplement correspond to the machine-readable labels P_EARLY_MONO, P_LATE_MONO, and P_HEMI, respectively. Complete program assignments, functional annotations, and KO-level peak times are provided in Table S8, with alternative $k = 5$ assignments in Table S16. The robustness of the three-program partition to clustering methodology was further assessed using weighted gene co-expression network analysis (WGCNA[26]; Supplementary Note S4).

#### Program–metabolite coupling

**Temporal normalization for cross-measurement comparisons.** To visualize the temporal relationships among transcriptional responses, DNA-qSIP enrichment, metabolite $^{13}C$ labeling, and excess $^{13}C$-$CO_2$ production rates, each signal was independently min–max normalized to the interval 0–1 across the displayed timepoints (Supplementary Equation 1). Specifically, $x\_norm = (x − x\_min)/(x\_max − x\_min)$, where $x\_min$ and $x\_max$ represent the minimum and maximum values of each signal over the displayed timepoints. Normalization was performed separately for each measurement and treatment, preserving temporal patterns while removing differences in units and magnitude. The resulting trajectories were used for visual comparison in Fig. 5A–C; normalization did not affect the correlation analyses described below. Signals with zero temporal range were assigned 0.5 at every displayed timepoint.

**Temporal correlations between transcriptional programs and metabolite labeling.** To evaluate whether transcriptional program trajectories covaried with the incorporation of substrate-derived $^{13}C$ into central metabolic pools, Spearman's rank correlation coefficient ($\rho$) and Pearson's correlation coefficient (r) were calculated between program-level mean $\log_2$ fold-change and metabolite fractional $^{13}C$ labeling at matched incubation times. Metabolite fractional labeling was calculated as $\Sigma(i \times f_i)/nC$ from IsoCor-corrected isotopologue distributions, where $f_i$ is the fractional abundance of isotopologue M+i and nC is the number of carbon atoms in the metabolite. Correlations were calculated using unnormalized values.

For each program–metabolite–treatment combination, mean transcriptional responses were calculated across member KOs and biological replicates at each timepoint, and metabolite fractional labeling was averaged across biological replicates. Correlations were then calculated across matched timepoint means rather than individual replicates, reflecting the objective of identifying temporal covariation without treating biological replicates as independent temporal observations. Metatranscriptomic and metabolomic measurements were matched at 2, 8, 24, 72, 168, 336, and 672 h, yielding six matched timepoints for monomer treatments and seven for hemicellulose. Baseline metabolomic samples collected before substrate addition were excluded because they contained no amendment-derived $^{13}C$.

Spearman's $\rho$ was used as the primary measure of association because it captures monotonic relationships without assuming linearity; Pearson's r was reported as a complementary measure. Given the limited number of matched timepoints, two-sided Spearman correlation P values were calculated by exhaustive permutation of one temporal trajectory, enumerating all $n!$ possible orderings (720 for $n = 6$; 5,040 for $n = 7$).

Figure 5 shows the strongest positive glucose program–metabolite correlations for P1 (N-acetyl-alanine) and P2 (aspartate), as well as succinate for P1. For P3 under hemicellulose, the plotted metabolite signal is the five-metabolite TCA-cycle mean described in Supplementary Note S2. To account for selection among candidate metabolites, a selection-adjusted P value (P_selection) was calculated using a max-statistic permutation procedure[27]. The program trajectory was permuted across all $n!$ orderings, and the maximum absolute Spearman correlation across candidate metabolites was recorded for each permutation. P_selection was defined as the proportion of permutations for which this maximum equaled or exceeded the observed maximum absolute correlation, thereby accounting for the metabolite search within each program. For the glucose treatment, P_selection was 0.028 for P1 (N-acetyl-alanine; 20/720 permutations) and 0.025 for P2 (18/720 permutations). Program-level correlations are provided in Supplementary Data SD7, and Table S14 summarizes the within-program KO–metabolite correlations.

#### Quantitative stable isotope probing of DNA

DNA quantitative stable-isotope probing (qSIP) followed Hungate et al.[28] using the Lawrence Livermore National Laboratory high-throughput SIP workflow[29]. DNA buoyant-density distributions were compared between $^{13}C$-amended microcosms and unamended, time-zero controls (four biological replicates), which provided the shared unlabeled reference across treatments and timepoints. For each amplicon sequence variant (ASV), the resulting excess atom fraction (EAF) estimates incorporation of amendment-derived $^{13}C$ into DNA; it does not directly quantify absolute growth or total carbon uptake.

#### Cesium chloride gradient ultracentrifugation

Approximately 3 µg of purified co-extracted DNA per sample was loaded into 5.1-mL polyallomer ultracentrifuge tubes (Beckman Coulter, 342412) containing CsCl in Tris–EDTA buffer (pH 8.0; initial mean density 1.725–1.730 g $mL^{-1}$). Gradients were centrifuged at 176,284 × g for 108–136 h at 20 °C in an Optima XE-90 ultracentrifuge equipped with a VTi65.2 rotor (Beckman Coulter). Approximately 22 fractions (~250 µL each) were collected using an Agilent 1260 Infinity II isocratic pump and fraction collector. Fraction buoyant densities were determined by refractometry (Reichert AR200) and converted to CsCl densities following Hungate et al.[28].

DNA was recovered from individual fractions using a Hamilton Microlab STAR liquid handler. Each fraction received 500 µL of precipitation solution (30% PEG 6000, 1.6 M NaCl) and 35 µL of 1:5-diluted GlycoBlue (Invitrogen, AM9515). After overnight incubation at room temperature, fractions were centrifuged at 4,198 × g for 5 h at 10 °C. Pellets were washed with 950 µL of 70% ethanol, centrifuged at 4,198 × g for 1.5 h at 10 °C, and resuspended in 40 µL of 1× Tris–EDTA (pH 7.5). DNA concentrations were determined by PicoGreen fluorescence (Invitrogen, P7581).

#### Density binning

To balance density resolution with DNA input requirements for qPCR and amplicon library preparation, the lightest fractions (1.6700–1.6948 g $mL^{-1}$) were pooled into one light bin and the heaviest fractions (1.7270–1.7418 g $mL^{-1}$) into one heavy bin, each targeting approximately 40 ng DNA. Approximately five central fractions were retained individually. Bin boundaries were selected using an empirical 0.2 ng $µL^{-1}$ DNA-concentration threshold and applied consistently to labeled samples and unlabeled controls, producing approximately seven density-resolved measurements per sample. Pooling reduces density resolution at the gradient extremes and could attenuate estimated shifts for strongly labeled ASVs; the magnitude of any bias was not independently quantified.

#### Marker-gene quantification and amplicon sequencing

Bacterial and archaeal 16S rRNA gene and fungal ITS copy numbers were quantified in each density-resolved fraction by qPCR (Applied Biosystems 7500 Fast; three technical replicates). The 16S V4 region was amplified using primers 515F/806R[30,31]. Standards consisted of cloned Salmonella enterica serovar Enteritidis amplicons ($1.4 \times 10^7$–$1.4 \times 10^1$ copies per reaction; mean amplification efficiency 90.4%; $r^2 \geq 0.997$). Fungal ITS was quantified using ITS4-Fun and 5.8S-Fun primers with a hydrolysis probe (FAM-CTSGCATCGATGAAGAACGCAGC-MGBNFQ[32]). Standards were cloned Serendipita vermifera amplicons ($2.9 \times 10^8$–$2.8 \times 10^2$ copies per reaction; $r^2 \geq 0.999$).

Amplicon libraries targeted the bacterial and archaeal 16S V4 region (515F/806R) and fungal ITS2 region (ITS4/5.8S-Fun), following a two-step PCR procedure adapted from the Illumina 16S Metagenomic Sequencing Library Preparation Guide with locus-specific primers substituted. Libraries were sequenced on an Illumina NextSeq 2000 (2 × 300 bp). For each fraction or pooled bin, ASV relative abundance was multiplied by qPCR-derived marker-gene copy abundance to estimate ASV-specific gene-copy abundance. These estimates reflect marker-gene copies, not cell counts.

#### Sequence processing

Demultiplexed 16S and ITS2 reads were processed using cutadapt[33] and DADA2[34]. Primer and adapter sequences were removed before quality-based truncation, denoising, paired-read merging, and chimera removal. Taxonomy was assigned against SILVA 138.2 SSU[35] for 16S ASVs and UNITE v10.0[36] for fungal ASVs, using a minimum bootstrap confidence of 50%. Sequence alignments and phylogenetic trees were generated with MAFFT[37] and FastTree[38], respectively. ASVs lacking phylum-level assignments and sequences classified as mitochondrial or chloroplast were excluded.

#### ASV-level weighted-average density and excess atom fraction

For ASV i, weighted-average buoyant density (WAD) was calculated across density-resolved measurements j as the marker-gene-copy-weighted mean density[28]:

$$WAD_i = \left( \Sigma_j \, d_j \, n_{ij} \right) / \left( \Sigma_j \, n_{ij} \right)$$

(*Supplementary Eqn S2)*

Where $d_j$ is the measured density of fraction j (or the mean density of the constituent fractions for a pooled bin), and $n_{ij}$ is the estimated marker-gene copy abundance of ASV i in that measurement. The buoyant-density shift was calculated relative to the unamended controls:

$$\Delta d_i = WAD_{i,^{13}C} - WAD_{i,control} \quad (\textit{Supplementary Eqn S3})$$

ASV-specific $^{13}C$ EAF was estimated using qSIP2 v0.23.9[39], with 1,000 bootstrap iterations and random seed 42. Supplementary Equation S4 summarizes the relationship between buoyant-density shift and EAF, with the GC-dependent calculation implemented in qSIP2:

$$EAF_i \approx \Delta d_i / \Delta d_{max,i}(GC) \quad (\textit{Supplementary Eqn S4})$$

where $\Delta d_{max,i}(GC)$ denotes the expected maximum shift for fully $^{13}C$-labeled DNA at the inferred GC content of ASV i. Two sets of ASV detection thresholds were applied. For the pooled analysis, ASVs were required to be detected in at least three unlabeled sources (from seven available: four unamended controls and three basal soil replicates) and at least five labeled sources, with detection in at least three density fractions per source. For the per-treatment × timepoint analyses used in Fig. 1, thresholds were reduced to at least two unlabeled sources, two labeled sources, and two density fractions per source to accommodate the smaller number of biological replicates within each comparison. ASVs were classified as $^{13}C$-enriched when their EAF point estimates exceeded zero; this classification was not based on exclusion of zero by an ASV-level confidence interval.

#### Community summaries and abundance-class contributions

Unweighted and read-abundance-weighted community mean EAF were calculated as defined in Equations 1 and 2 of the main Methods. For the day-3 glucose comparison, we retained signed 16S EAF estimates and paired each ASV with its read count pooled across glucose-labeled fractions and replicates at that harvest. We resampled these pairs with replacement 2,000 times (seed = 42), recalculating both means and their ratio in each draw. The 2.5th and 97.5th percentiles give the interval for the ratio. The lower-tail fraction is the proportion of draws in which the weighted mean was at or below the unweighted mean. These resamples describe sensitivity to ASV composition. Weighting taxon-specific EAF by relative abundance follows Sokol et al.[40]. We assigned ASVs to four classes by mean read-based relative abundance across labeled treatment × timepoint combinations, excluding controls (>1%, 0.1–1%, 0.01–0.1%, and <0.01%). Each abundance class contributed the sum of its member ASVs’ relative-abundance-weighted EAF values to the community total, as defined in the main Methods. Class-level 95% confidence intervals were obtained from 2,000 bootstrap resamples of ASVs and quantify sensitivity to ASV composition rather than uncertainty among independent biological microcosms (Fig. S5).

For the taxonomic decomposition in Fig. 1G–I, each group’s contribution to the unweighted community mean EAF was its mean ASV EAF multiplied by its fraction of all included ASVs. This

ASV-count-scaled contribution is distinct from read-abundance weighting and is defined in the main Methods. Taxa growing on unlabeled carbon may exhibit low EAF even when metabolically active.

#### Computational software and reproducibility

Computational analyses were performed in Python 3.12 and R 4.5.2. Python packages included NumPy and pandas for numerical computation and data manipulation; SciPy for statistical analyses and hierarchical clustering; scikit-learn v1.8.0 for k-means clustering, principal component analysis (PCA), and nonmetric multidimensional scaling (NMDS); PyDESeq2 v0.5.4 for differential transcript abundance analysis and $\log_2$ fold-change shrinkage; statsmodels v0.14.6 for multiple-testing correction; and matplotlib for visualization. PERMANOVA was performed on Bray–Curtis and Aitchison distance matrices using scikit-bio (skbio.stats.distance.permanova; 9,999 permutations). Centered log-ratio transformation and Aitchison ordination were implemented using scikit-bio v0.5.8 (Supplementary Note S3). Exact permutation tests for program–metabolite correlations were implemented in Python by exhaustively enumerating permutations of matched timepoint means. Weighted gene co-expression network analysis was implemented in Python using a topological overlap matrix derived from Pearson correlations, followed by hierarchical clustering with SciPy.

In R, DESeq2 v1.50.2 was used for variance-stabilizing transformation in the temporal spline interaction analysis, the base splines package for natural cubic spline construction, qSIP2 v0.23.9 for quantitative stable isotope probing, and tidyverse packages for data manipulation. Analysis code and supplementary data are archived at 10.5281/zenodo.24294246.

#### Use of artificial intelligence tools

Exploratory data analysis was supported in part by Edison Scientific (Edison Scientific, Inc.; https://platform.edisonscientific.com), an AI-assisted scientific analysis platform. Claude Code (Anthropic) assisted with code development, analysis, figure generation, and supplementary table compilation. All analytical decisions, computational workflows, statistical results, and manuscript content were developed and reviewed by the authors, who take full responsibility for the accuracy and integrity of the work.

### *Supplementary Notes*

### Supplementary Note S1. Headspace $CO_2$ and bulk soil $^{13}C$ calculations

#### Rationale

Together, headspace $CO_2$ and bulk soil $^{13}C$ constrain the fate of added $^{13}C$ between respired and retained carbon. Excess $^{13}C$ in $CO_2$ quantifies labeled substrate carbon respired, whereas excess $^{13}C$ in bulk soil captures carbon retained in condensed-phase pools, including microbial biomass, necromass, and sorbed metabolites, without distinguishing among these pools. Respiration and bulk soil $^{13}C$ recovery are shown in Figures S3 and S2, respectively; sampling, instrumentation, and calibration are described in Supplementary Materials and Methods.

#### Sampling design

Early $CO_2$ production rates (1, 2, 4, 8, and 24 h) were estimated from repeated, non-destructive headspace measurements of the same sealed jars to resolve the rapid initial response. At 3, 7, 14, and 28 d, rates were estimated from two headspace measurements collected from each jar 1 h apart. Because these sampling designs have different error structures, early- and late-timepoint rates are shown with distinct markers in Figure S3.

#### $CO_2$ production calculations

$CO_2$ mixing ratios (ppm) were converted to $CO_2$-C mass per jar using the ideal gas law, based on headspace volume and the pressure and temperature at sampling. $CO_2$ production rates (mg C $g^{-1}$ dry soil $h^{-1}$) were then calculated from paired measurements as

$$flux = \frac{C_{T1} - C_{T0}}{m_{soil} \times \Delta t} \qquad (Supplementary\ Eqn.5)$$

where $C_{T0}$ and $C_{T1}$ are the headspace $CO_2$-C masses at the beginning and end of each interval, $m_{soil}$ is dry soil mass, and $\Delta t$ is the elapsed time between measurements (1 h for late timepoints and variable for early timepoints).

$^{13}C$-specific $CO_2$ production rates were calculated analogously from headspace $^{13}C$ mass, obtained by multiplying total $CO_2$-C mass by the $^{13}C$ atom fraction. Atom% $^{13}C$ was calculated from $\delta^{13}C$ relative to VPDB. Values more than three standard deviations from the treatment-by-timepoint mean were flagged for inspection but retained; no samples were excluded.

##### Bulk soil $^{13}C$ recovery

Bulk soil carbon, nitrogen, and $\delta^{13}C$ (VPDB) were measured by EA-IRMS as described in Supplementary Materials and Methods (analytical precision: ±0.2‰ for $\delta^{13}C$ and ±0.3 percentage points for carbon content). Excess $^{13}C$ retained in bulk soil was calculated as

$$excess\ ^{13}C = \left( at\%\ ^{13}C_{sample} - at\%\ ^{13}C_{control} \right) \times C_{total} \times m_{soil} \quad (Supplementary Eqn. 6)$$

where excess atom% $^{13}C$ is the difference between sample and control atom% $^{13}C$, $C_{total}$ is the soil carbon concentration, and $m_{soil}$ is dry soil mass.

Recovery was expressed as a percentage of the $^{13}C$ added in each treatment (5.15 mg for glucose, 1.78 mg for xylose, and 8.88 mg for hemicellulose; Table S2) and is reported for each sample in Table S13. Because excess $^{13}C$ is calculated as the difference between sample and background $^{13}C$ abundance, uncertainty increases as enrichment approaches background. Relative uncertainty was therefore greatest for the xylose treatment, which received the smallest $^{13}C$ addition.

#### Supplementary Note S2. Bootstrap initial-rate ratios for glucose- versus xylose-derived $^{13}C$ labeling

##### Rationale

Main-text Fig. 4 compares the initial rates at which glucose- and xylose-derived $^{13}C$ accumulated in water-extractable central metabolites. Because the glucose and xylose treatments received different amounts of labeled carbon (5.15 and 1.78 mg, respectively; Table S2), we compared fractional $^{13}C$ labeling rather than absolute labeled-carbon abundance, allowing comparisons across metabolite pools of different sizes. Glucose-to-xylose (G/X) rate ratios greater than 1 indicate faster initial accumulation of glucose-derived carbon under the experimental conditions. Although differences in substrate supply may contribute to these patterns, the approximately 9.6-fold difference in aggregate TCA-cycle labeling rates exceeded the 2.9-fold difference in labeled carbon supplied, consistent with preferential incorporation of glucose-derived carbon into central metabolism.

##### Fractional $^{13}C$ labeling

For each metabolite and sample, fractional $^{13}C$ labeling was calculated as

$$fractional\ {}^{13}_{❑}Clabeling = \sum \frac{(i \times f_i)}{nC} (Supplementary\ \ Eqn.7)$$

where $f_i$ is the IsoCor-corrected fractional abundance of isotopologue M+i and $n_C$ is the number of carbon atoms in the metabolite. This metric represents the mean fraction of carbon atoms derived from $^{13}C$ above natural abundance, ranging from 0 for unlabeled carbon to 1 for complete labeling.

#### Initial-rate estimation

For each metabolite and treatment, we estimated the initial labeling rate as the slope of fractional $^{13}C$ labeling against $\log_{10}$-transformed incubation time, using measurements through 72 h (2, 8, 24, and 72 h). This interval captures the initial rise in labeling before the approximately 3-d P1→P2 transcriptional transition (main-text Figure 3), after which substrate depletion and community turnover caused several metabolite pools to plateau or decline. Regressions were fit to timepoint means from four biological replicates and required measurements at a minimum of three timepoints.

For metabolites with near-zero xylose slopes over this interval (citrate, α-ketoglutarate, and lactate), division by the xylose slope did not yield a stable G/X ratio; ratios were therefore not reported for these metabolites.

#### Bootstrap uncertainty

Uncertainty in each G/X ratio was estimated by non-parametric bootstrap with 10,000 iterations (seed = 42). Within each iteration, biological replicates were resampled with replacement at each timepoint, timepoint means were recalculated, glucose and xylose slopes were refit, and their ratio was recorded. We omitted iterations with a zero denominator and reported a ratio only when the 95% bootstrap interval for the xylose slope excluded zero.

We report the bootstrap median G/X ratio and its 95% confidence interval (2.5th–97.5th percentiles). We also report P(G > X), the fraction of bootstrap iterations in which the glucose slope exceeded the xylose slope; this quantity is descriptive and is not a p-value. A G/X ratio was considered significant when its 95% confidence interval excluded 1. The bootstrap captures replicate-level variability but not uncertainty associated with the selected time window or log-linear model. No multiple-testing correction was applied across individual metabolites, so results near the significance threshold should be interpreted cautiously.

For the aggregate TCA-cycle comparison, fractional labeling was first averaged across citrate, α-ketoglutarate, succinate, fumarate, and malate within each sample, before resampling whole biological samples with replacement within each treatment and harvest. In each iteration, we fitted the glucose and xylose slopes to the four harvest means through 72 h and calculated their ratio. This comparison was specified independently of the individual-metabolite tests.

##### Results

Seven metabolites had G/X initial-rate ratios with 95% confidence intervals excluding 1: pyruvate (11×, 95% CI 9–18), succinate (23×, 14–47), fumarate (6×, 5–8), malate (7×, 6–9), aspartate (36×, 19–60), glutamate (4×, 3–6), and N-acetyl-alanine (22×, 17–30). The aggregate TCA-cycle comparison likewise showed faster accumulation of glucose-derived $^{13}C$ (9.57×, 95% CI 7.25–15.83; $P(G > X) > 0.999$; Fig. S20).

For citrate, α-ketoglutarate, and lactate, xylose-derived $^{13}C$ remained near background during the first 72 h while glucose-derived $^{13}C$ increased, preventing estimation of a stable G/X ratio. These metabolites therefore qualitatively support, but were not included among, the metabolites for which finite rate ratios were estimated.

#### Supplementary Note S3. Aitchison-distance ordination as a sensitivity analysis

##### Rationale

Bray–Curtis dissimilarity is weighted toward abundant transcripts, so the main-text ordination (Figure 2) emphasizes strongly induced, treatment-specific responses. To test whether treatment separation was robust to distance metric and identify patterns among lower-abundance transcripts, we repeated the ordination using Aitchison distance on centered log-ratio (CLR)-transformed KO relative abundances. This approach gives greater relative weight to low-abundance features and accounts for the compositional nature of sequencing data[20,41].

##### Methods

We performed the Aitchison analysis using the same KO count matrix as the Bray–Curtis ordination. The matrix contained 17,132 KOs across 74 retained samples and was filtered to 14,954 KOs detected in at least three samples. Because the centered log-ratio (CLR) transformation cannot accommodate zeros, we added a pseudocount of 1 to all entries before transforming each sample. Aitchison distances were then calculated as the Euclidean distances between CLR-transformed samples.

We performed principal coordinates analysis (PCoA) on the resulting Aitchison distance matrix using the same procedure as for the Bray–Curtis analysis. Treatment effects were tested by PERMANOVA with 9,999 permutations and a fixed random seed (42), using three comparisons: monomers versus hemicellulose (with glucose and xylose pooled), all three treatments separately (glucose, xylose, and hemicellulose), and glucose versus xylose.

To assess whether glucose and hemicellulose trajectories converged along the dominant axis of variation, we calculated the mean PCo1 position of each treatment at each timepoint and tracked the distance between their PCo1 centroids across shared timepoints (2–336 h). This analysis therefore tests convergence along Aitchison PCo1 rather than convergence across the full multivariate transcriptional space.

#### Results

The Aitchison PCoA explained 22.1% and 13.4% of the variance along PCo1 and PCo2, respectively, compared with 31.4% and 16.0% for the Bray–Curtis PCoA. PERMANOVA confirmed significant transcriptional separation between monomers and hemicellulose ($F = 6.54$, $R^2 = 0.093$, $p < 0.0001$) and among the three individual treatments ($F = 3.66$, $R^2 = 0.104$, $p < 0.0001$). Glucose and xylose remained indistinguishable ($F = 0.82$, $R^2 = 0.020$, $p = 0.61$), supporting their treatment as a pooled monomer group (Supplementary Materials and Methods).

A late-time shift along PCo1 emerged in the Aitchison ordination that was not apparent with Bray–Curtis. Hemicellulose PCo1 centroids shifted from strongly negative values at early timepoints (−33 at 2 h, −39 at 8 h, and −31 at 24 h) toward the region occupied by monomer communities at later timepoints (−4 at 72 h, +6 at 336 h, and +16 at 672 h). Consistent with this shift, the glucose–hemicellulose PCo1 centroid distance decreased from a maximum of 74 at 168 h to 30 at 336 h. By contrast, hemicellulose Bray–Curtis PCo1 remained relatively stable (−0.03 to −0.07), and treatment separation remained significant at 336 h (PERMANOVA, $F = 8.09$, $p = 0.005$).

#### Interpretation

The concordant PERMANOVA results across Bray–Curtis and Aitchison distances indicate that the overall separation between monomer and hemicellulose treatments is robust to distance metric. However, the late shift along Aitchison PCo1 suggests that lower-abundance transcriptional features under hemicellulose become increasingly similar to those associated with the monomer treatments. This pattern is consistent with progressive polymer hydrolysis releasing free monomers and eliciting a monomer-like transcriptional response that contributes relatively little to the Bray–Curtis ordination. Alternatively, the treatments may be approaching a shared late-successional transcriptional state independent of monomer release. Thus, distinct transcriptional trajectories remain the dominant signal, with evidence for partial late convergence along Aitchison PCo1.

#### Supplementary Note S4. WGCNA supports the transcriptional program partition

##### Rationale

Because k-means imposes a fixed number of clusters on fold-change trajectories, we tested whether weighted gene co-expression network analysis (WGCNA), which groups features by their expression covariance across samples, recovered the same transcriptional program structure.

##### Methods

We applied WGCNA to the same 2,959 KOs with significant treatment × time interactions used for k-means clustering, using their variance-stabilized expression across the 74 retained metatranscriptomes. Whereas k-means groups KOs according to the shapes of their temporal fold-change trajectories, WGCNA groups KOs that vary together across samples.

We first calculated the correlation between the expression profiles of every pair of KOs using Pearson correlation on variance-stabilized expression values. These correlations were converted into a weighted network in which strongly correlated KOs were connected more strongly than weakly correlated KOs. WGCNA controls this weighting using a soft-thresholding power ($\beta$), which strengthens the contrast between strong and weak correlations without imposing a binary cutoff. We repeated the analysis across $\beta = 4–12$ to determine whether the resulting program structure was sensitive to this parameter.

WGCNA then groups KOs based not only on their direct correlation but also on whether they share similar correlations with other KOs. This network similarity is summarized by the topological overlap matrix. KOs with similar network relationships were hierarchically clustered, and branches of the resulting tree were divided into co-expression modules using dynamic tree cutting. Each module therefore represents a set of KOs with coordinated expression patterns across the 74 samples.

We compared these WGCNA modules with the three transcriptional programs identified by k-means. Agreement between the two classifications was quantified using the adjusted Rand index (ARI), which measures how often pairs of KOs are grouped together or separately by both methods while correcting for agreement expected by chance. An ARI of 0 indicates chance-level agreement and an ARI of 1 indicates identical partitions. We also specifically assessed whether KOs assigned to the hemicellulose-associated expression P3 program were recovered together within a single WGCNA module.

Because WGCNA and k-means were applied to the same 2,959 interaction-significant KOs, this analysis tests whether **the** partitioning of those KOs into transcriptional programs is robust to clustering method. It does not independently test the statistical procedure used to select the 2,959 KOs.

#### Results

WGCNA showed consistent agreement with the k-means program assignments across soft-thresholding powers (ARI = 0.46–0.48 across $\beta$ = 4–12). The hemicellulose-associated expression P3 program was particularly robust: a single WGCNA module contained 984–1,014 of the 1,120 P3 KOs (88–90%) across $\beta$ values, supporting P3 as a coherently co-expressed transcriptional program rather than a product of the k-means partition.

P1 and P2 were largely assigned to the same WGCNA module. Both programs are induced under monomer amendment but differ primarily in the timing of their expression peaks (3 d for P1 versus 14 d for P2). Their co-assignment by WGCNA is therefore consistent with the different information captured by the two approaches: WGCNA groups KOs by covariance across samples, whereas trajectory-based k-means more readily separates programs with similar treatment specificity but distinct temporal dynamics. Together, these analyses support the major separation of the hemicellulose-associated P3 program from the monomer-associated transcriptional response, while the subdivision of that response into P1 and P2 depends more strongly on temporal trajectory.

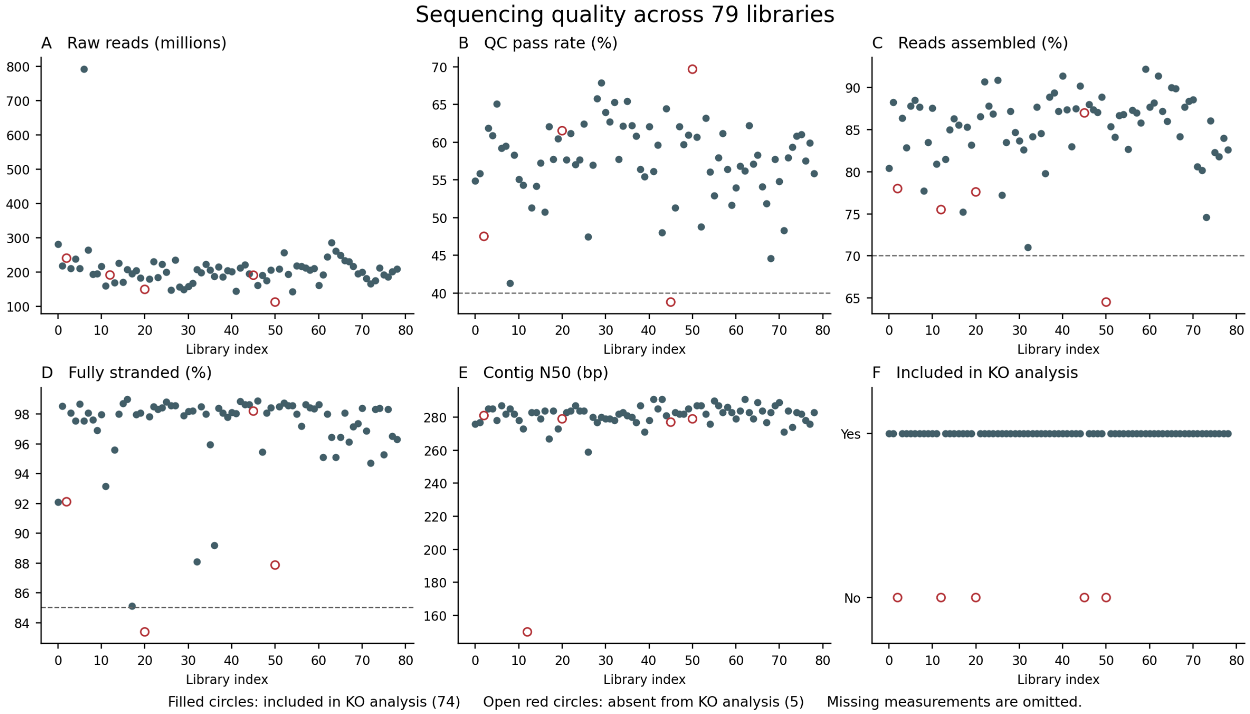


**Figure S1. Metatranscriptomic sequencing and quality-control summary.** Per-library quality metrics for sequenced metatranscriptome libraries: (A) raw read count, (B) quality-control pass rate, (C) assembly rate, (D) library strandedness, (E) contig N50, and (F) inclusion in the KO analysis. Dashed lines indicate the a priori thresholds of 40% QC pass rate, 70% assembly rate, and 85% strandedness.

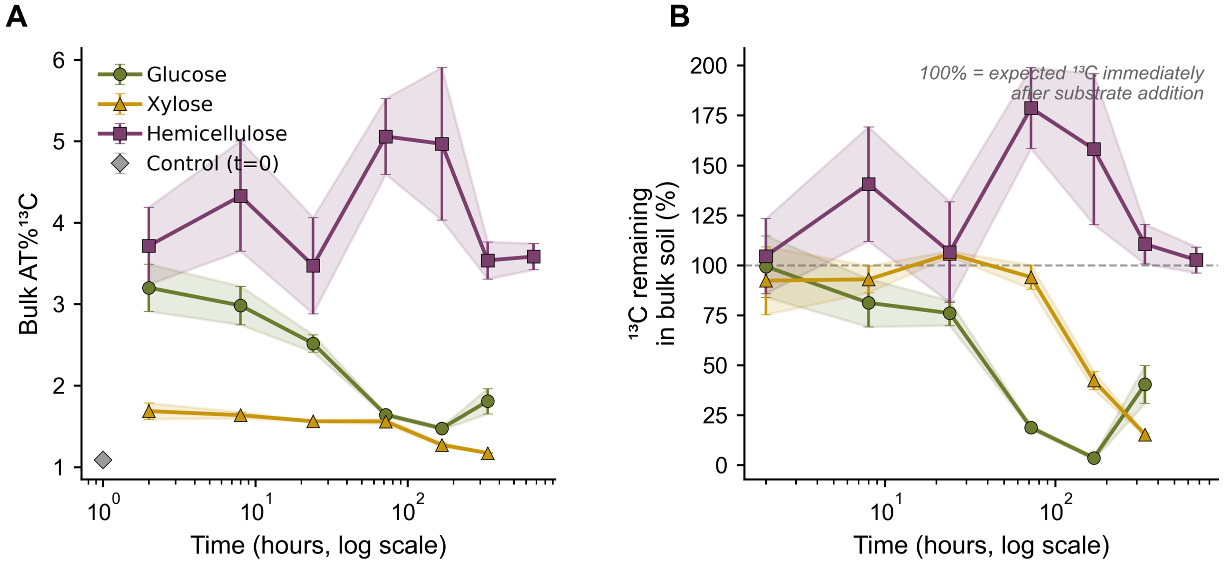


**Figure S2. Bulk soil $^{13}C$ enrichment measured by EA-IRMS.** (A) Bulk soil atom percent $^{13}C$ (at% $^{13}C$) over time for glucose (olive), xylose (amber), and hemicellulose (plum), with the unamended control shown as a gray dashed line. (B) Bulk soil $^{13}C$ recovery as a fraction of the $^{13}C$ added in each treatment. Points show means of four biological replicates; error bars indicate ±1 s.d. Source data are given in Table S13.

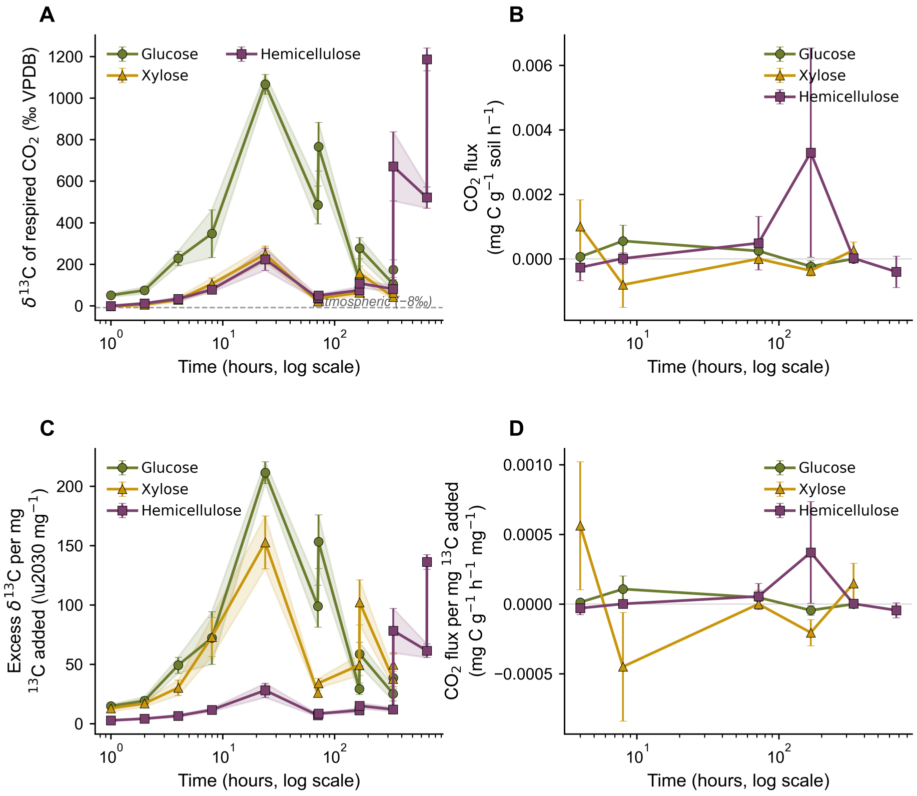


**Figure S3. $CO_2$ respiration dynamics.** (A) $\delta^{13}C$ of respired $CO_2$ (‰ VPDB) over time for all treatments; the dashed line indicates atmospheric $\delta^{13}C$ (−8‰). (B) Total $CO_2$ production rate (mg C $g^{-1}$ dry soil $h^{-1}$). (C) Excess $\delta^{13}C$-$CO_2$ normalized to the mass of $^{13}C$ added. (D) $CO_2$ production rate normalized to the mass of $^{13}C$ added. Early timepoints (1–24 h) were calculated from repeated non-destructive measurements of the same sealed jars; late timepoints were calculated from paired 1-h headspace accumulations and are shown with distinct markers. Points show means of four biological replicates; error bars indicate ±1 s.d. Calculations are described in Supplementary Note S1.

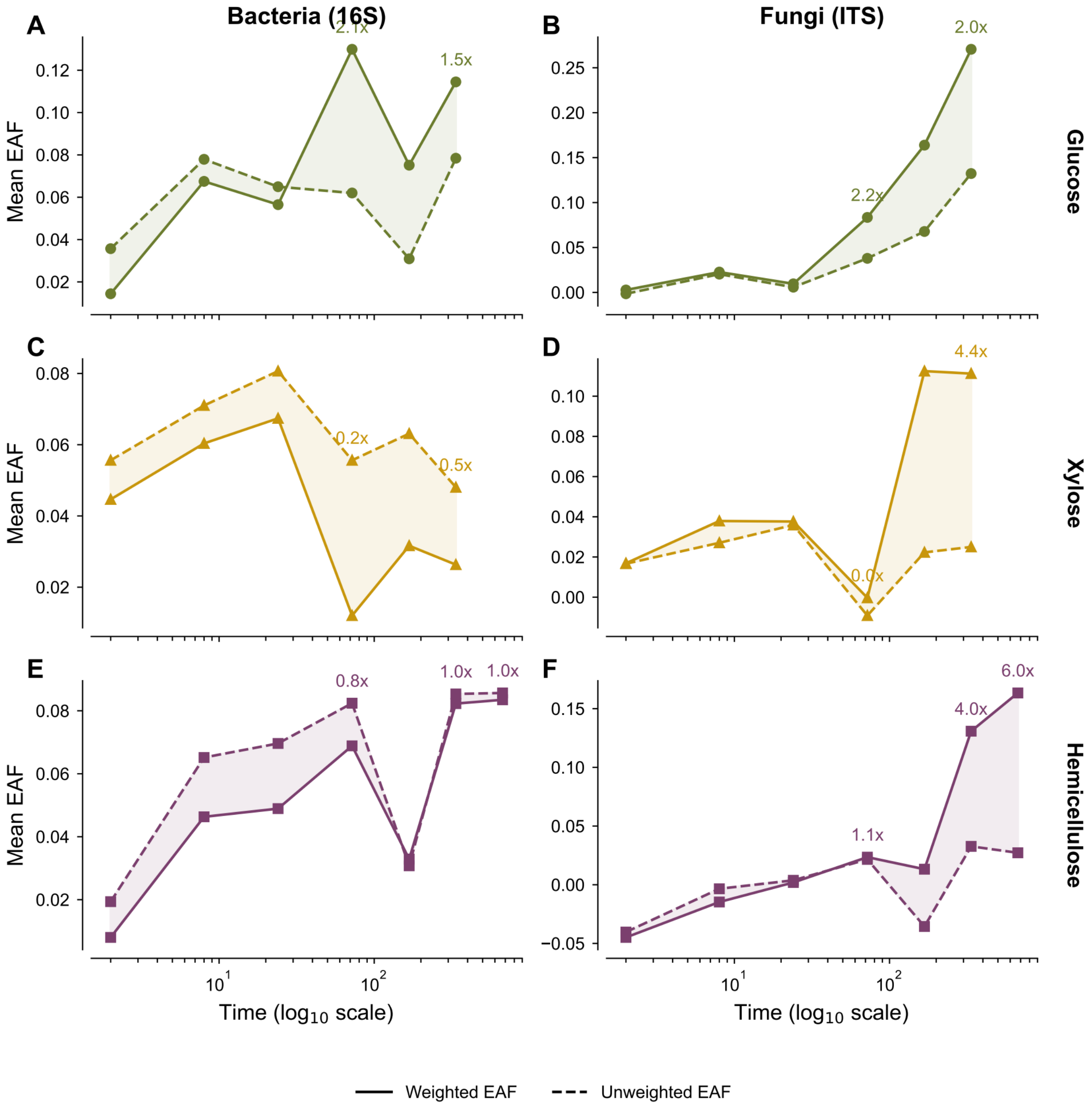


**Figure S4. Weighted versus unweighted mean excess atom fraction (EAF).** Comparison of abundance-weighted and unweighted community mean EAF for 16S (bacteria/archaea) and ITS (fungi) across glucose (A,D), xylose (B,E), and hemicellulose (C,F) treatments over time. Weighted/unweighted (W/U) ratios are annotated at each timepoint. A W/U ratio >1 indicates that more-abundant ASVs are more enriched than less-abundant ASVs. Glucose W/U ratio reaches 2.1× at 72 h; hemicellulose W/U ratio remains near 1.0.

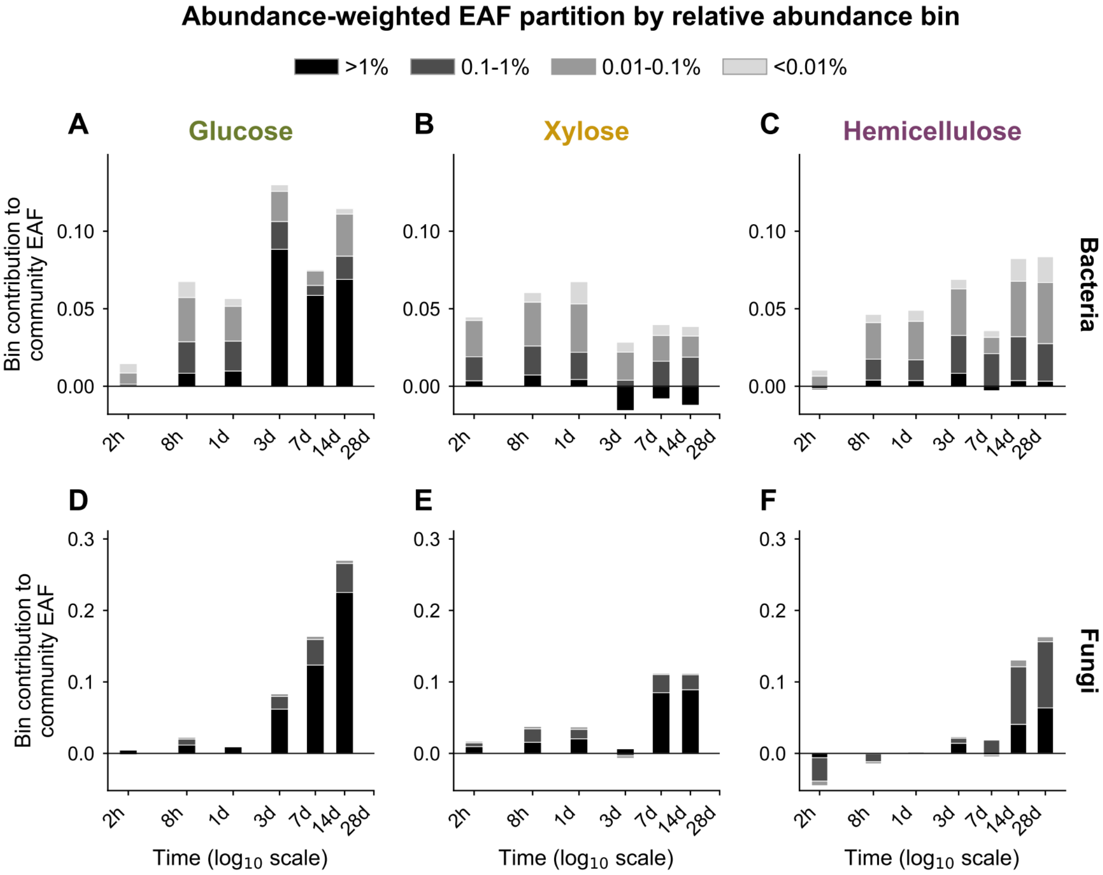


**Figure S5. Abundance-bin contributions to read-abundance-weighted excess atom fraction (EAF) by treatment.** (A–C) Bacterial 16S ASVs partitioned into four abundance bins (>1%, 0.1–1%, 0.01–0.1%, <0.01% relative abundance) showing bin-level EAF contribution over time for glucose (A), xylose (B), and hemicellulose (C). (D–F) Same analysis for fungal ITS ASVs.

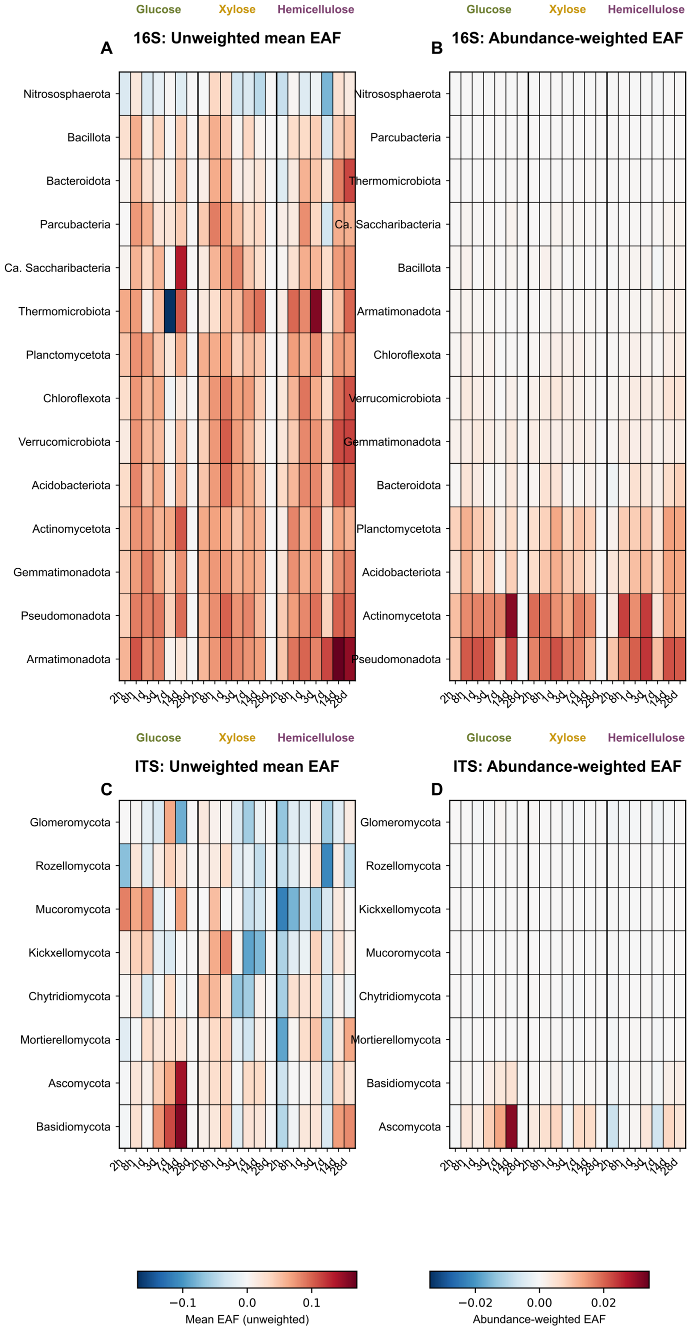


**Figure S6. Phylum-level EAF heatmaps (color).** Unweighted (A,C) and abundance-weighted (B,D) excess atom fraction heatmaps for bacterial/archaeal (16S; top row) and fungal (ITS; bottom row) phyla. Color scale: RdBu_r diverging, centered at zero. Negative EAF values, reflecting measurement noise, are shown

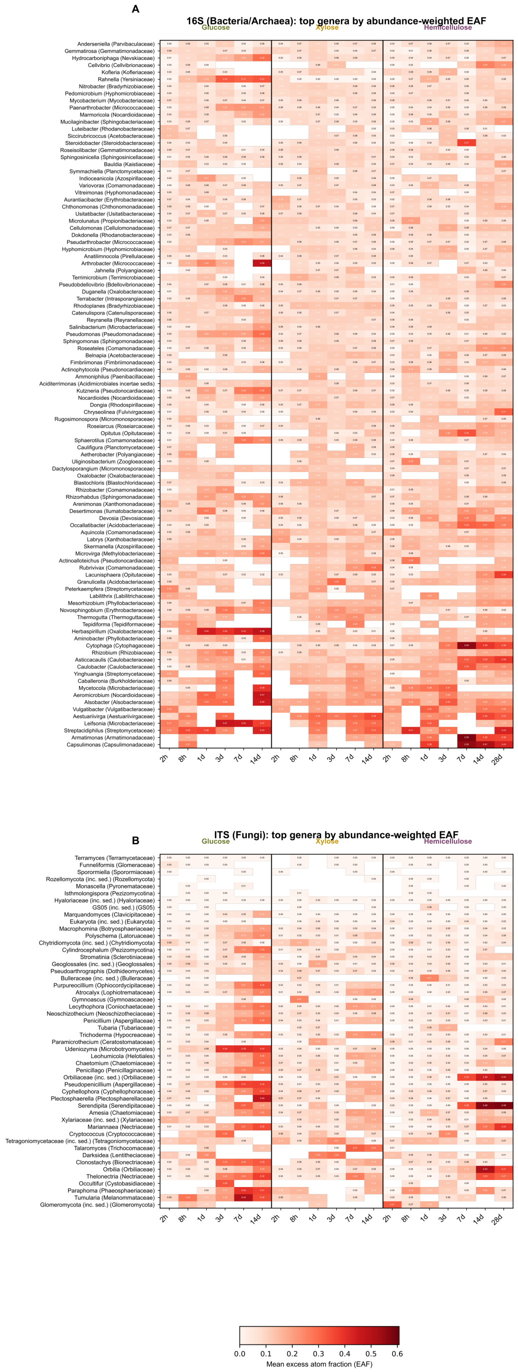


**Figure S7. Genus-level excess atom fraction (EAF) heatmaps.** Heatmaps show the (A) 100 bacterial and (B) 50 fungal genera with the highest EAF values. Each cell represents the unweighted mean EAF of ASVs assigned to a genus at a given treatment and timepoint, without weighting by community relative abundance. Genera were ranked by their ASV-count-weighted mean EAF across treatments and timepoints ($\Sigma$[mean EAF × number of ASVs]/$\Sigma$[number of ASVs]) and required at least 10 (16S) or 5 (ITS) total ASV observations for inclusion. Negative EAF estimates were set to zero for visualization. Colors range from white (no detectable $^{13}C$ incorporation) to red (highest EAF).

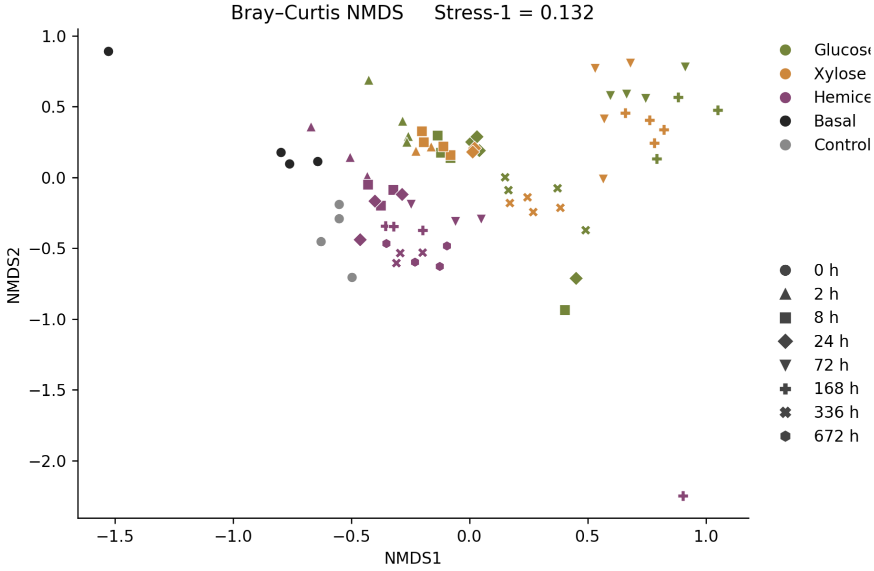


**Figure S8. Non-metric multidimensional scaling ordination.** NMDS ordination of KO-level transcript relative abundances using the Bray–Curtis distance matrix, shown as a robustness check for the PCoA in main-text Figure 2. Samples are colored by treatment and shaped by timepoint; normalized stress-1 = 0.132. The NMDS solution is qualitatively concordant with the Bray–Curtis PCoA, with substrate treatment as the dominant source of community-level transcriptional separation. Coordinates are given in Table S3.

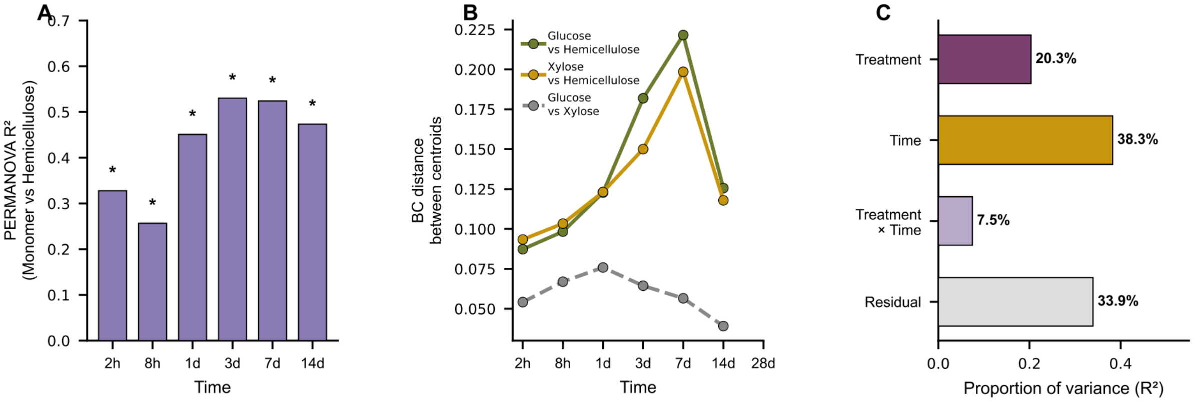


**Figure S9. Treatment effects on community-level transcriptional composition across time.** **(A)** Proportion of variation in community transcriptional composition explained by substrate treatment ($R^2$) at each timepoint, determined by PERMANOVA on Bray–Curtis dissimilarities. Asterisks indicate significant treatment effects after Benjamini–Hochberg correction (adjusted $P \leq 0.025$ at all timepoints). **(B)** Pairwise Bray–Curtis distances between treatment centroids over time. Glucose and xylose communities remained comparatively similar, whereas both monomer treatments diverged progressively from hemicellulose through day 7 before converging at day 14. **(C)** Approximate partitioning of community transcriptional variation across the full time series. Separate one-factor PERMANOVAs (9,999 permutations each) were performed using treatment (monomer versus hemicellulose), timepoint, or their combined categories as grouping variables. The interaction contribution was estimated by subtracting the individual treatment and timepoint $R^2$ values from the combined-group $R^2$. This approach attributed 38.3% of variation to time, 20.3% to treatment, and 7.5% to their interaction, leaving 33.9% unexplained. Because these estimates were derived from separate one-factor models rather than a factorial PERMANOVA, the partitioning is approximate and no independent permutation P value was calculated for the interaction. Source data are provided in Supplementary Data SD8 and SD10.

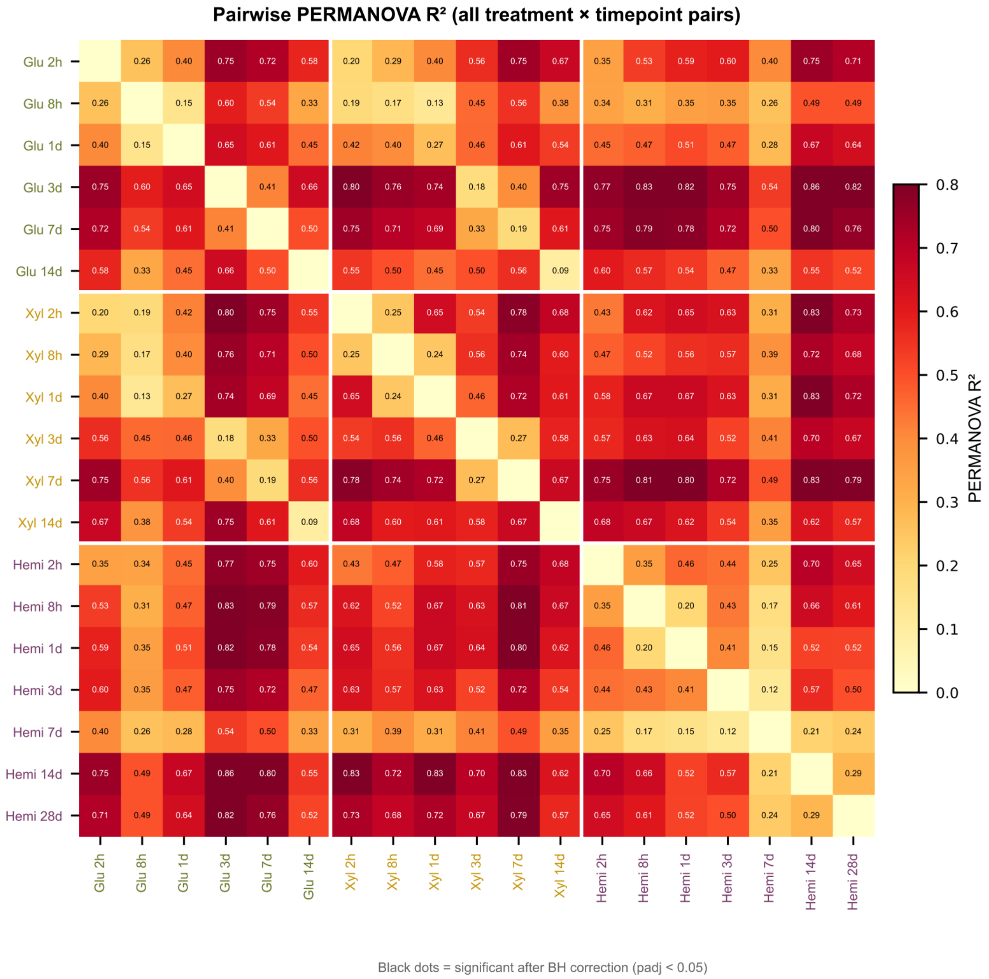



**Figure S10. Pairwise PERMANOVA across treatment–timepoint groups.** Heatmap of 171 pairwise PERMANOVA comparisons among treatment × timepoint groups, showing pseudo-F statistics and Benjamini–Hochberg-adjusted p-values. Comparisons involving monomer and hemicellulose groups show persistent treatment separation, whereas glucose and xylose remain similar, supporting their pooling for downstream trajectory analyses. Source data are given in Supplementary Data SD9.

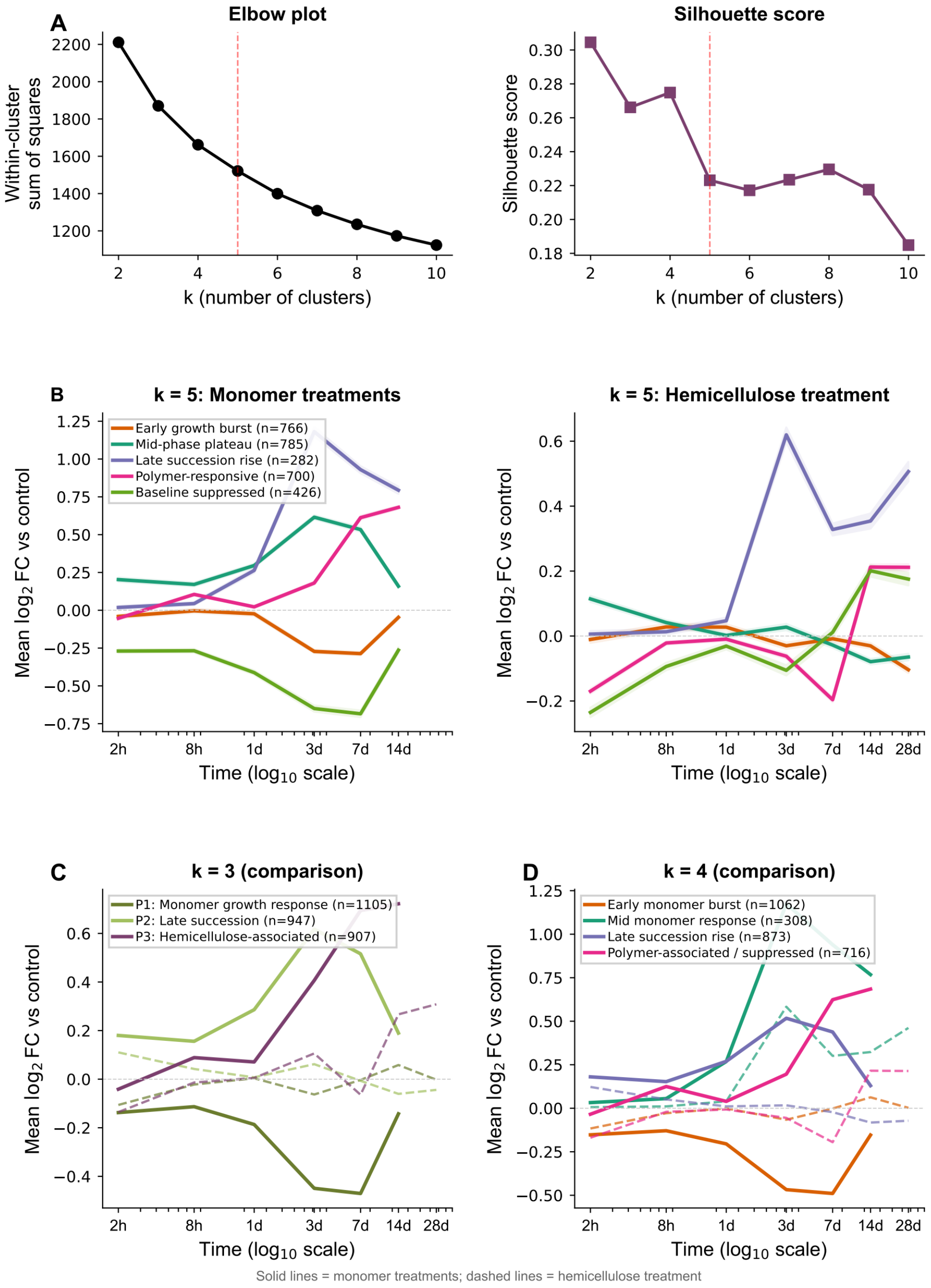


**Figure S11. K-means cluster-number selection and program trajectories.** (A) Within-cluster sum of squares and (B) mean silhouette score across values of k. (C) Mean k = 3 program trajectories, shown as $\log_2$ fold-change relative to the unamended control over time for monomer and hemicellulose treatments: P1, monomer growth response (n = 937 KOs); P2, late succession and recycling (n = 902); and P3, hemicellulose-associated expression (n = 1,120). (D) k = 4 and (E) k = 5 trajectories show progressively finer partitioning of the major temporal responses. At k = 3 the programs explained 36.2% of the variance in uncentered $\log_2$ fold changes (Calinski–Harabasz pseudo-F = 836.9). Selection metrics are given in Supplementary Data SD5; program assignments are given in Table S8.

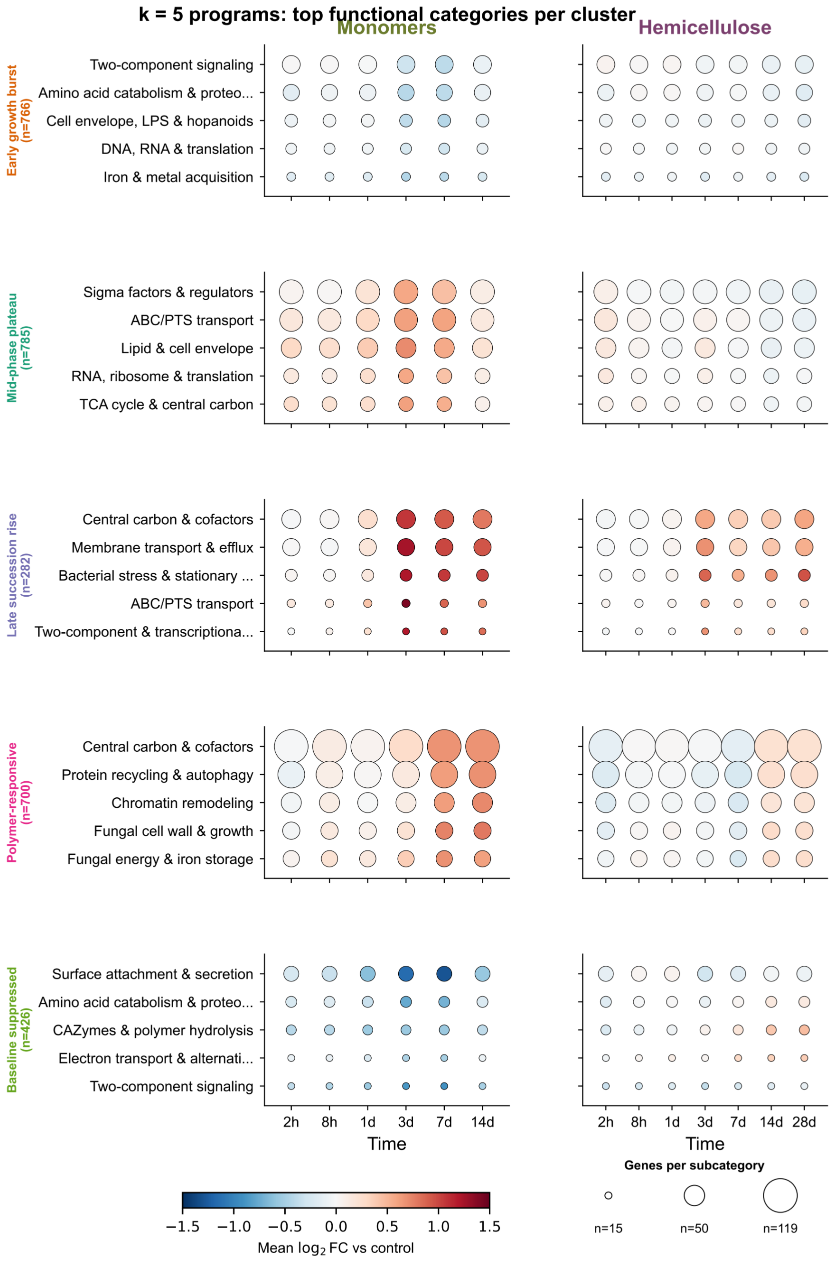


**Figure S12. Functional profiles of the k = 5 transcriptional partition.** Top functional subcategories for each k = 5 cluster, shown as bubble heatmaps for monomer (left) and hemicellulose (right) treatments. Bubble color indicates mean $\log_2$ fold-change relative to the unamended control; bubble size indicates mean raw counts per gene (square-root scaled). The k = 5 solution subdivides the P1 monomer growth response into early-immediate and sustained-growth programs. Assignments are given in Table S16.

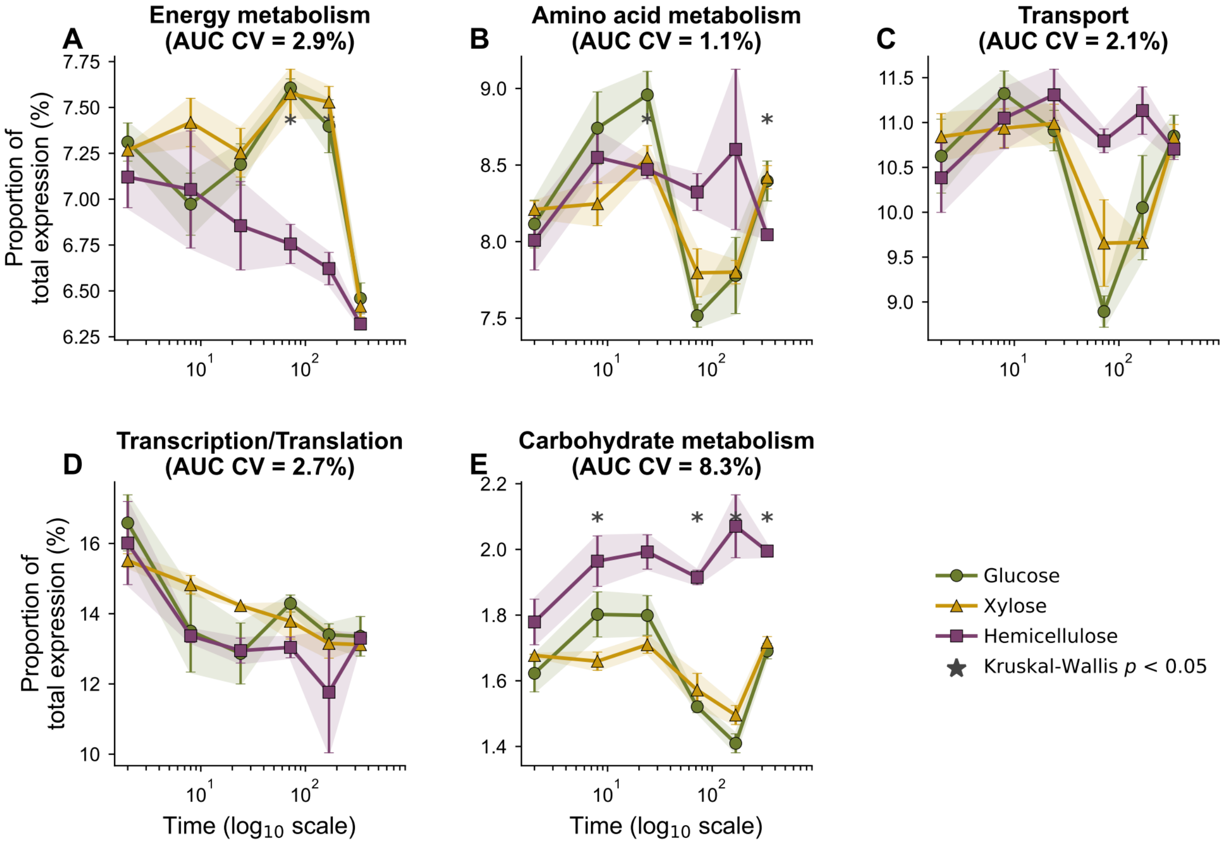



**Figure S13. Functional-category transcript allocation over time.** Proportion of total transcript abundance assigned to (A) energy metabolism, (B) amino acid metabolism, (C) transport, (D) transcription and translation, and (E) carbohydrate metabolism across treatments and timepoints. Energy metabolism was enriched under monomer amendment (1.50-fold; hypergeometric test, Benjamini–Hochberg-adjusted $p < 0.001$), whereas carbohydrate metabolism was enriched under hemicellulose amendment (1.95-fold; adjusted $p < 0.001$). Functional categories are not mutually exclusive; definitions are given in Table S9.

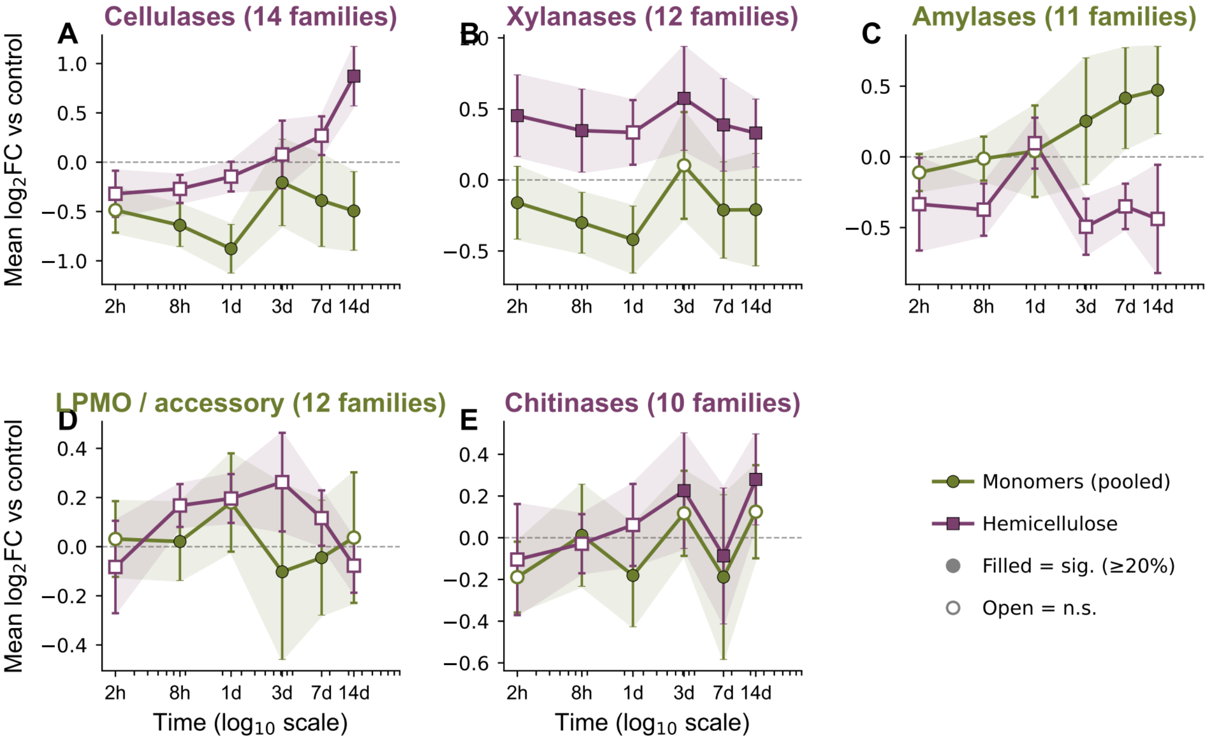


**Figure S14. CAZyme family transcriptional dynamics.** Mean $\log_2$ fold-change relative to the unamended control for pooled monomer (olive) and hemicellulose (plum) treatments across (A) cellulases, (B) xylanases, (C) debranching enzymes, (D) carbohydrate esterases, and (E) auxiliary activities. Hemicellulose-associated induction of glycoside hydrolase and carbohydrate esterase families emerges by 72–168 h. Glucose and xylose are pooled because time-controlled pairwise differential-abundance analysis detected no significantly different KOs between the two monomer treatments (Table S12). Shaded bands indicate ±1 s.d. across families within each group. Abbreviations: CAZyme, carbohydrate-active enzyme; GH, glycoside hydrolase; CE, carbohydrate esterase; AA, auxiliary activity.

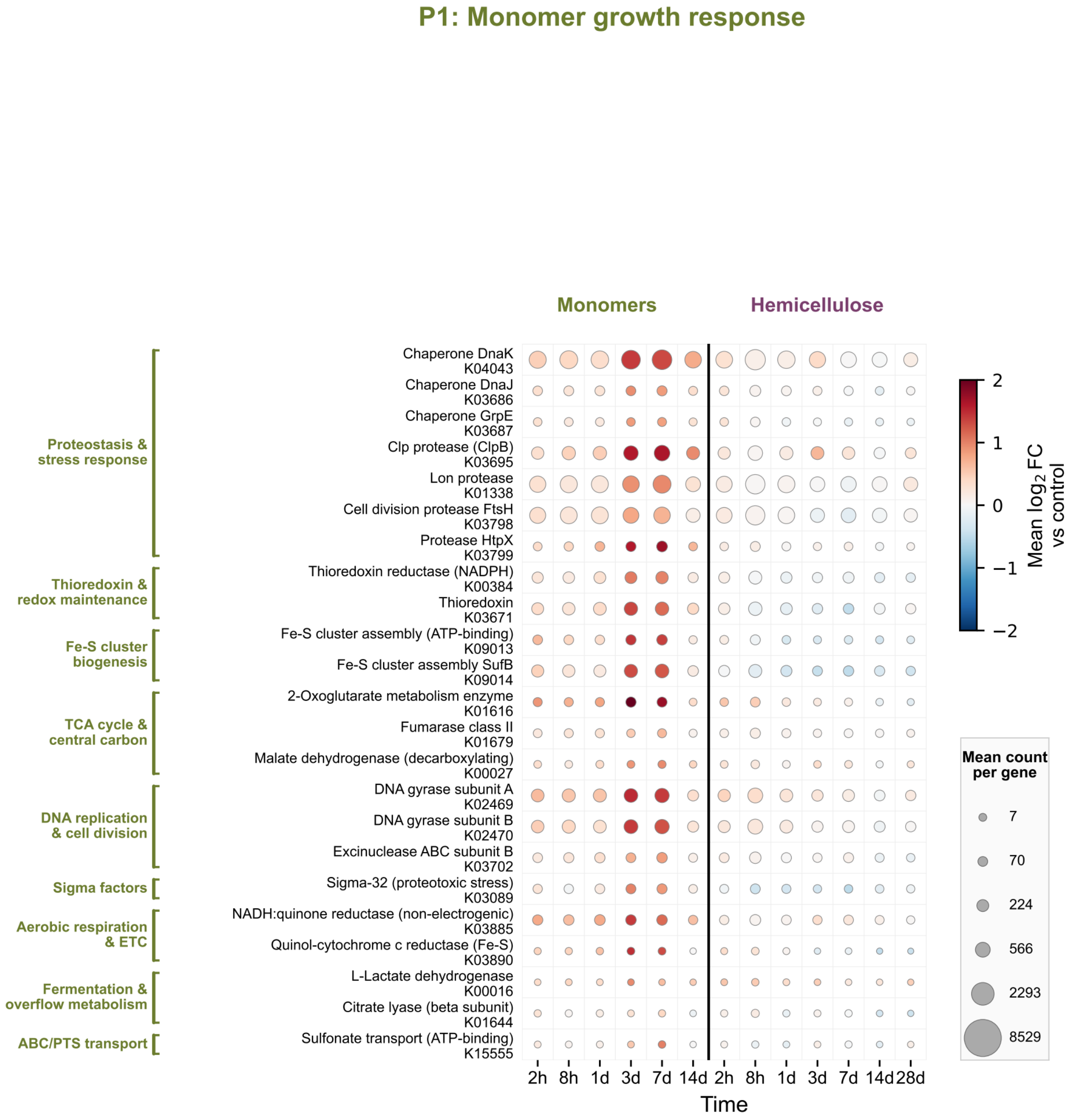



**Figure S15. P1 query-gene bubble heatmap: monomer growth response.** KO-level differential transcript abundance and mean raw counts for genes representative of P1. Bubble color indicates $\log_2$ fold-change relative to the unamended control; bubble size indicates mean raw counts (square-root scaled). Columns are treatment × timepoint combinations. Featured subcategories are TCA cycle and glycolysis (n = 31 KOs), energy conservation and respiration (n = 64), chaperone and stress response (n = 24), fermentation and overflow metabolism (n = 75), and transport and PTS (n = 84). Abbreviations: LFC, $\log_2$ fold-change; PTS, phosphotransferase system; KO, KEGG Orthology; TCA, tricarboxylic acid cycle. Subcategory definitions are given in Table S9.

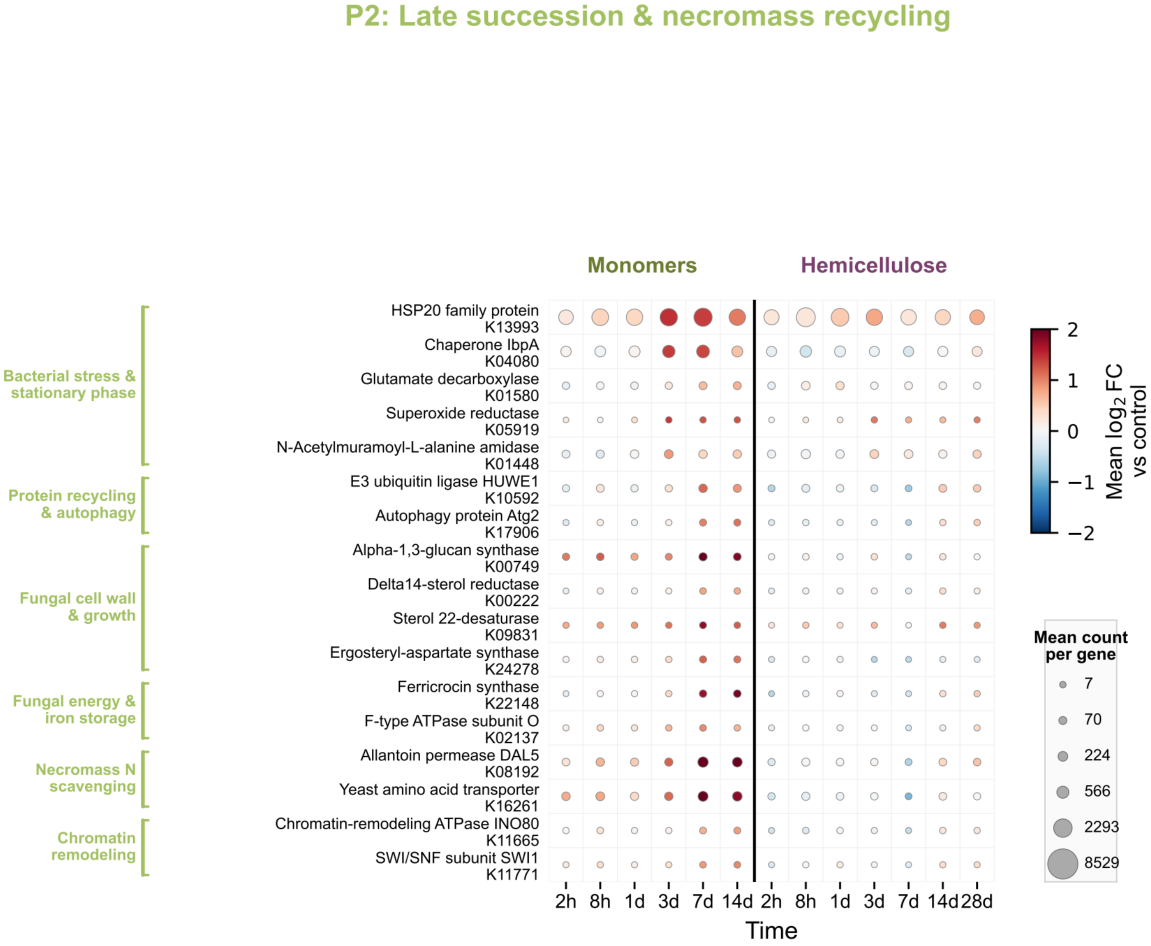


**Figure S16. P2 query-gene bubble heatmap: late succession and recycling.** KO-level differential transcript abundance and mean raw counts for genes representative of P2; plotting conventions are as in Figure S15. Featured subcategories are carbon, nitrogen, and cofactor metabolism (n = 183 KOs), eukaryotic cell cycle and chromatin (n = 55), vesicle trafficking and autophagy (n = 48), and fungal cell wall and secondary metabolism (n = 13). P2 contains 117 KOs classified as fungal or eukaryotic (Supplementary Data SD6), consistent with increased fungal contributions at 7–14 d under monomer amendment.

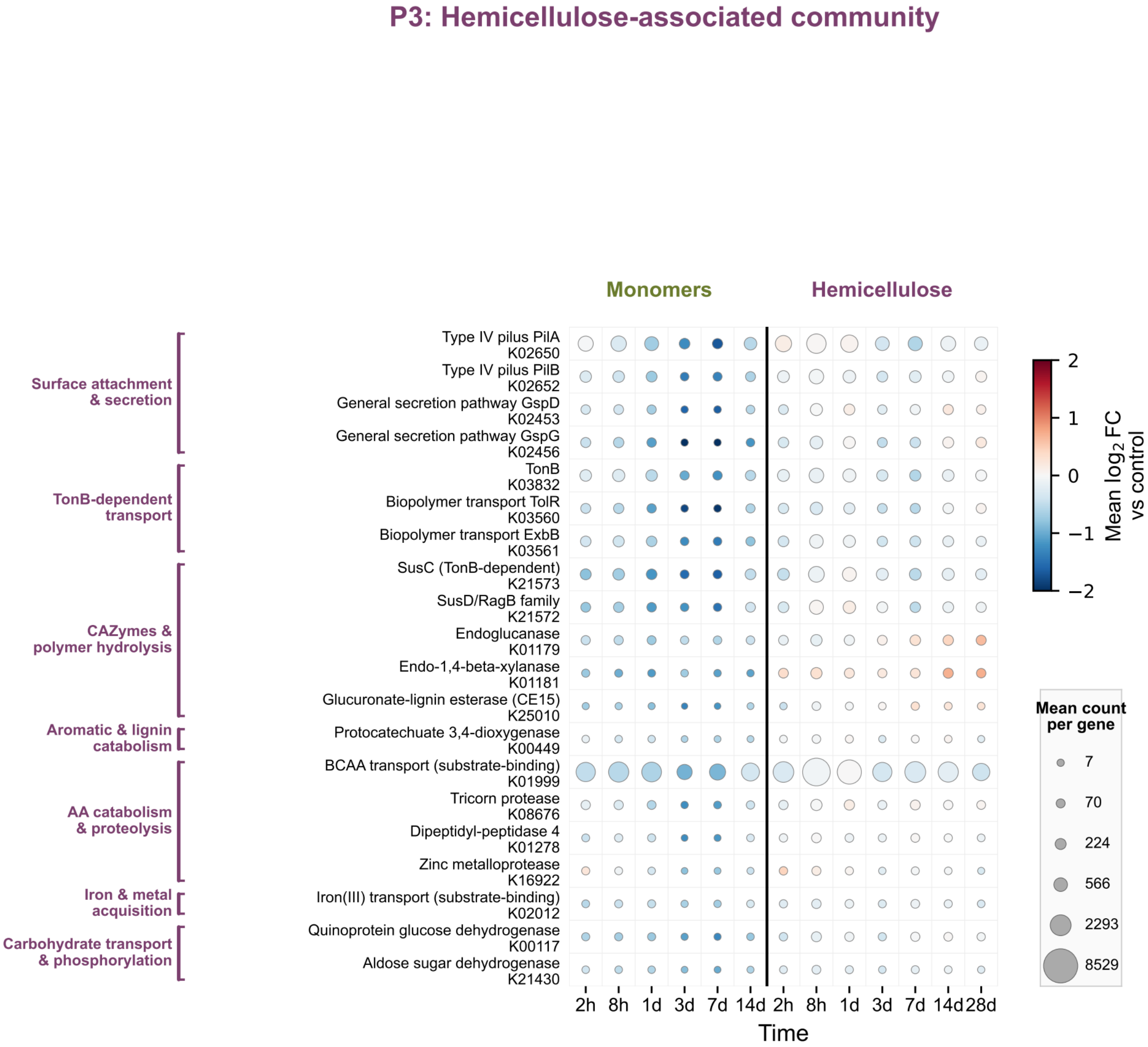



**Figure S17. P3 query-gene bubble heatmap: hemicellulose-associated expression.** KO-level differential transcript abundance and mean raw counts for genes representative of P3; plotting conventions are as in Figure S15. Featured subcategories are surface attachment and secretion (n = 59 KOs), amino acid catabolism and proteolysis (n = 59), amino acid biosynthesis and nitrogen assimilation (n = 26), and CAZymes and polymer hydrolysis (n = 22). P3 transcripts are reduced in relative abundance under monomer amendment (mean LFC = −0.46 at 7 d) and remain near baseline under hemicellulose amendment.

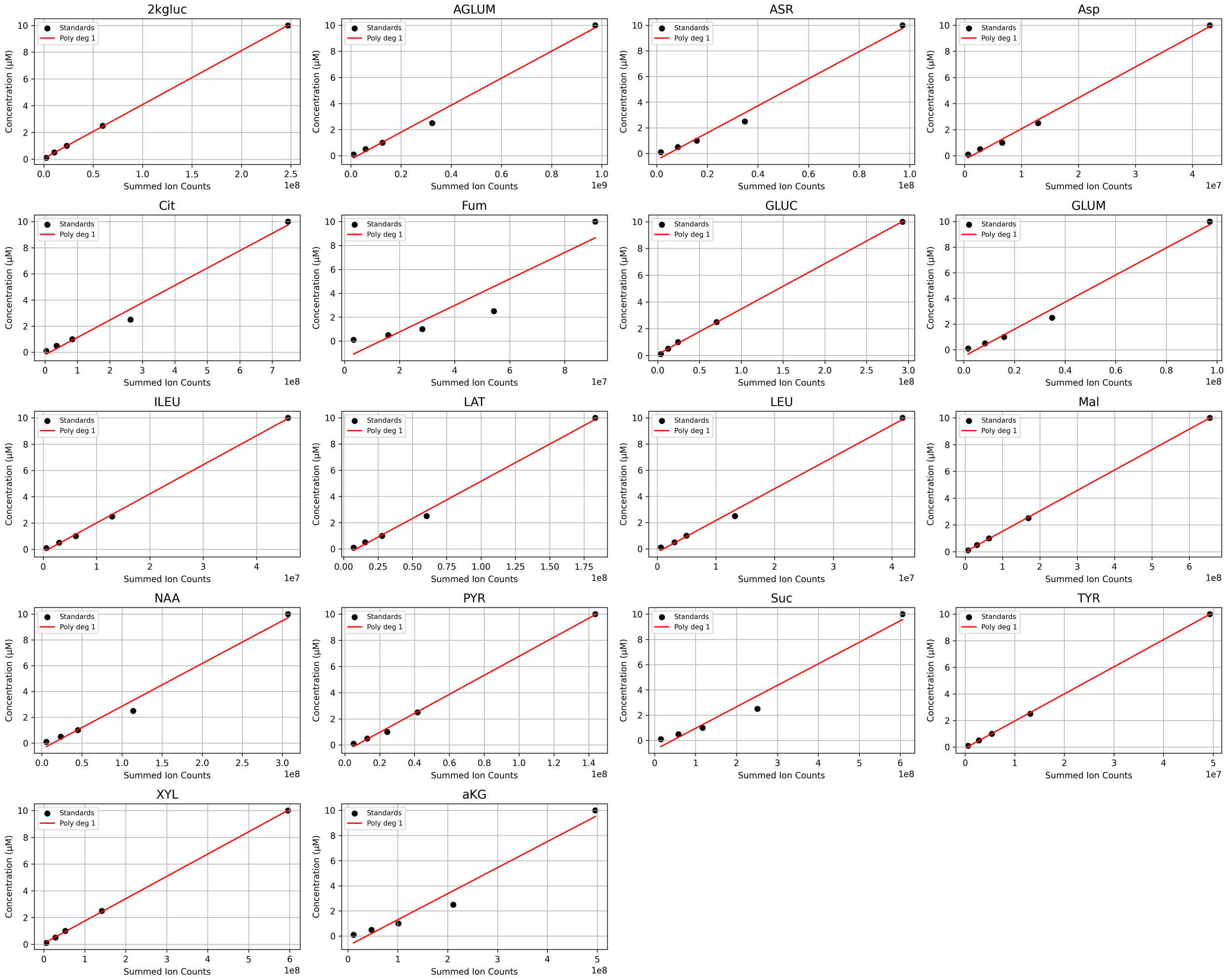


**Figure S18. Metabolite calibration curves.** Calibration curves used to convert liquid chromatography–mass spectrometry (LC–MS) peak areas to metabolite concentrations (µM). Each panel shows the standard curve, fitted model, coefficient of determination ($R^2$), and validated concentration range for one metabolite. Abbreviations: Pyr, pyruvate; Lac, lactate; Cit, citrate; aKG, α-ketoglutarate; Suc, succinate; Fum, fumarate; Mal, malate; Asp, aspartate; Glu, glutamate; NAA, N-acetyl-alanine. Curves were used to calculate the pore-water concentrations shown in Figure S19; values outside the validated range are extrapolated and shown with open symbols.

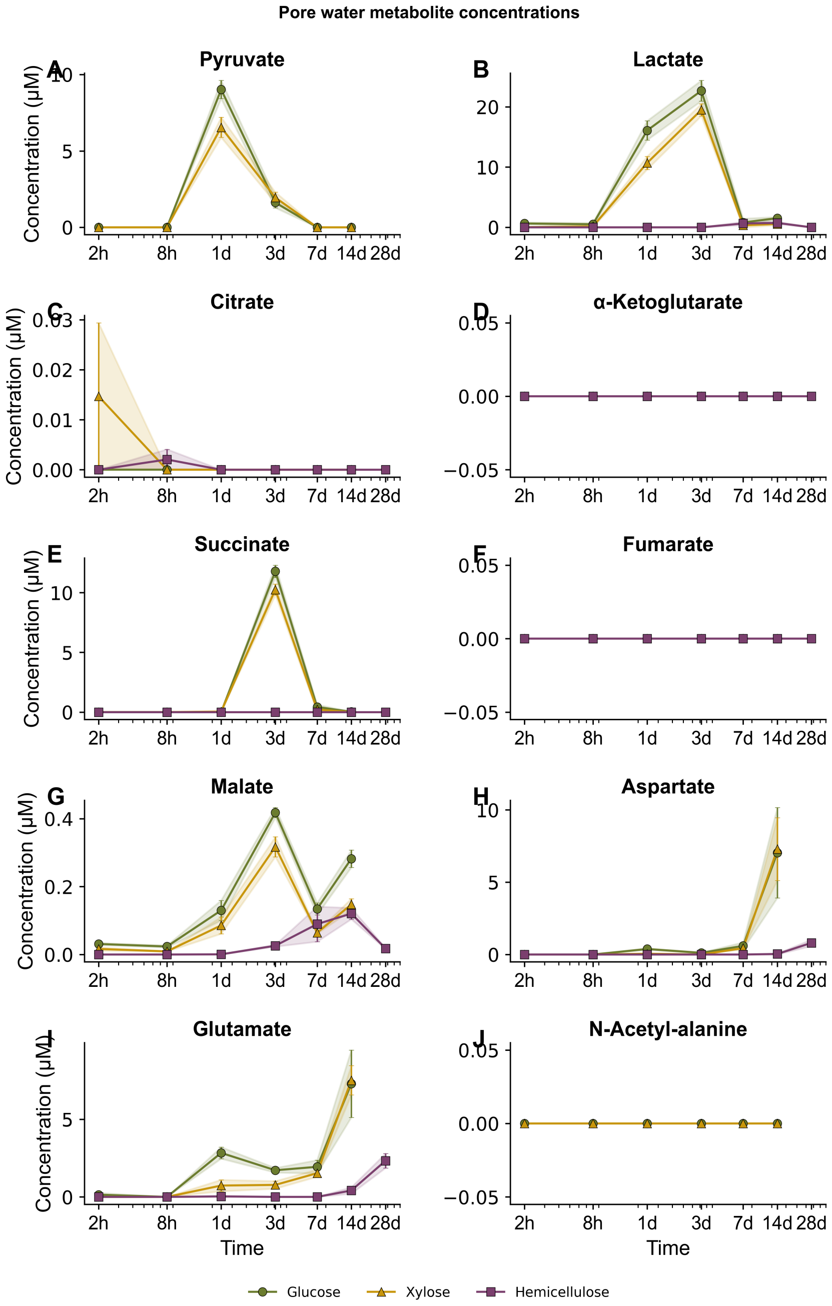



**Figure S19. Pore-water metabolite concentrations.** Water-extractable concentrations (µM) of 10 metabolites over time for glucose (olive), xylose (amber), and hemicellulose (plum): (A) pyruvate, (B) lactate, (C) citrate, (D) α-ketoglutarate, (E) succinate, (F) fumarate, (G) malate, (H) aspartate, (I) glutamate, and (J) N-acetyl-alanine. Measurements represent water-extractable extracellular metabolite pools rather than intracellular concentrations; absolute extraction efficiency from the soil matrix was not determined. Points show means of four biological replicates; error bars indicate ±1 s.d.

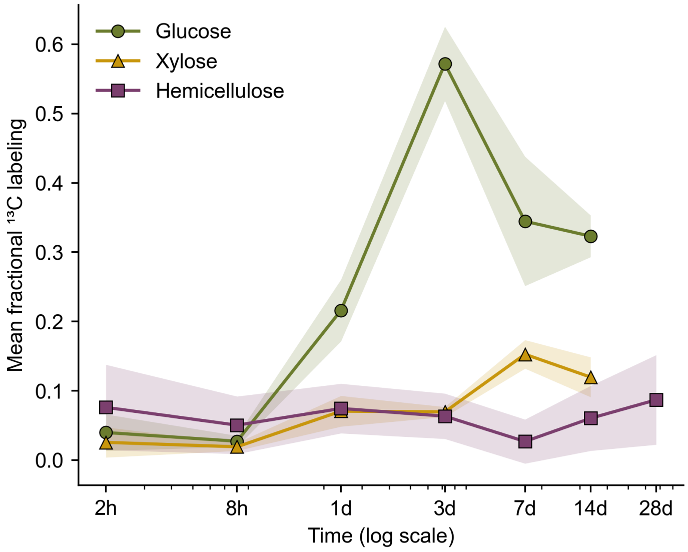


**Figure S20. Aggregate TCA-cycle $^{13}C$ fractional labeling.** Mean fractional $^{13}C$ labeling, $\Sigma(i \times f_i)/nC$, averaged across citrate, α-ketoglutarate, succinate, fumarate, and malate for each treatment over time. This metric weights each isotopologue by its $^{13}C$ content and reports mean $^{13}C$ enrichment per carbon position. Points show the mean of four biological samples at each harvest. Shading indicates ±1 s.d. across the within-sample averages. Glucose-derived $^{13}C$ accumulated in the aggregate TCA-cycle pool 9.57-fold faster than xylose-derived $^{13}C$ during the initial labeling interval (95% bootstrap CI, 7.25–15.83; Supplementary Note S2).

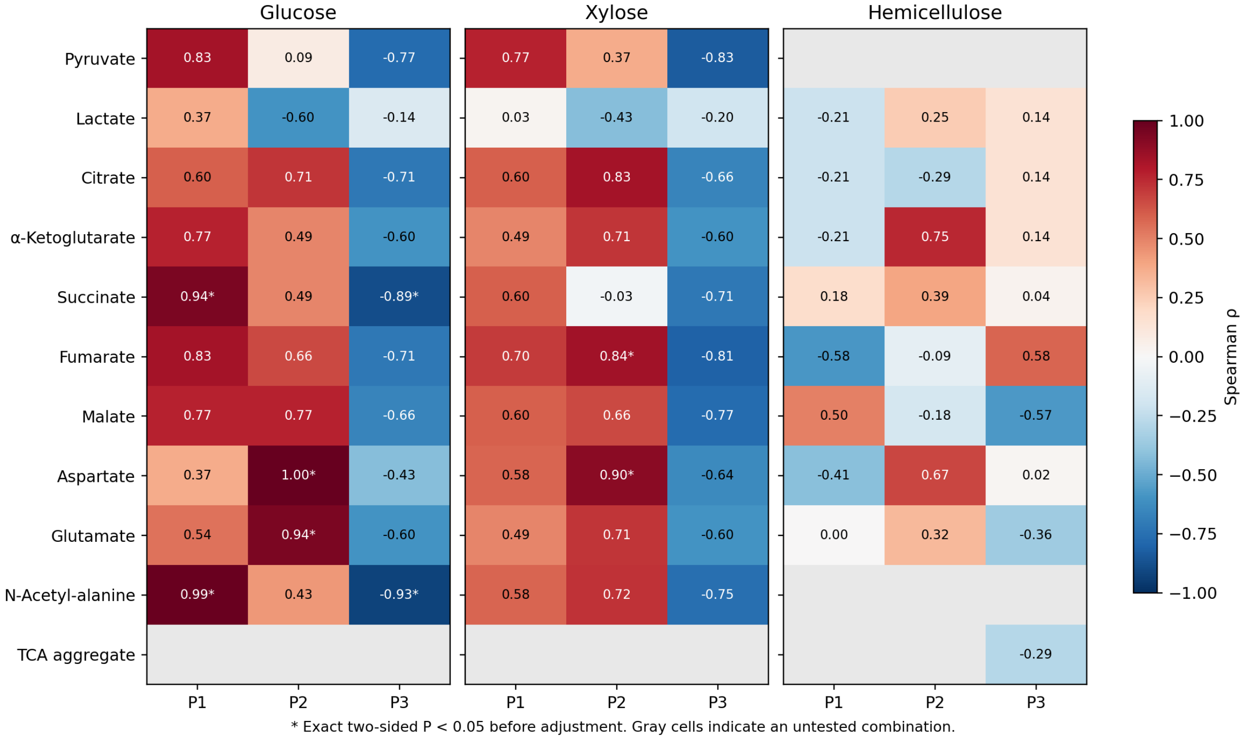


**Figure S21. Program–metabolite correlation heatmap.** Spearman rank correlations ($\rho$) between the three $k = 3$ transcriptional program trajectories and metabolite $^{13}C$ labeling, calculated from treatment-specific timepoint means ($n = 6$ matched timepoints for monomer treatments; $n = 7$ for hemicellulose). P1 was most strongly correlated with N-acetyl-alanine labeling under glucose amendment (Spearman $\rho = 0.99$, exact $P = 0.006$; exact permutation test with tied ranks; $n = 6$ timepoint means) and was also correlated with succinate ($\rho = 0.94$, $P = 0.017$). P2 showed a perfect rank correlation with aspartate ($\rho = 1.00$, $P = 0.003$, the smallest P attainable with $n = 6$); this coefficient indicates monotonic co-ordering across timepoints rather than a precisely estimated effect size. Asterisks indicate exact two-sided $P < 0.05$ before adjustment. Gray cells indicate untested combinations. No comparison remains significant after Benjamini–Hochberg adjustment across the 85 tests in SD7 (Supplementary Materials and Methods). For the strongest positive glucose pairings, the selection-adjusted permutation P values were 0.028 for P1 with N-acetyl-alanine and 0.025 for P2 with aspartate. The P3 metabolite trajectory in Fig. 5C is the mean fractional labeling of the five TCA-cycle intermediates under hemicellulose amendment. P3 showed no significant metabolite correlation under hemicellulose amendment, consistent with delayed pore-water $^{13}C$ labeling under polymer amendment. Full coefficients are given in Supplementary Data SD7. These correlations complement the normalized multi-omic signal overlays shown in main-text Figure 5.

#### ***Supplementary Tables***

The workbook Zeichner_et_al_supplementary_tables.xlsx contains the supplementary tables and data sheets SD1–SD10. Table S4 is supplied separately as a compressed tab-separated file.

**Table S1.** Per-sample metatranscriptome quality-control metrics. Quality metrics for all 79 sequenced metatranscriptome libraries, including IMG taxon ID, sample name, treatment, timepoint (hours), replicate number, raw read count, reads passed QC, QC pass rate (%), average read length (bp), contig count, contig N50 (bp), total bases assembled, percent reads assembled, percent fully stranded, RNA concentration and volume, A260/280 ratio, plate and well identifiers, and sample isolation method. Of the 79 sequenced libraries, 74 were represented in the KO analysis. Three libraries were excluded on quality grounds (sample20, QC pass rate 38.8%; sample25, assembly rate 64.5%; sample71, strandedness 83.4%). Sample51 lacked an annotation identifier in the analysis input, and sample63 was absent from that input. The retained_in_analysis column indicates membership in the 74-sample ordination (SD1). Empty cells indicate unavailable metrics.

**Table S2.** Substrate amendment details. Treatment-level summary of substrate additions to soil microcosms, including soil mass per microcosm (g), total carbon added (mg), carbon per gram dry soil (mg $g^{-1}$), $^{13}C$-labeled fraction of the amendment, total $^{13}C$-labeled carbon added (mg), and amendment carbon as a percentage of the native soil carbon pool (approximately 286 mg C per microcosm, calculated as 1.66% C × 17.2 g dry soil). Three amended treatments are listed: glucose plus xylose with $^{13}C$-labeled glucose (74.3% of amendment carbon labeled), glucose plus xylose with $^{13}C$-labeled xylose (25.7% labeled), and $^{13}C$-labeled hemicellulose (100% labeled).

**Table S3.** NMDS coordinates. Non-metric multidimensional scaling (NMDS) coordinates for all retained metatranscriptome samples, computed on a Bray–Curtis distance matrix of KO-level transcript relative abundances. Columns: sample name, treatment, timepoint (hours), NMDS1, and NMDS2. The NMDS ordination serves as a robustness check for the principal coordinates analysis (PCoA) presented in main-text Figure 2.

**Table S4.** DESeq2 full results. Complete DESeq2 differential transcript abundance results for all detected KO terms across all treatment × timepoint comparisons versus the unamended control at time zero. Columns include KO identifier, base mean expression, $\log_2$ fold-change (shrunken), standard error, Wald statistic, raw p-value, and Benjamini–Hochberg adjusted p-value. Provided as a compressed tab-separated file (.tsv.gz) due to file size.

**Table S5.** Pathway and CAZy aggregated DESeq2 results. Summary-level differential expression statistics aggregated by KEGG metabolic pathway and CAZyme broad functional group. For each pathway or CAZy group at each treatment × timepoint combination, columns report: group name, annotation type (KO or Pfam), number of genes defined and detected, treatment, timepoint (hours), mean and median $\log_2$FC, standard deviation, number and fraction of individually significant genes, and whether the group-level test was significant.

**Table S6.** CAZy broad group DESeq2 results. DESeq2 differential expression results aggregated by CAZyme broad functional group (cellulases, xylanases, debranching enzymes, carbohydrate esterases, auxiliary activities, and LPMO/accessory enzymes). Columns include broad group name, annotation type, number of families defined and detected, treatment, timepoint, mean and median $\log_2$FC, and group-level significance.

**Table S7.** CAZy family-level DESeq2 results. Per-family DESeq2 results for all detected CAZyme families across treatments and timepoints. Columns: CAZy family identifier, CAZy class (GH, CE, AA, PL, CBM), broad functional group assignment, annotation type, treatment, timepoint, baseMean, $\log_2$FC, lfcSE, p-value, adjusted p-value, and significance flag. Provided as a compressed tab-separated file (.tsv.gz) due to file size.

**Table S8.** k = 3 program assignments. Assignment of 2,959 interaction-significant KOs to three transcriptional programs by k-means clustering (k = 3, random seed 42, 20 initializations). Columns: KO identifier, KO description, baseMean expression, cluster number, program mnemonic (P_EARLY_MONO = P1, P_LATE_MONO = P2, P_HEMI = P3), and centered mean $\log_2$ fold-change values at each treatment × timepoint combination (monomer: 2, 8, 24, 72, 168, and 336 h; hemicellulose: 2, 8, 24, 72, 168, 336, and 672 h). The corresponding k = 5 assignments for the same KO set are given in Table S16.

**Table S9.** Program subcategory keyword assignments. Extended version of Table S8 with two additional columns: "subcategory" and "subcategory_flat," assigning each KO to a functional subcategory based on keyword matching of KO descriptions (e.g., TCA cycle and glycolysis, energy conservation and respiration, chaperone and stress response, fermentation and overflow metabolism, transport and PTS, surface attachment and secretion, amino acid catabolism and proteolysis, amino acid biosynthesis and N assimilation, CAZymes and polymer hydrolysis, eukaryotic cell cycle and chromatin, vesicle trafficking and autophagy, and fungal cell wall and secondary metabolism). KOs not matching any keyword set are assigned "Other/diverse."

**Table S10.** Metabolomics isotopologue fractions. Natural-abundance- and tracer-purity-corrected isotopologue distributions for 10 pore water metabolites across all samples. Columns: sample identifier, substrate treatment, source timepoint (days), nominal figure timepoint (hours), replicate, metabolite code, isotopologue (M+0 through M+n), corrected peak area, isotopologue fraction (proportion of total signal), fractional $^{13}C$ labeling $[\Sigma(i \times f_i)/nC]$, and fraction of molecules carrying label $(1 - f_0)$. N-acetyl-alanine and pyruvate have isotopologue measurements for the two monomer treatments only. Blank fractions indicate unavailable measurements.Metabolites: pyruvate, lactate, citrate, α-ketoglutarate, succinate, fumarate, malate, aspartate, glutamate, and N-acetyl-alanine.

**Table S11.** Glucose-to-xylose (G/X) bootstrap rate ratios. Bootstrap-estimated G/X $^{13}C$ labeling rate ratios for central carbon metabolites, computed on the fractional $^{13}C$ labeling metric $\Sigma(i \times f_i) / nC$ defined in Supplementary Note S2. Columns: metabolite abbreviation, glucose labeling slope, xylose labeling slope, median G/X ratio from 10,000 bootstrap iterations, 2.5th and 97.5th percentile confidence bounds, bootstrap probability that the glucose slope exceeds the xylose slope, and significance flag (95% CI excluding 1.0). Citrate, α-ketoglutarate, and lactate are listed without a ratio because no stable G/X ratio could be estimated (Supplementary Note S2).

**Table S12.** Pairwise differential abundance summary. Results of time-controlled pairwise differential-abundance analyses between treatments, based on Welch’s t-tests of VST-transformed counts at matched timepoints, with p-values combined across timepoints using Fisher’s method and Benjamini–Hochberg correction (FDR $< 0.05$). Glucose versus xylose yielded no differentially abundant KOs (0 of 11,215; 0.0%), compared with 2,307 KOs (20.6%) for glucose versus hemicellulose and 2,416 KOs (21.5%) for xylose versus hemicellulose. Columns report the comparison, total KOs tested, number and percentage of significant KOs, and number of KOs with higher abundance in each treatment.

**Table S13.** Bulk $^{13}C$ recovery by EA-IRMS. Per-sample bulk soil $^{13}C$ measurements from elemental analyzer–isotope ratio mass spectrometry. Columns: treatment, replicate, timepoint (hours), at% $^{13}C$, excess at% $^{13}C$ above control, soil carbon pool size (mg), $^{13}C$ added (mg), and percent $^{13}C$ recovered in bulk soil. Used to compute the mass balance panels in Figure S2.

**Table S14. Correlations between individual KO trajectories and the fraction of metabolite molecules carrying at least one $^{13}C$ atom $(1 - f_0)$, where $f_0$ is the fraction of unlabeled molecules. The analysis includes the ten Fig. 4 metabolites and O-acetylserine.**For each program, metabolite and treatment, the table reports the number of KOs, the distribution of Spearman correlations, and the numbers and fractions of significant positive and negative correlations.

**Table S15.** Transcript abundance of hexose and pentose catabolic routes, supporting the main-text statement that transcripts for both routes were expressed.

**Table S16.** k = 5 program assignments. Assignment of the same 2,959 interaction-significant KOs to five transcriptional programs by k-means clustering (k = 5, random seed 42, 20 initializations), presented as an alternative partition to the k = 3 programs (Figures S11 and S12). Columns as in Table S8.

**Table S17.** Bench notes and wet laboratory metadata. Per-sample wet laboratory metadata for all soil microcosms, including sample identifier, treatment, timepoint, replicate, pot and soil masses, amendment timing, gas sampling timestamps, soil masses subsampled for RNA and DNA extraction and for metabolomics, gravimetric moisture fraction (dry-mass basis), and free-text bench notes documenting handling anomalies.

**Table S18.** Liquid chromatography gradient program for exometabolite analysis. Time-resolved solvent composition, flow rate, and column temperature for the ion-paired reversed-phase separation described in Supplementary Materials and Methods. Solvent A: 3% methanol, 15 mM acetic acid, 10 mM tributylamine; solvent B: 100% methanol.

**Table S19.** Per-taxon excess atom fraction, bacteria and archaea. Weighted-average buoyant density, density shift, and excess atom fraction of $^{13}C$ for each bacterial and archaeal amplicon sequence variant (ASV) resolved from 16S rRNA gene qSIP, reported per treatment and timepoint. Columns include ASV identifier, labeled and unlabeled weighted-average densities, density shift (Z), GC content estimate (G), molecular weight (M), EAF, timepoint, treatment, and taxonomic classification (Kingdom through Genus).

**Table S20.** Per-taxon excess atom fraction, fungi. As Table S19, for fungal amplicon sequence variants resolved from ITS2 amplicons. Includes an additional Species column where available.

**Supplementary Data SD1.** Bray–Curtis PCoA coordinates. Principal coordinates analysis (PCoA) sample scores for the first 10 axes, computed from a Bray–Curtis dissimilarity matrix of KO-level transcript relative abundances across all 74 retained samples. Columns: sample name, IMG taxon ID, treatment, timepoint (hours), replicate, and PCo1 through PCo10 scores. PCo1 explains 31.4% and PCo2 explains 16.0% of total variance.

**Supplementary Data SD2.** Bray–Curtis PCoA eigenvalues. Eigenvalue decomposition of the Bray–Curtis PCoA, reporting each axis, its eigenvalue, individual variance explained (%), and cumulative variance explained (%).

**Supplementary Data SD3.** Bray–Curtis distance from baseline. Per-sample Bray–Curtis distances to each unamended water control sample at time zero ($n = 4$). Columns: sample name, IMG taxon ID, treatment, timepoint, replicate, PCo1 score, distances to each control replicate, mean distance, and standard deviation.

**Supplementary Data SD4.** Spline interaction F-test results. Spline-based F-test results identifying 2,959 KOs (at FDR $< 0.05$) with significant treatment × time interaction effects, indicating qualitatively different temporal trajectories between monomer and hemicellulose treatments. Columns: KO identifier, baseMean expression, F-statistic, raw p-value, adjusted p-value, and significance flag.

**Supplementary Data SD5.** K-means k-selection metrics. Within-cluster sum of squares (inertia) and mean silhouette score for $k = 2$ through $k = 10$, used to select $k = 3$ as the primary partition.

**Supplementary Data SD6.** KO domain classification. Assignment of each of the 2,959 interaction-significant KOs to a taxonomic domain (Bacterial, Fungal/Eukaryotic, or Domain-neutral) based on diagnostic keyword matching of KEGG KO descriptions. Columns: KO identifier, KO description, five-program cluster assignment (mnemonic_k5), and domain assignment. The three-program domain comparison uses the assignments in Table S8, matched by KO identifier.

**Supplementary Data SD7.** Program–metabolite Spearman correlations. Spearman rank correlation coefficients between each $k = 3$ transcriptional program trajectory and each metabolite’s fractional $^{13}C$ labeling, computed at the timepoint-mean level within each treatment. Columns: program, metabolite abbreviation, metabolite full name, treatment, number of timepoints, Spearman $\rho$, exact permutation P-value (all n! orderings, mid-rank ties), number of permutations, Benjamini–Hochberg adjusted P-value across all tests, and rank within the program and treatment.

**Supplementary Data SD8.** PERMANOVA per timepoint. Permutational multivariate analysis of variance testing monomer versus hemicellulose community separation at each sampling timepoint on Bray–Curtis distances. Columns: timepoint (hours), sample counts per treatment, pseudo-F statistic, $R^2$, raw p-value, adjusted p-value, and significance flag. Treatment effects are significant at all six timepoints (adjusted $P \leq 0.025$).

**Supplementary Data SD9.** All 171 pairwise PERMANOVA comparisons. Exhaustive pairwise PERMANOVA tests between all treatment × timepoint group combinations. Columns: group 1, group 2, sample counts, pseudo-F statistic, $R^2$, raw p-value, adjusted p-value, and significance flag.

**Supplementary Data SD10.** Centroid distances. Bray–Curtis distances between treatment-group centroids at each timepoint. Columns: treatment 1, treatment 2, comparison label, timepoint (hours), centroid Bray–Curtis distance, and sample counts per treatment. Glucose–hemicellulose and xylose–hemicellulose centroid distances increased through 7 d and declined at 14 d (Figure S9B), whereas glucose–xylose distances remained small.
